# The distribution and abundance of African vectors of malaria

**DOI:** 10.64898/2026.12.17.774761

**Authors:** Gerard E Ryan, Antoinette Wiebe, Dorcus Namikelwa, Lorna Chepkemoi, Neville Kerubo, Cindy Kibaba, Chelsea Mbeke Kilonzo, Moses Mwaura, Victoria Odhiambo, Tobias Landmann, Marianne Sinka, Nick Golding

## Abstract

Malaria has a great disease burden in Africa, and most of the gains made in controlling it target its vectors. Not all *Anopheles* species behave in the same way, so do not respond to control in equally. Understanding the local vector fauna is important for targeting disease prevention activities. A new data base — the Vector Atlas — collates *Anopheles* records in Africa from a wide variety of studies. We develop a new model using count, presence–absence, and presence–only data to estimate a measure of abundance for 18 *Anopheles* species, including all primary and prominent secondary vectors, some of which have not been mapped previously. Our model accounts for bias in data collection through a shared estimation framework and uses three likelihoods in a Bayesian framework to account for the multiple data types. Or results provide estimates of the expected abundance of each species in a human landing catch, the probability of occurrence, and uncertainty, mapped across Africa. These maps are available for download and will be of interest to malaria control practitioners and future modelling of malaria transmission.

## Introduction

Over the past 25 years, malaria control has reduced the burden of malaria in Africa by 1.8 billion cases and 13 million deaths (World Health Organization 2025). This substantial progress is largely the result of mass deployment of two vector control tools: insecticide-treated bednets and indoor residual spraying (Bhatt *et al*. 2015). Both target the typically indoor- and night-time-biting malaria vector species — such as *Anopheles gambiae* and *Anopheles coluzzii* — that are responsible for much of the malaria transmission in malaria holoendemic regions of Africa. By interrupting night-time biting and by shortening the lifespans of those vectors, these interventions can have a substantial effect on vectorial capacity and malaria transmission rates, as well as providing direct personal protection to users (Brady *et al*. 2016). Whilst this strategy has been highly effective in aggregate, the efficacy of interventions targeted at indoor biting depends substantially on the species composition of the malaria vector mosquitoes present in each area and the behaviour of those vectors. Where local vector populations comprise alternative vector species that bite humans outside the home and at times when people are not indoors and protected by insecticide treated nets or residual spraying, these interventions will have much lower efficacy (Steinhardt *et al*. 2017, Grigg *et al*. 2017).

With rapidly diminishing global funding for malaria control, both funders and national malaria control programmes need to target their scarce vector control resources towards those places and populations where they can have the greatest impact (Drake *et al*. 2017, Symons *et al*. 2025). To support these decisions, evidence-based maps of the distributions, abundances, and consequently the vector species composition of malaria vectors across Africa can provide significant value to the malaria control community. Armed with this information, and an understanding of how the bionomics of these species influence the effectiveness of vector control interventions (Opiyo *et al*. 2026), high-burden regions can be stratified by the likely effectiveness of indoor vector control, enabling sub-national tailoring of alternative interventions for the greatest impact (World Health Organization 2021).

A previous mapping endeavour by Sinka *et al*. (2010) applied single-species correlative distribution models to a comprehensive dataset of occurrence data to develop maps for the dominant vectors of malaria in Africa. This modelling approach produces maps of a unitless metric of the relative environmental suitability for a given species (Phillips *et al*. 2009). Whilst useful for visualising species distributions, the realised rankings are sensitive to the choice of background data (Phillips *et al*. 2009, Whitford *et al*. 2024), and the metric presented by these maps is not directly comparable between species (Guillera-Arroita *et al*. 2015), and so cannot be used to infer vector compositions. Given this limitation, Sinka and colleagues (2016) predict species compositions for three dominant vector species, based on regression against these suitability maps. Wiebe *et al*. (2017) further update the Sinka *et al*. maps to focus on differentiating the *An. gambiae* complex and *An. funestus* sub-group using data with molecular identification, and an improved approach to the generation of background data.

Although they have proven useful, these approaches do not make use of other rich sources of information with which one may aid inference of vector abundances, such as recorded counts or absence records, and climatic suitability (Golding and Ryan in prep.). More recently, Hosack *et al*. (2025) proposed a relative abundance model based on meteorological observations and a combination of species-level relative abundance data for *An. arabiensis, An. coluzzii*, and *An. gambiae*, and Gambiae Complex-level abundance (count) data.

Since the development of the highly influential Sinka *et al*. (2010) maps, the field of species distribution modelling has advanced significantly, and new methods now exist to overcome previous methodological limitations. Developments include accounting for the spatial sampling bias inherent in vector occurrence data (Fithian *et al*. 2015; Ryan *et al*. in prep.), incorporating expert opinion estimates of occurrence alongside data (Merow *et al*. 2016), and incorporating mechanistic knowledge of population dynamics into species distribution models, alongside the correlative statistical models classically used (Evans *et al*. 2016; Briscoe *et al*. 2019). Moreover, since 2010, a substantial volume of vector occurrence and abundance data has been added to the scientific literature notably improving our understanding of vector distributions. Similarly, the taxonomy and tools for species identification of the African malaria vectors have substantially advanced. These latter developments have prompted the development of a new collated data set (the Vector Atlas database)of all anopheline occurrence records in Africa (Sinka *et al*. in prep., Wiebe *et al*. in prep.), updating the Sinka *et al*. (2010) data to 2025. To make good use of all of these changes, a revision of the African malaria vector distribution maps is needed.

In this study we present an integrated multispecies abundance model. Our model uses count, presence-absence, and presence-only data, accounts for spatial sampling bias, and uses a biophysical mechanistic offset model, to estimate the relative abundance and distribution of 18 *Anopheles* species across Africa, the first such maps for many of these species.

## Methods

### Data

We use data from the Vector Atlas database (Sinka *et al*. in prep; Wiebe *et al*. in prep.; vectoratlas.icipe.org). The database holds records for any anopheline in Africa, but many of these species have very few records. To ensure a robust sample size, we restrict this study to the species surveyed at a minimum of 100 unique locations and found at a minimum of 50 locations. These 18 species, our ‘target species’, comprise 21,054 unique records of species, location, time, and sampling methodology. These species are *Anopheles arabiensis, An. coluzzii, An. coustani, An. funestus, An. gambiae, An. leesoni, An. maculipalpis, An. melas, An. merus, An. moucheti, An. nili, An. pharoensis, An. pretoriensis, An. quadriannulatus, An. rivulorum, An. rufipes, An. squamosus*, and *An. ziemanni* (table 1, figure 1).

**Table 1.**
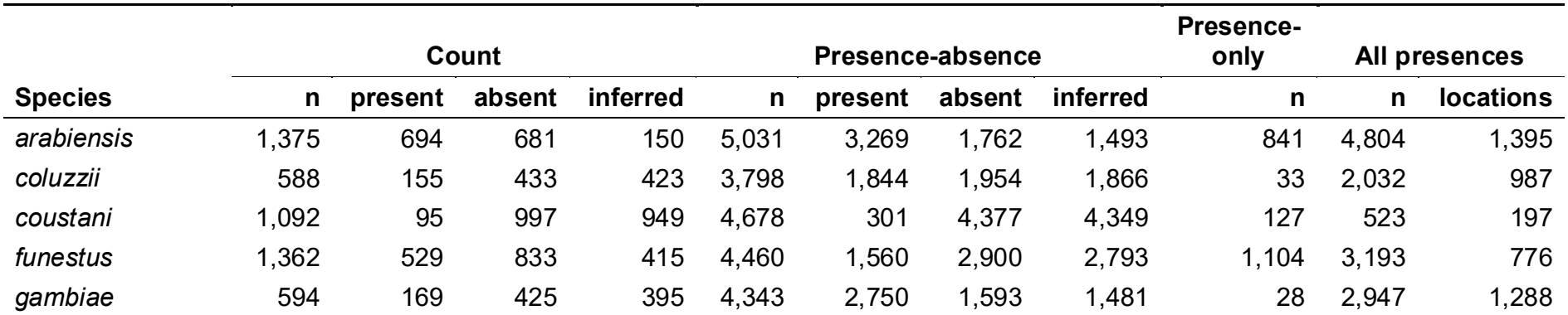
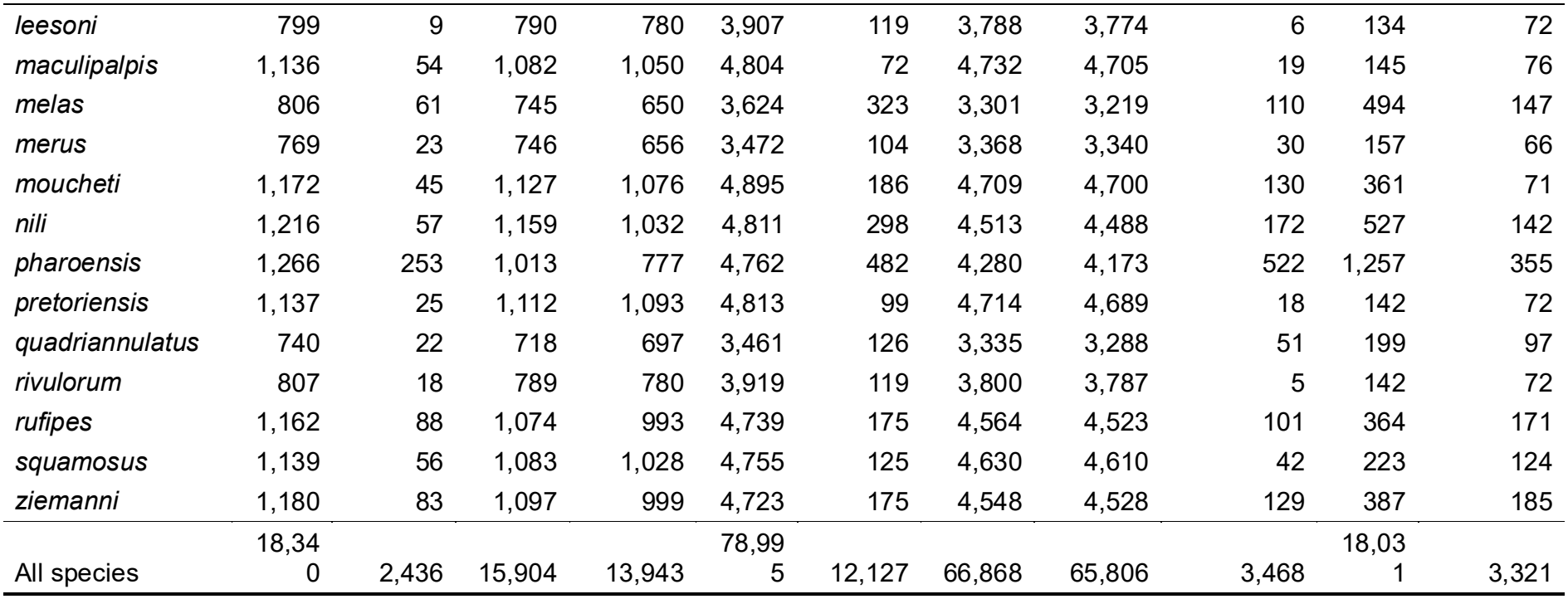
Records of each Anopheles species in the model data by data type, with the totals over all 18 species in the last row. A record is a species recorded in the raw data, or an inferred absence. Count: records with a count of the species (n), with a count above 0 (present) or of 0, recorded or inferred (absent), and, of the absent, those inferred (inferred). Presence-absence: records of the species’ presence or absence (n), recorded present (present) or absent, recorded or inferred (absent), and, of the absent, those inferred (inferred). Presence-only: presence-only records (n). All presences: the presence records of all three types (n), and their distinct locations (distinct locations). Last row is record totals for all species, and distinct locations among all species.

**Table 2.** Choices and justification of model priors.

| Role | Prior | Justification |
|---|---|---|
| Distribution and bias model intercepts | **α**<sub>*k*</sub> ~ N(*ᾱ*, *σ*<sub>*α*</sub>)<br>**γ**<sub>*k*</sub> ~ N(*γ̄*, *σ*<sub>*γ*</sub>)<br>*σ*<sub>*α*</sub>, *σ*<sub>*γ*</sub> ~ N<sup>+</sup>(0, 1)<br>*ᾱ*, *γ̄* ~ N(0, *ρ*<sub>*α*</sub><sup>−1/2</sup>)<br>*ρ*<sub>*α*</sub> = 0.01 | Hierarchical priors, partially pooling intercepts across species. L2 (ridge regression) prior on the means, with standard deviation 10 (more strongly penalised than the default of *ρ* = 10<sup>−4</sup> in Fithian *et al.*). Half-normal priors on the standard deviations. |
| Distribution model slopes (covariate main effects) | **β**<sub>*k*</sub> ~ N(0, *ρ*<sub>*β*</sub><sup>−1/2</sup>)<br>*ρ*<sub>*β*</sub> = 0.1 | L2 (ridge regression) prior with standard deviation selected to match defaults in Fithian *et al.*, penalising model complexity. |
| Distribution model bioregion interactions | **ξ**<sub>*k*</sub> ~ N(0, *ρ*<sub>*ξ*</sub><sup>−1/2</sup>)<br>*ρ*<sub>*ξ*</sub> = 100 | Strong L2 (ridge regression) prior with a fixed, manually tuned standard deviation (0.1), shrinking bioregion-specific covariate effects towards the continent-wide effects. |
| Sampling method effects | *ε*<sub>*m*</sub> ~ N(0, *σ*<sub>*ε*</sub>)<br>*σ*<sub>*ε*</sub> ~ N<sup>+</sup>(0, 1) | Random effect, partially pooling across sampling methods; half-normal prior on the standard deviation. |
| Data source effects (count data) | *ζ*<sub>*s*</sub> ~ N(0, *ρ*<sub>*ζ*</sub><sup>−1/2</sup>)<br>*ρ*<sub>*ζ*</sub> = 100 | Strong L2 (ridge regression) prior with a fixed, manually tuned standard deviation (0.1); defined only for data sources that contribute count data. |
| Count overdispersion | *φ*<sub>*k*</sub> ~ Exponential(*θ*)<br>*θ* = −log(0.05) ≈ 3.0 | Penalised-complexity prior (Simpson *et al.* 2017): exponential with rate *θ* and mode at the Poisson limit (*φ*<sub>*k*</sub> = 0), such that Pr(*φ*<sub>*k*</sub> > 1) = 0.05, i.e. a 5% prior probability that the count variance exceeds twice the mean. |
| Bias model slope | *δ* ~ N<sup>+</sup>(1, 0.5) | Informative prior centred on *δ* = 1 (reporting rate proportional to accessibility), constrained to be positive (closer proximity to research station increases reporting rate). |

**Figure 1:**
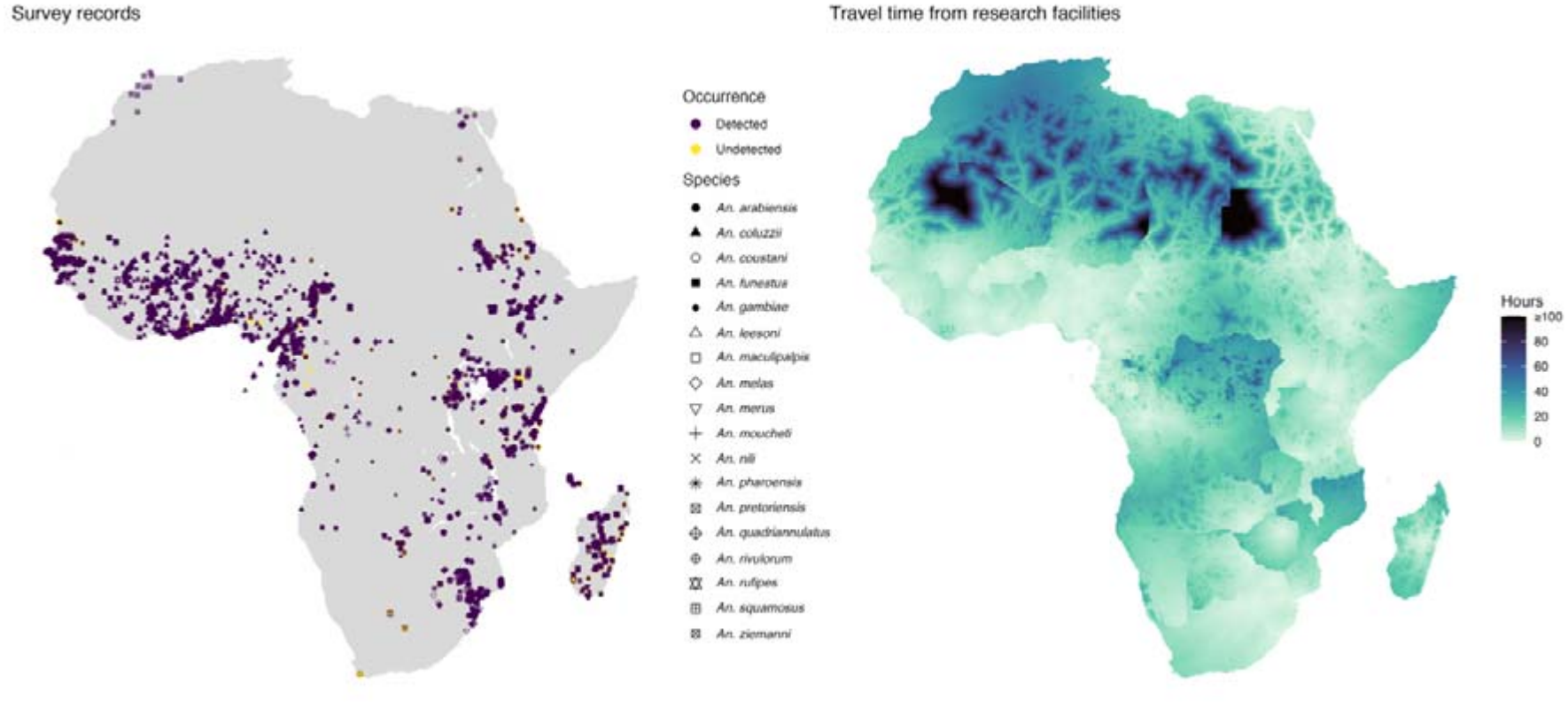
Left: Locations where species (shape) were either detected (purple) or recorded as undetected (yellow). Right: time in hours to travel via motorised transport from research facilities conducting malaria vector research, identified from author affiliations in the sources used by Sinka et al. (2010).

Data are published in a variety of forms conveying differing degrees of information about a species’ status at a site, ranging from the exact number of individuals found in a specified period to simply that a species was observed. Our model detailed below uses multiple likelihoods to make best use of the information contained in these data, so we classify records as either: count, presence–absence (PA) or presence-only (PO). Records were classified within location-dates: groups of records that share a data source, sampling method, coordinates, start date and sampling duration. One location-date could contribute records of more than one type.

**Count data** (0, 1, 2, 3, …) are

- Records that report the number of a species caught, including zero.

**Presence–absence data** (1 = present, 0 = absent) are not count data, and

- Absence: reported absences, as a zero and or ‘binary absence’ in the Vector Atlas data base;
- Presence: recorded without a count, at location-dates where at least one absence was recorded

**Presence-only data** (1 = presence, 0 = background) are not count or presence–absence data, and are

- Presences: recorded without a count, at location-dates no reported absence and no counts.

### Inferred absences

At location-dates where any species was identified by molecular methods, or where a binary absence was reported, each of the 18 target species *not* recorded there was given an inferred absence. An inferred absence was removed where that species, or a species complex or group containing it, had been recorded present at the same coordinates at any time. Of the inferred absences

- **Zero counts** were inferred where every species recorded at a location-date by the same method was a count record, and
- **Presence–absence zeros** were inferred where presences recorded without a count.

We excluded data where studies specified that insecticides were being used, and also excluded a report of *Anopheles coluzzii* from a single survey in Madagascar (Rakotoson *et al*. 2017); although these records involve molecular identification of the specimens, within this data set this record alone records *An. coluzzii* east of the DR Congo. Given this significant range extension, and the lack of other supporting records in Madagascar, we exclude them from our analysis here. A summary of these data is given in Table 1

As model main covariates, we use land cover data spanning 1992–2022 from the European Space Agency’s Copernicus Climate Change Service (2019), with human footprint data spanning 2000–2024 (Mu *et al*. 2022, 2025), and a proximity-to-sea layer that we calculated (figure 2). The land cover data were obtained as a single layer, with each 300 m cell holding a land cover classification; for this analysis, we calculated the proportion of 300 m cells of each class within each 5 km cell, creating a series of 0–1 scale layers. We also fit bioregions (One Earth 2023) as interaction-only covariates. For analysis, we matched covariates in time and space to the vector data and then predicted using the most recent surface. Where occurrence data pre-date these spatial data, the earliest data are used.

**Figure 2:**
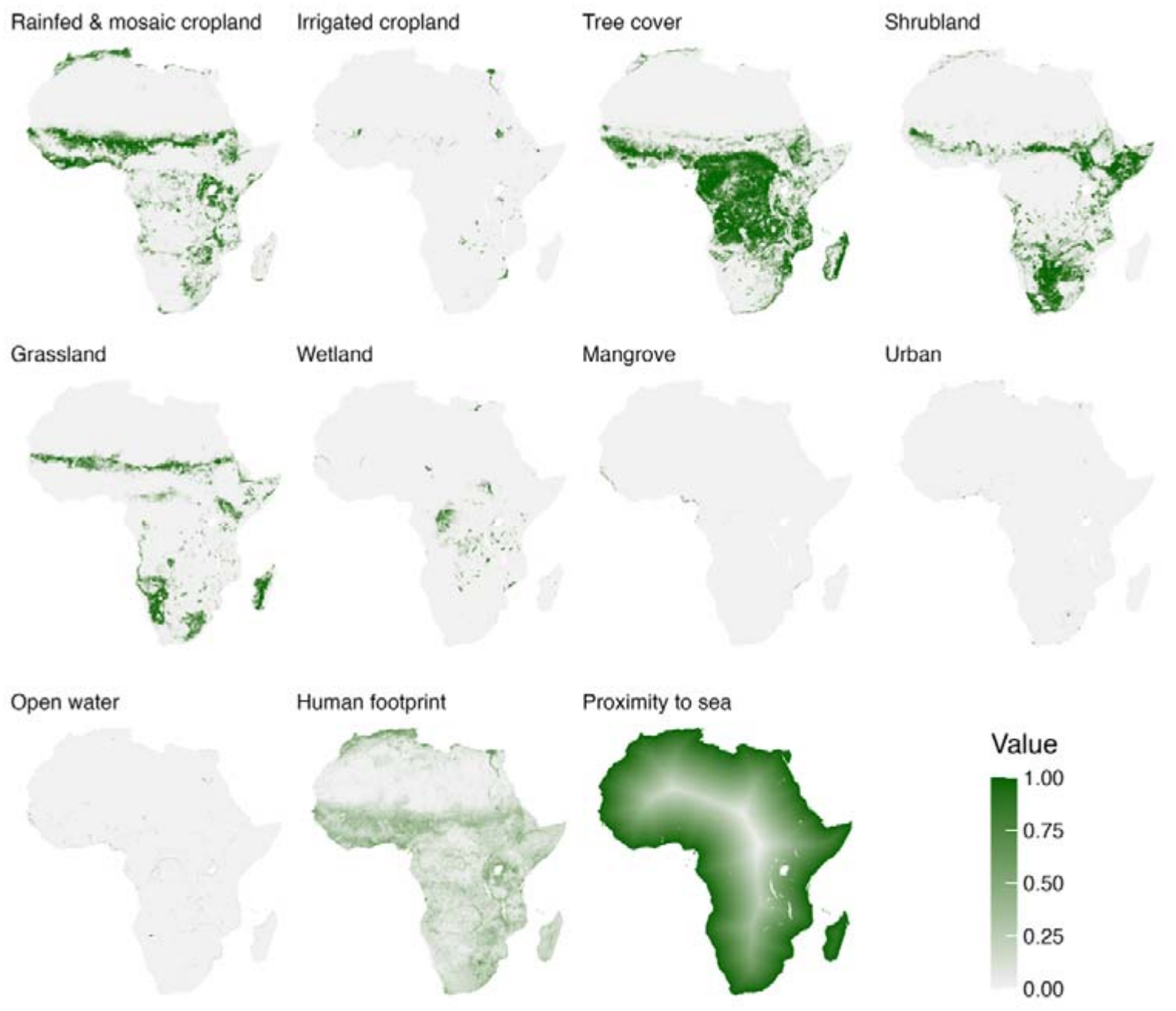
Landscape covariates used in this study, based on Copernicus Climate Change Service (2019).

**Figure 3:**
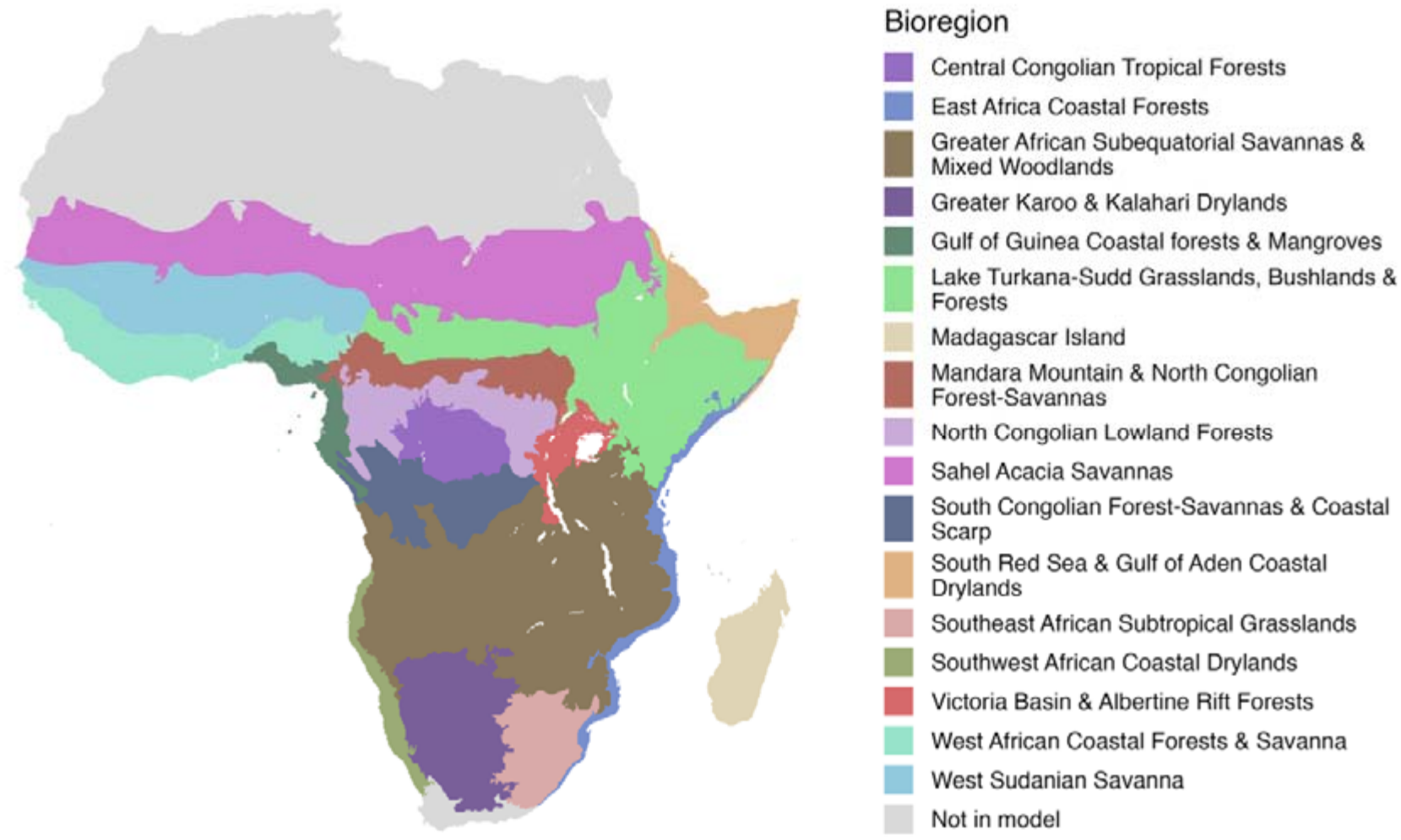
Bioregions used in this study, per One Earth bioregion framework (One Earth 2023).

To estimate spatial sampling bias, we use an estimate of motorised land travel time from research facilities. This surface is based on African institutions collecting anopheline occurrence records as identified from the affiliations listed in sources used in Sinka *et al*. (2010). Travel time from those institutions was calculated using the R traveltime package (Ryan *et al*. 2025) based on the methods of Weiss *et al*. (2018, 2020). Greater detail of this analysis is forthcoming (Ryan *et al*. in prep).

To model our presence only data, we use background points. To place the points, we sampled 50,000 cells of the 5 km grid at random and ran k-means clustering on their coordinates, giving 250 cluster centres. Each point is weighted by Voronoi cell area (median about 119,000 km^2^) and shared by all species. Background points have no date or sampling method, so in model fitting they take 2022 land cover and 2024 human footprint, and sampling-method effects averaged over each method’s proportion of the records.

### Model details

We apply a Bayesian integrated species distribution model (Isaac *et al*. 2020), based on the multi-species point process model developed by Fithian *et al*. (2015), to simultaneously model the distributions of multiple species via a hierarchical environmental niche model, with a shared model of spatial reporting bias. The model formulation is largely adapted from equations in Fithian *et al*. (2015), with the notable differences that a third likelihood for count data is included, and we include an offset to species intensity based on a mechanistic model.

We observe *N* records of vector occurrence originating from planned surveys, each of which either records a count (number of individuals collected) or the presence/absence status (whether any individuals were collected), for some or all of *K* species.

The unifying variable of interest is some intensity surface *λ*_*k*_, which gives the expected count (abundance) of species *k* across the landscape. Where vector survey data report the count 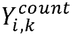 of species *k* in survey record *i*, at location *l* (*i*), we define a negative binomial sampling model for those counts:

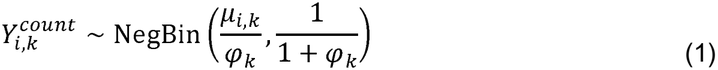

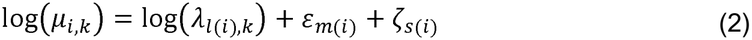

where *μ*_*i,k*_ is the expected count of species *k* in record *i*, *λ*_*l,k*_ is the underlying intensity of species *k* at location *l*, *l*(*i*) denotes the spatial location corresponding to survey record *i*, ε_*m*(*i*)_ is the effect of the sampling method *m*(*i*) used in record *i, ζ*_*s*(*i*)_ is the effect of the data source *s*(*i*) of record *i*, and *φ*_*k*_≥0 is a species-specific overdispersion parameter. The negative binomial is parameterised by its size, *μ*_*i,k*_/ *φ*_*k*_, and probability, 1/(1 +φ_*k*_), so that 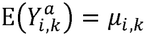 and 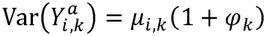; the Poisson is the limiting case *φ*_*k*_→0.

Where vector survey data report only the presence or absence of each species, 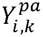 – where 1 indicates that species *k* was detected and 0 that it was not - we use a Bernoulli sampling model with a complementary log-log link:

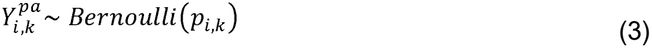

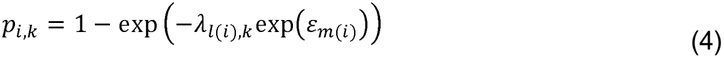

which corresponds to modelling the probability of detecting one or more individuals under a Poisson sampling distribution with the same abundance and sampling method terms as in equation 2, but without the overdispersion or data source terms (i.e. *p*_*i,k*_ is the probability that some unobserved count 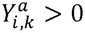). This model provides a natural link between presence-absence data and an underlying model of species abundance (Isaac *et al*. 2020).

We incorporate presence-only records into our model via a thinned inhomogeneous Poisson point process sampling model (Renner *et al*. 2015). Whilst the likelihood of this model is intractable, it can be well-approximated by a finite, weighted, Poisson likelihood over an augmented data set of presence-only and ‘background’ records, encoded as a dummy Variable 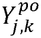, where 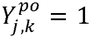 for each presence-only record, and 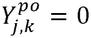 for each of 250 background points located at the k-means cluster centres, with the weight of each background point given as the area of its Voronoi cell in km^2^. This approach enables efficient fitting of the inhomogeneous Poisson process model (Berman & Turner 1992) and is equivalent, as the number of quadrature or ‘background’ points increases, to commonly used presence-only niche modelling approaches, including MaxEnt and logistic presence-background analyses (Renner & Warton 2013; Fithian & Hastie 2013). The likelihood is therefore:

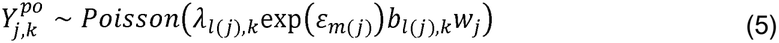

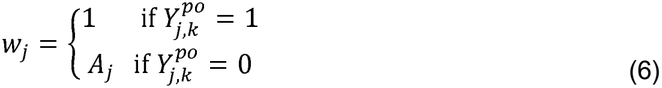

Where *b*_*l,k*_ represents the spatial sample selection bias at location *l* for species *k*, ε_*m*(*j*)_ is the effect of the sampling method *m*(*j*) of record *j* (background points are assigned a sampling method at random, in proportion to the frequency of each method among the occurrence records), and *A*_*j*_ is the area (km^2^) of the Voronoi cell of quadrature point *j* within the study region.

The object of inference is the underlying relative abundance of the species *k* at location *l*, which we model as a log-linear function of covariate matrix **X**, with *M*_*λ*_ columns, giving the values of the *M*_*λ*_ covariates of the species distributions:

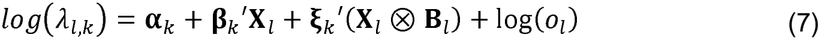

Where α is a length-*K* vector of species-specific intercept terms, **β** is a *K* -by-*M*_*λ*_ matrix of regression coefficients for the covariates, **ξ** is a *K*-by-*M*_*λ*_*R* matrix of regression coefficients for the interactions between the covariates and **B**, a matrix of indicator variables for *R* bioregions (allowing covariate effects to differ among bioregions), ⊗ denotes the Kronecker product, and *o*_*l*_ is a fixed offset at location *l* from a mechanistic model of the *An. gambiae* adult life cycle (Golding & Ryan in prep).

We simultaneously model the spatial sample selection bias (or point process ‘thinning’ rate) *b*_*l,k*_ for each species, via a log-linear model of covariate matrix ***Z***, with *M*_*b*_ columns, giving the values of the *M*_*b*_ covariates of the bias process (here a single covariate, *M*_*b*_=1: travel time from research facilities, rescaled to lie between 0 and 1 and reversed so that higher values indicate greater accessibility; the logarithm in equation 8 is taken elementwise):

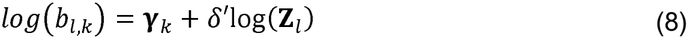

where ***γ*** is a length-*K* vector of species-specific intercept terms - allowing the frequency of presence-only reporting of the species to differ - and *δ* is a length-*M*_*b*_ vector of regression coefficients, ensuring that the spatial sampling bias process model is common across all species.

### Model fitting, prediction, and code

The model was fitted using Hamiltonian Monte Carlo (HMC) using the greta and greta.dynamics R packages (Golding 2019), for 1000 samples on 50 chains, after 2000 iterations of burn-in and tuning of the sampler. Convergence was assessed by the Gelman-Rubin diagnostic(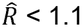).

Expert knowledge is incorporated into our predictions to help reduce uncertainty, especially in areas in which we have no data. Predictions are multiplied by the proportion of each cell that is not bare ground and, for species with an expert map, by an expert-map offset that is 1 inside the map and declines linearly to 0 at 1000 km outside it. The expert maps we use are from Sinka *et al*. (2010) for *An. arabiensis, An. funestus, An. gambiae, An. melas, An. merus, An. moucheti* and *An. nili*, Wiebe *et al*. (2017) for *An. coluzzii*, and a range map for *An. pharoensis* from WHO-VBC (1989). We only predict to non-bare areas north of the Sahara for those species with records reflecting distribution there, namely *An. pharoensis* and *An. ziemanni*.

We make two sets of predictions: in the main manuscript we present predictions based on the average of our offset layer in the final year for *λ*_*k*_, expected *count* of species *k* in a human landing catch sample, the *probability of occurrence* in a human landing catch 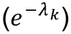, which is most analogous to other species distribution modelling results, and the coefficient of variation of the probability of occurrence. We also predict expected count *λ*_*k*_ for each month of each year from 2000–2022, but this much more extensive set of results is only available in the supplementary data.

Our analysis was completed using R (R Core Team 2026), and our complete code and development process is stored on GitHub at: https://doi.org/10.5281/zenodo.25324509. Coding made extensive use of R packages: targets (Landau 2021), geotargets (Tierney *et al*. 2024), terra (Hijmans *et al*. 2020), the tidyverse suite of packages (Wickham *et al*. 2019), and tidyterra (Hernangómez 2023), as well as many other free and open-source packages.

## Results

We used 21,054 records from the Vector Atlas database and imputed 79,749 absences, for a total of 100,803 species records modelled (table 1). Of these, 18,340 were counts (2,436 with a count above 0, 1,961 recorded zero counts, remainder imputed), 78,995 presence-absence records (12,127 presences, 1,062 recorded absences, remainder imputed) and 3,468 presence-only records. Records with the species present were concentrated in four species, *Anopheles arabiensis* (4,804), *An. funestus* (3,193), *An. gambiae* (2,947) and *An. coluzzii* (2,032). Six species had fewer than 200 records: *An. leesoni* (134), *An. pretoriensis* (142), *An. rivulorum* (142), *An. maculipalpis* (145), *An. merus* (157) and *An. quadriannulatus* (199).

*Anopheles gambiae* is predicted as the most widespread species, across humid West Africa and the Congo Basin to the Lake Victoria basin (figure 4), and is especially associated with rainfed cropland (figure S20). The range of *Anopheles coluzzii* is concentrated in West Africa, from the coast to the Sahel. *Anopheles arabiensis* was predicted across the Sahel from Senegal to Ethiopia, in East Africa, along the Angolan and Mozambican coasts and in western and central Madagascar, and is most associated with wetland and irrigated cropland (figure S4). *Anopheles funestus* had lower and patchier predicted occurrence, highest in Madagascar, southern Mozambique and around Lake Victoria. *Anopheles pharoensis* was predicted in a few small, isolated areas (figure 4), and is very strongly associated with irrigated cropland (figure S48).

**Figure 4:**
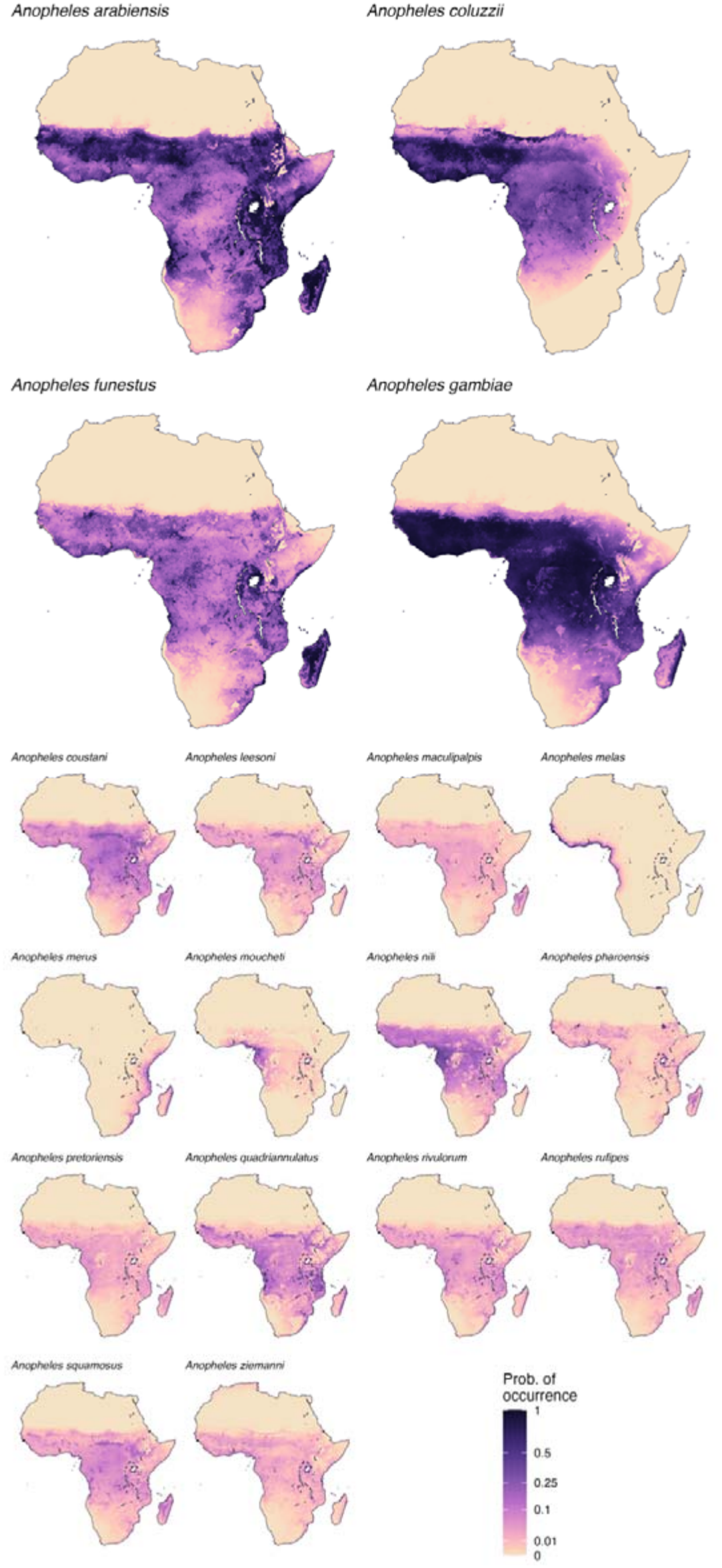
Predicted probability of occurrence (posterior mean of probability of one or more individuals recorded in indoor human landing catch) of 18 Anopheles species. Shading on square-root scale.

We predict abundance as the expected catch in an indoor human-landing catch (figure 5). The patterns of abundance strongly follow the distribution patterns, because the distribution maps (probability of one or more individuals) are derived from the abundance maps.

**Figure 5:**
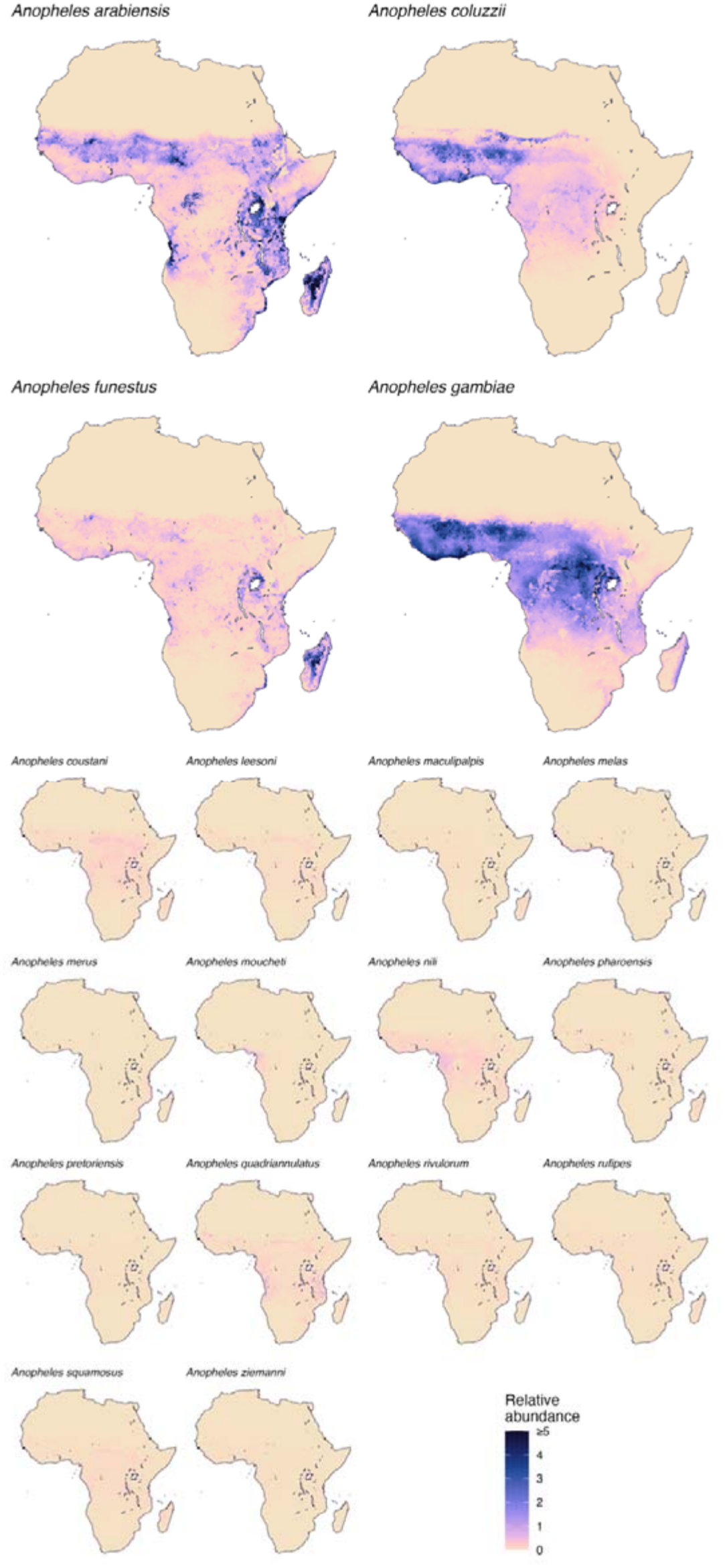
Predicted relative abundance (posterior median of λ for indoor human landing catch) of 18 Anopheles species.

Uncertainty in predicted occurrence (figure 6) was lowest for the four main vectors and higher for the less frequently recorded species. The displayed measure of uncertainty — coefficient of variation (CV) — is calculated as the ratio of the posterior standard deviation to the posterior mean. For most species the CV was highest along the southern margin of the Sahara and in southern Africa. In this case, CV is higher in areas of extremely low predicted occurrence for species without expert range maps to exclude areas, e.g. *An. leesoni, An. pretoriensis*, or *An. rivulorum*. This uncertainty is unlikely to be of any practical concern.

**Figure 6:**
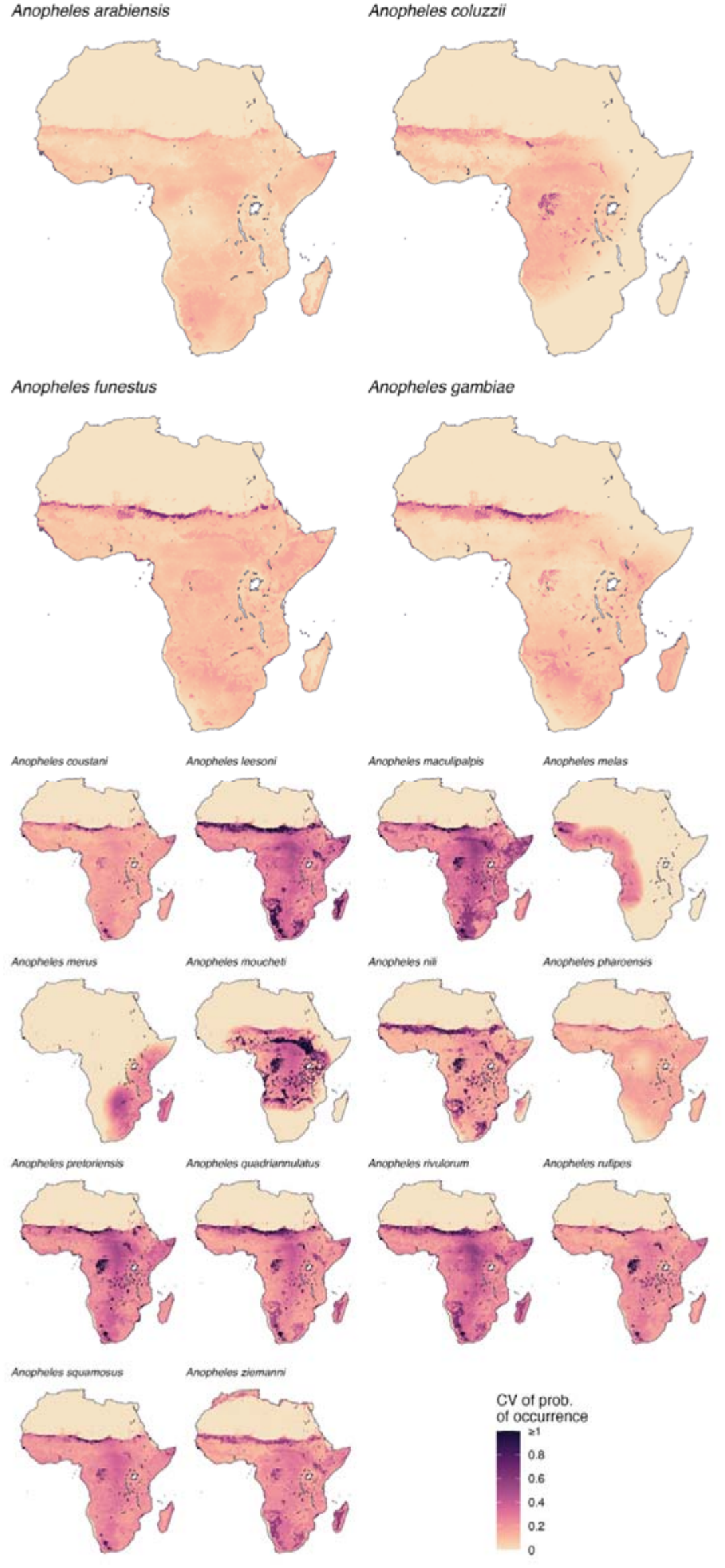
Uncertainty in predicted occurrence: coefficient of variation (posterior standard deviation divided by posterior mean) of the probability of occurrence of 18 Anopheles species.

We found that outdoor sampling generally resulted in higher expected catches than indoor sampling methods (figure 7). Species-specific responses to covariates and full-size images of maps presented in figures 4–6 are presented in supplementary materials as figures S1– S72.

**Figure 7:**
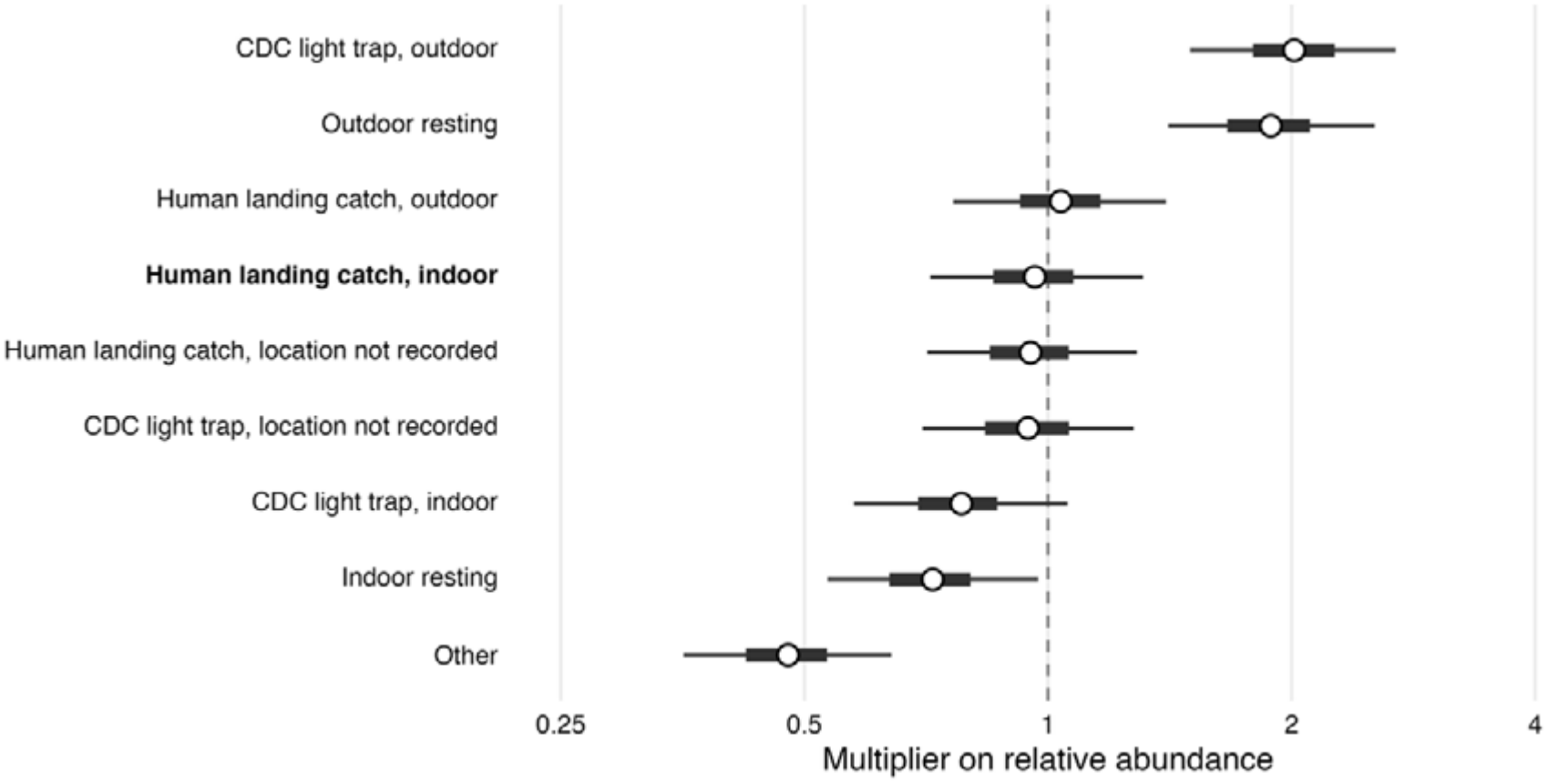
Estimated multiplier on λ for sampling methods (posterior median and 90% credible interval).

These results are downloadable as raster files (GeoTiff) and images (pdf) for the entire study area, and for each country individually at https://doi.org/10.26188/34044441.

## Discussion

This study presents a significant advancement in the spatial understanding of malaria vectors in Africa: we present eighteen species on a single, comparable abundance scale, allowing for the understanding of the comparative relative abundance of all dominant and significant secondary vectors across Africa. This approach uses all available data types to their best possible advantage — count data are faithfully represented rather than collapsed to presence or absence. We also account for the inherent spatial biases in sampling that hamper the effective use of presence-only data. Together this approach provides a unified framework under which to plan vector control activities by providing variables of importance to control across the landscape.

The key unifying variable we estimate here is the species intensity across the landscape which can be interpreted as a metric of relative abundance. Species intensity is modelled as the expected catch in a given sampling method, and the result we present here as abundance is the expected human landing catch. Because this estimate is based on an expected catch size rather than a raw density, the result is a relative abundance per cell, rather than an estimate of the total abundance of mosquitoes per cell. Nonetheless, this result allows us to compare directly among species, or to additively assess the likely abundance of all vectors in a location. Hosack *et al*. (2025) use a very different model to estimate a similar quantity (vector abundance per indoor human). This is distinct from previous work that estimated the probability of occurrence on a scale that was relative only for a single species, and not suited to cross-comparisons among species (e.g. Sinka *et al*. 2010, Wiebe *et al*. 2017).

We find that *An. gambiae* and *An. arabiensis* have the highest and most widespread predicted relative abundance; *An. coluzzii* is concentrated in West Africa and *An. funestus* in Madagascar, southern Mozambique and the Lake Victoria basin. The 14 secondary and sibling species have low predicted relative abundance across most of Africa, with local exceptions (*An. melas, An. merus, An. pharoensis*). Uncertainty is lowest for the four main vectors and highest for the least-recorded species, but most often greatest around the Sahel. Compared with the work of Sinka *et al*. (2010) and Wiebe *et al*. (2017), range limits for species mapped in both are similar, because we used their expert range maps to inform this analysis. However, we see considerably more gradation over space for most species in these maps than in those of Sinka *et al*. and Wiebe *et al*., most notably for *An. funestus* and *An. nili*. Relative to the findings of Hosack *et al*. (2025), our results show a wider easterly distribution of *An. coluzzii*, even though we exclude the Madagascar records.

For species such as *Anopheles coustani, An. pharoensis, An. rufipes, An. ziemanni*, and *An. squamosus*, these are, to our knowledge, the first modelled continental maps. Several of these are important for local and residual transmission (Kerah-Hinzoumbe *et al*. 2009), and understanding their distribution and abundances can be important for well-tailored transmission models. Nonetheless, six of the species have fewer than 200 records in the database, meaning that their maps are more influenced by the shared covariate structure and offset layer than species with greater numbers of records to rely on. The uncertainty for these species (figure 6) is correspondingly greater than for the primary vectors.

For those vectors previously modelled in preceding work by Sinka *et al*. (2010) and Wiebe *et al*. (2017), access to a larger data set than previous analyses is an important factor in providing more detailed and precise mapping of the distribution of these species. However, as Sinka *et al*. note: “this exercise has been additionally valuable in identifying the paucity of information in large areas in Africa” (2010, p. 25). Although here we have considerably more data for all species in this study, the patterns of data availability largely remain the same as then — with greatest density of data in West African savannah areas, and surrounding Lake Victoria in the East, while large areas of central Africa remain unrepresented (figure 1). Other limitations of the work include the multi-decadal time-series of the data. While here we have matched the temporal covariate conditions and offsets to the time of the data collection, and not used data where control activities were part of the process, vector composition or behaviour may have shifted over the period in response to landscape change and vector control activities (Bayoh *et al*. 2010).

We estimate and predict collections under a variety of sampling methods, necessitating several key considerations in interpreting the data. Firstly, we cannot disentangle underlying abundance from catch. Sampling methods differ in their relative strengths to catch various species (van de Straat *et al*. 2021, Mawejje *et al*. 2022). Further, given the wide variety of sampling methods used, we lacked the power in our data to estimate distinct species–by–sampling method effects (figure 7). Although the abundance metrics presented here may not equate to absolute abundance in the field, they do represent quantities of importance to medical entomology. The number of individuals in a human-landing catch sample is equivalent to the bites a human may receive, and therefore can be used to inform transmission models based on Ross-Macdonald equations (Smith *et al*. 2012).

This study may be the first to account for systematic sampling bias in a distribution model using collated mosquito records. By using the pooled sampling approach of Fithian *et al*. (2015) to jointly estimate the effect of bias on the collection of presence records, as well as the unique approach of travel time from known research facilities, we believe we are able to account for a significant proportion of spatial bias. Although the research facility data were based on the earlier records used in Sinka *et al*. (2010), many of these facilities will be the same as those involved in more recent research, or located nearby in major population centres and areas of malaria risk. Other sources of systematic spatial bias likely also exist that we may not understand or be able to account for. The best remedy for these, however, is to account for survey effort and record absences and catch sizes — as we do in this study where possible.

Here we have presented distribution, abundance, and uncertainty predictions for 18 vectors of malaria across Africa, and over a period of 23 years. We use 21,054 records from the Vector Atlas database from 1,055 unique sources in the primary scientific literature. We account for systematic spatial sampling bias, we use a mechanistic bioclimatic offset model to understand habitable regions, and a model with three separate likelihoods to use count, presence–absence, and presence–only data to their fullest potential. No previous study of malaria vectors has covered such scope or depth. The results we present here have direct utility for vector control actors, and upstream utility for understanding malaria transmission.

## Data and code availability

Code: https://github.com/geryan/va_multispecies_sdm.

Rasters and PDF images of all results are available for the entire study area and individually by country at: https://doi.org/10.26188/34044441.

## Acknowledgements

This work was supported, in whole or in part, by the Bill & Melinda Gates Foundation [INV-021972]. The conclusions and opinions expressed in this work are those of the author alone and shall not be attributed to the Foundation. Under the grant conditions of the Foundation, a Creative Commons Attribution 4.0 License has already been assigned to the Author Accepted Manuscript version that might arise from this submission. Please note works submitted as a preprint have not undergone a peer review process. This work also includes funding support from the Australian Government, National Health and Medical Research Council (Award No: GNT2041810) and the Stan Perron Charitable Foundation (Award No: 202423).

We acknowledge with thanks and praise the extensive field work by innumerable researchers, government agents, and community members who collected the data on which the work is based.

## Author contributions

Conceptualization: GR, MS, NG; Data Curation: AW, DN, LC, NK, CKib, CKil, MM, VO; Formal analysis: GR, NG; Funding Acquisition MS; Investigation: GR, MS, NG; Methodology: GR, MS, NG; Project administration: AW, TL, MS, NG; Supervision: AW, TL, MS, NG; Visualization: GR; Writing – original draft: GR, NG; Writing – review & editing: AW, DN, LC, NK, CKib, CKil, MM, VO, TL, MS.

