## Supplementary figures for "The distribution and abundance of African vectors of malaria"

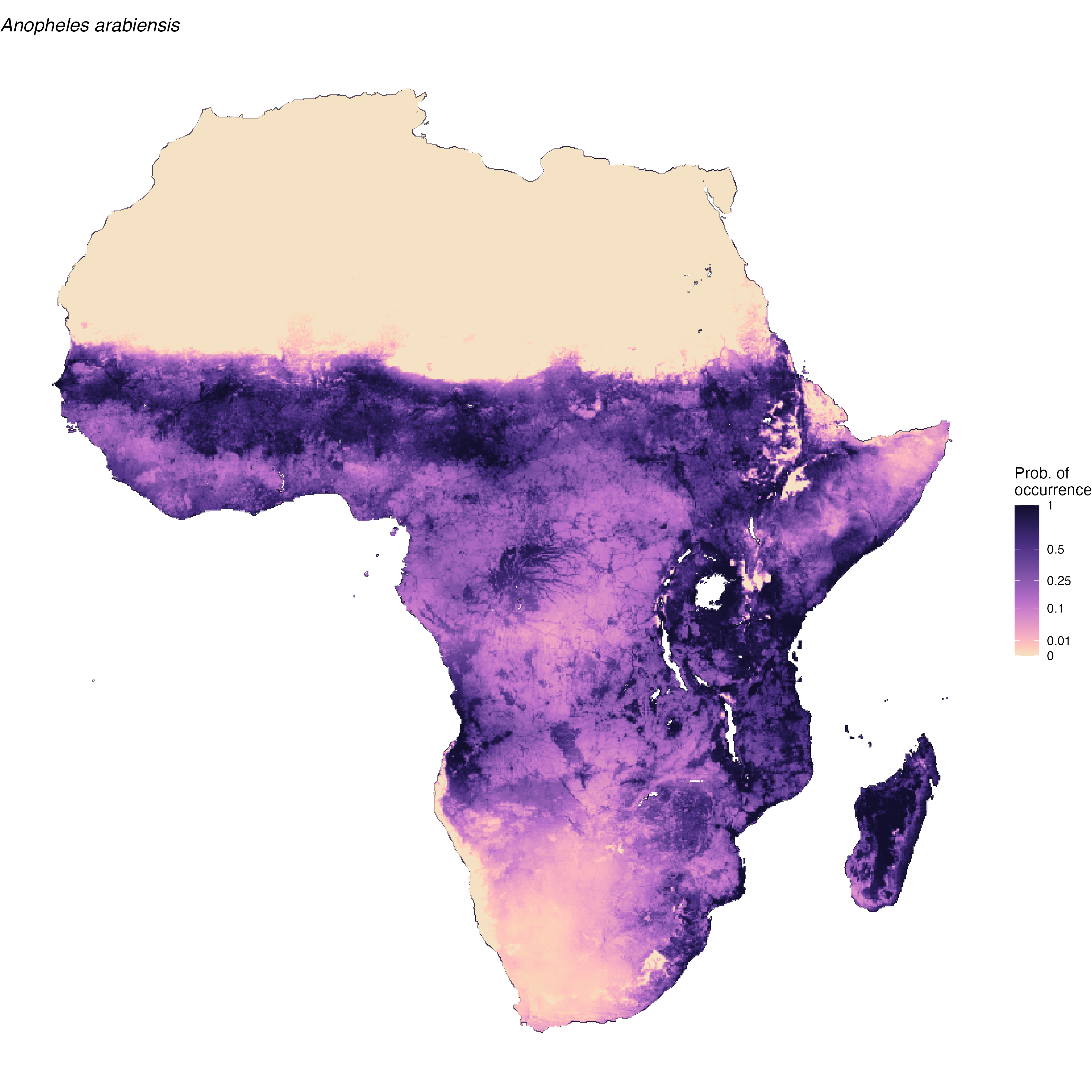

Figure S1: Predicted probability of occurrence of Anopheles arabiensis (posterior mean of probability of one or more individuals present for indoor human landing catch). Shading on square-root scale.

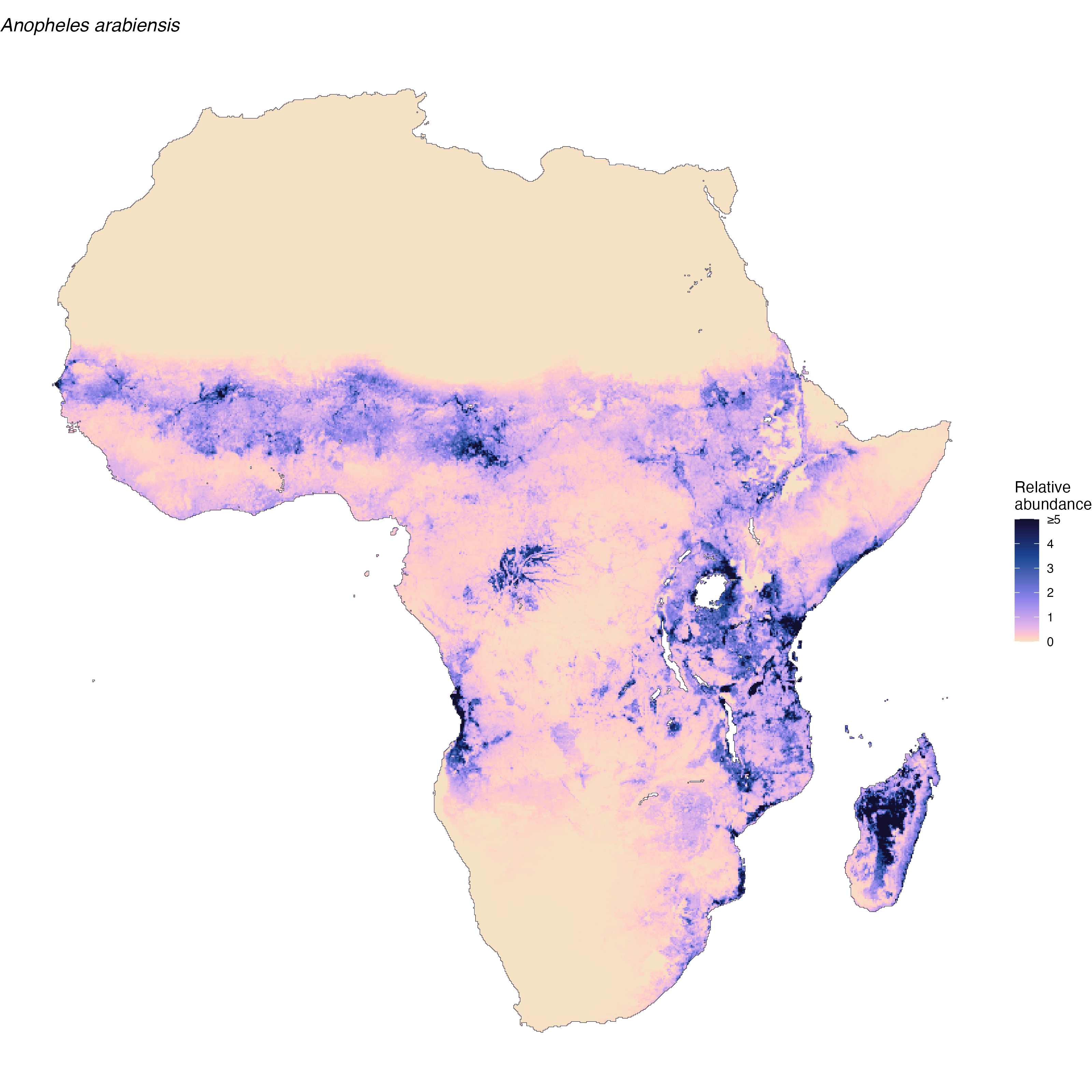

Figure S2: Predicted relative abundance of Anopheles arabiensis (posterior median of λ for indoor human landing catch).

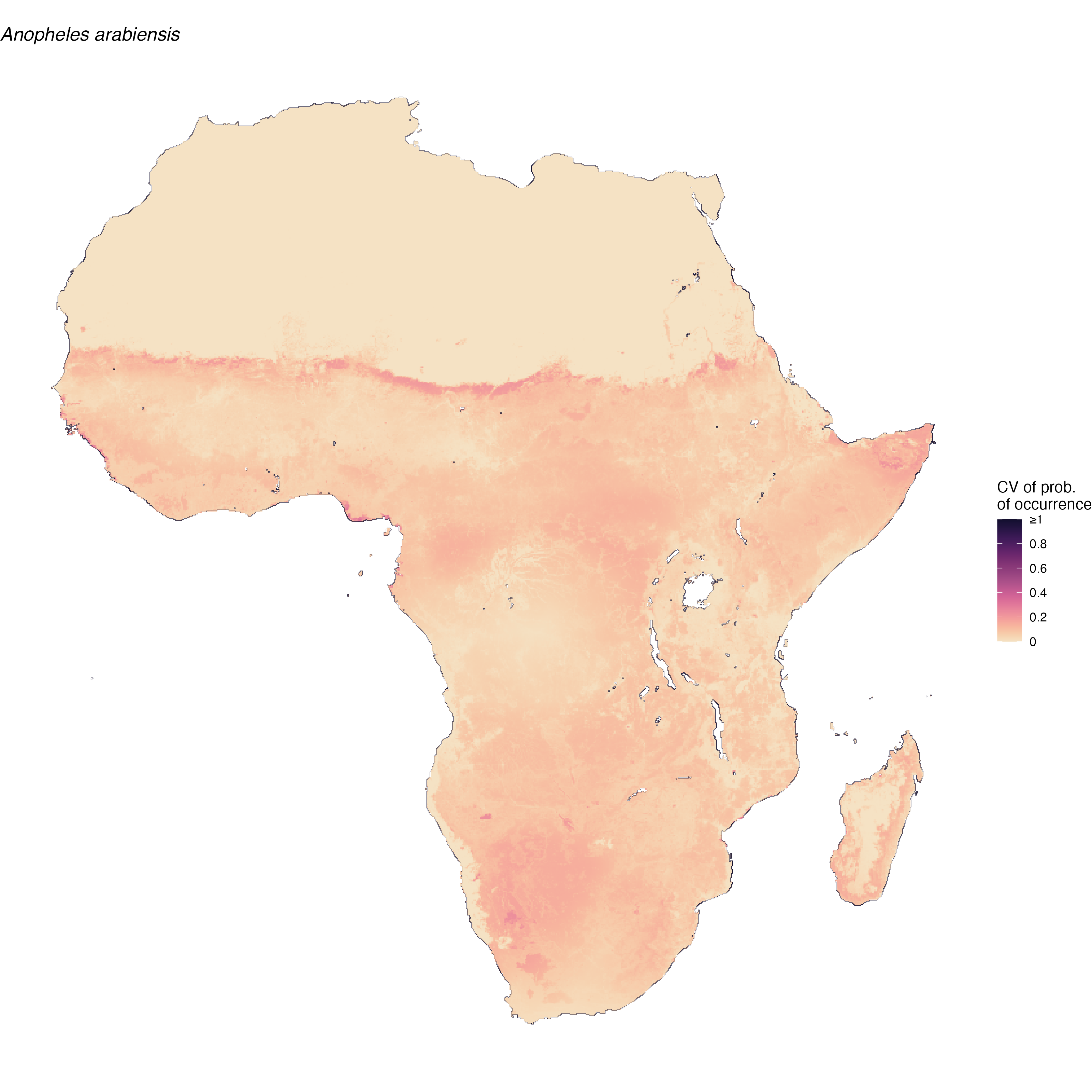

Figure S3: Coefficient of variation (posterior standard deviation divided by posterior mean) of the predicted probability of occurrence of Anopheles arabiensis.

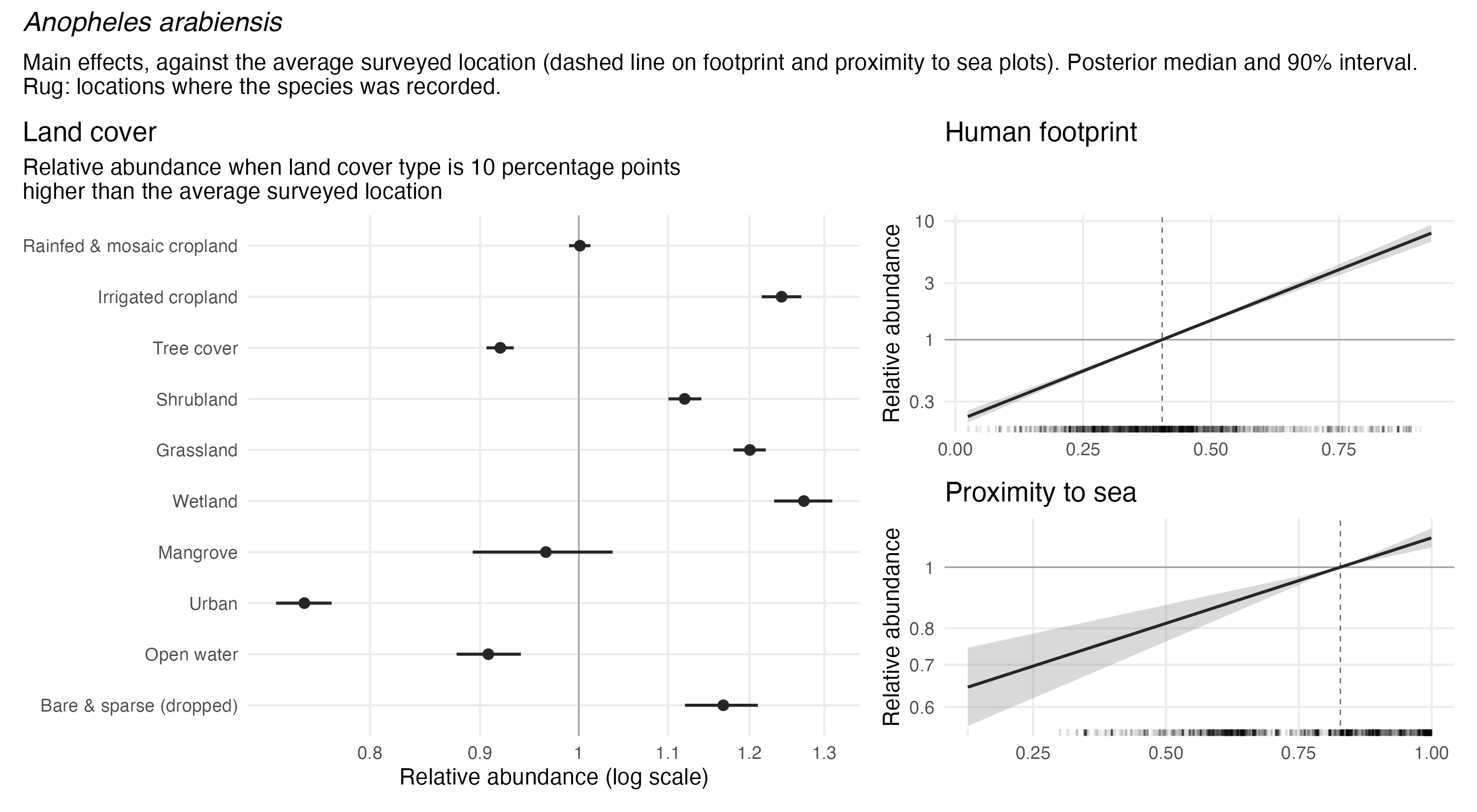

Figure S4: Main effects of land cover, human footprint and proximity to sea on the relative abundance of Anopheles arabiensis, against the average surveyed location (posterior median and 90% credible interval; log scale). Left: relative abundance when each land cover type is 10 percentage points higher than at the average surveyed location. Right: relative abundance across the range of human footprint (top) and proximity to sea (bottom); the dashed line marks the average surveyed location. Rug: locations where the species was recorded.

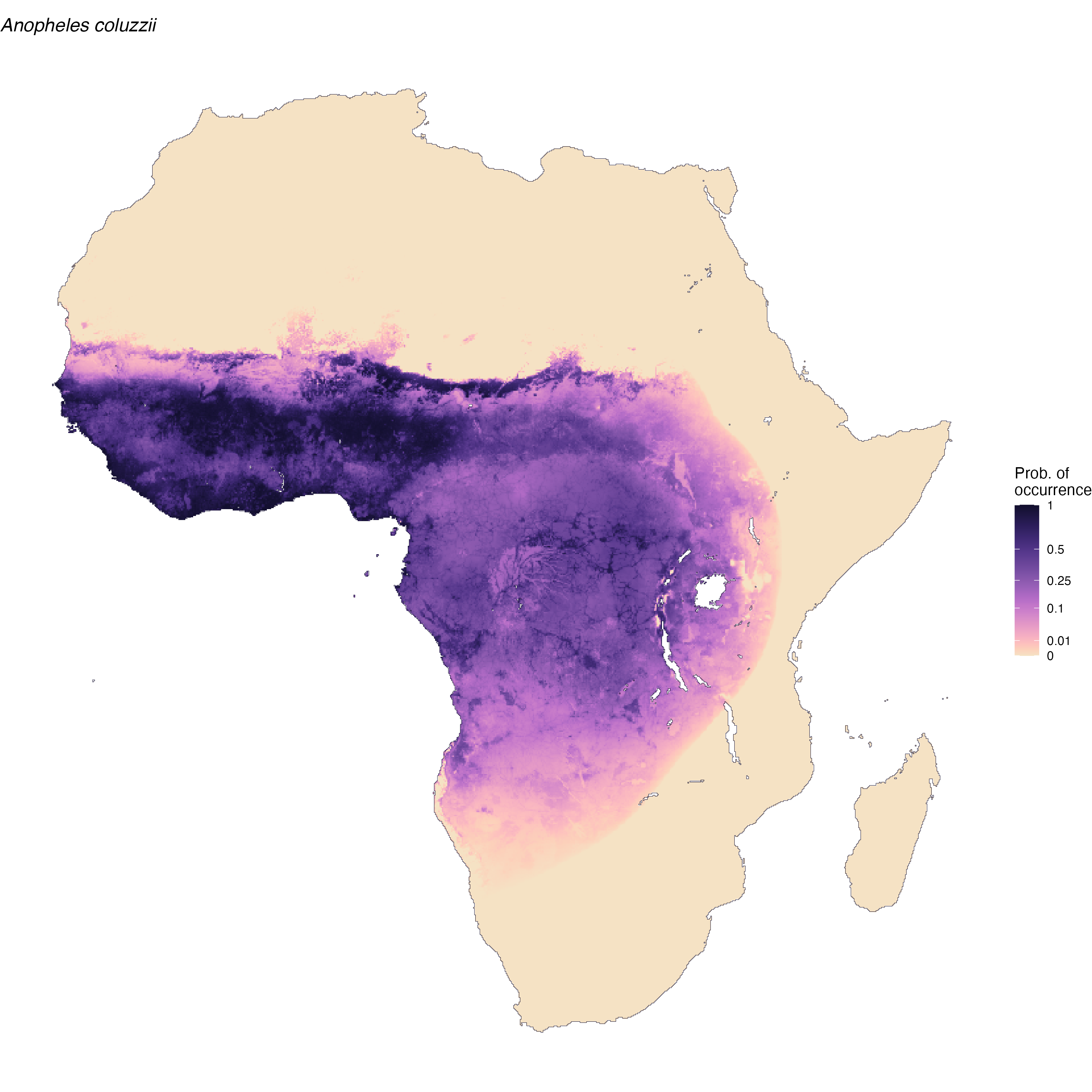

Figure S5: Predicted probability of occurrence of Anopheles coluzzii (posterior mean of probability of one or more individuals present for indoor human landing catch). Shading on square-root scale.

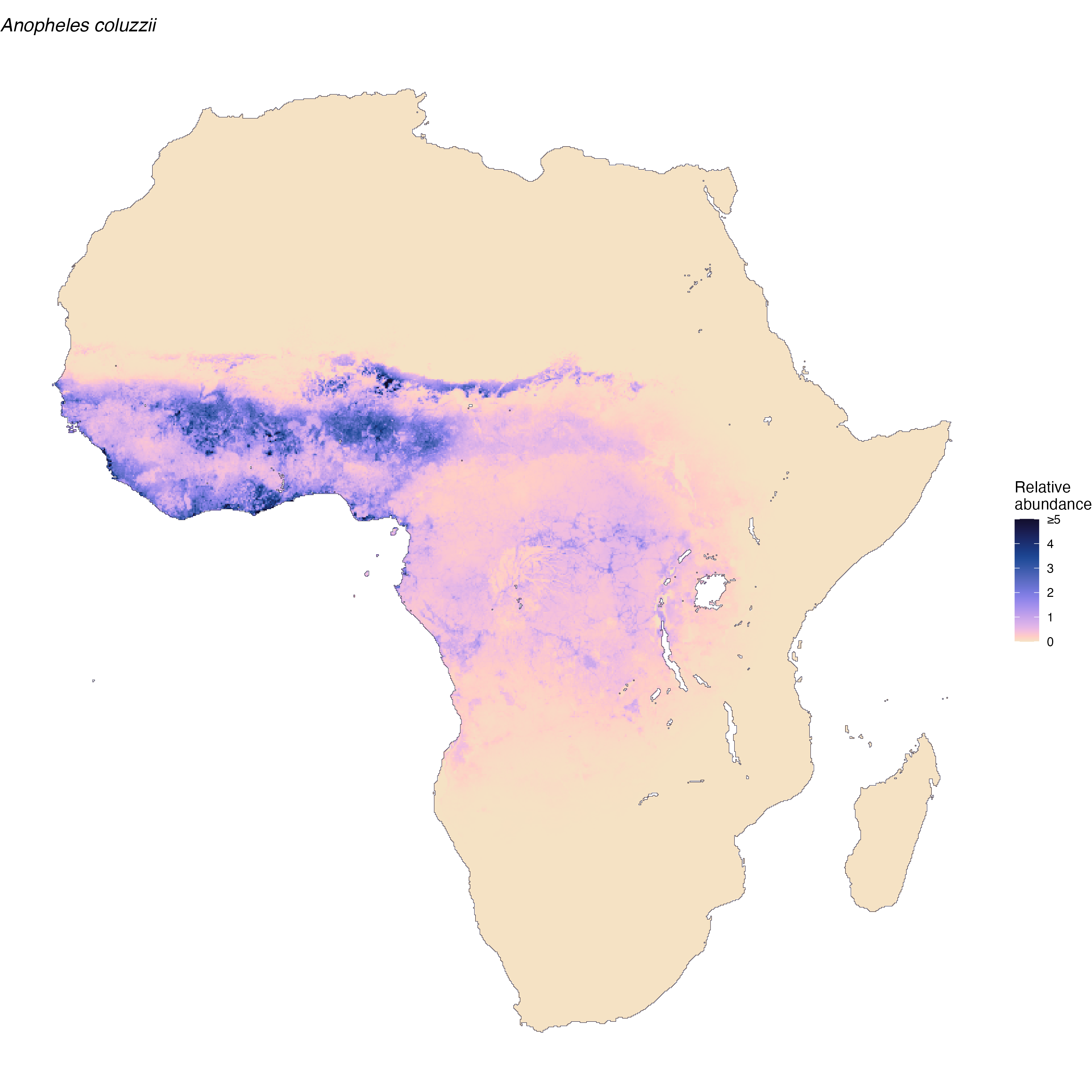

Figure S6: Predicted relative abundance of Anopheles coluzzii (posterior median of λ for indoor human landing catch).

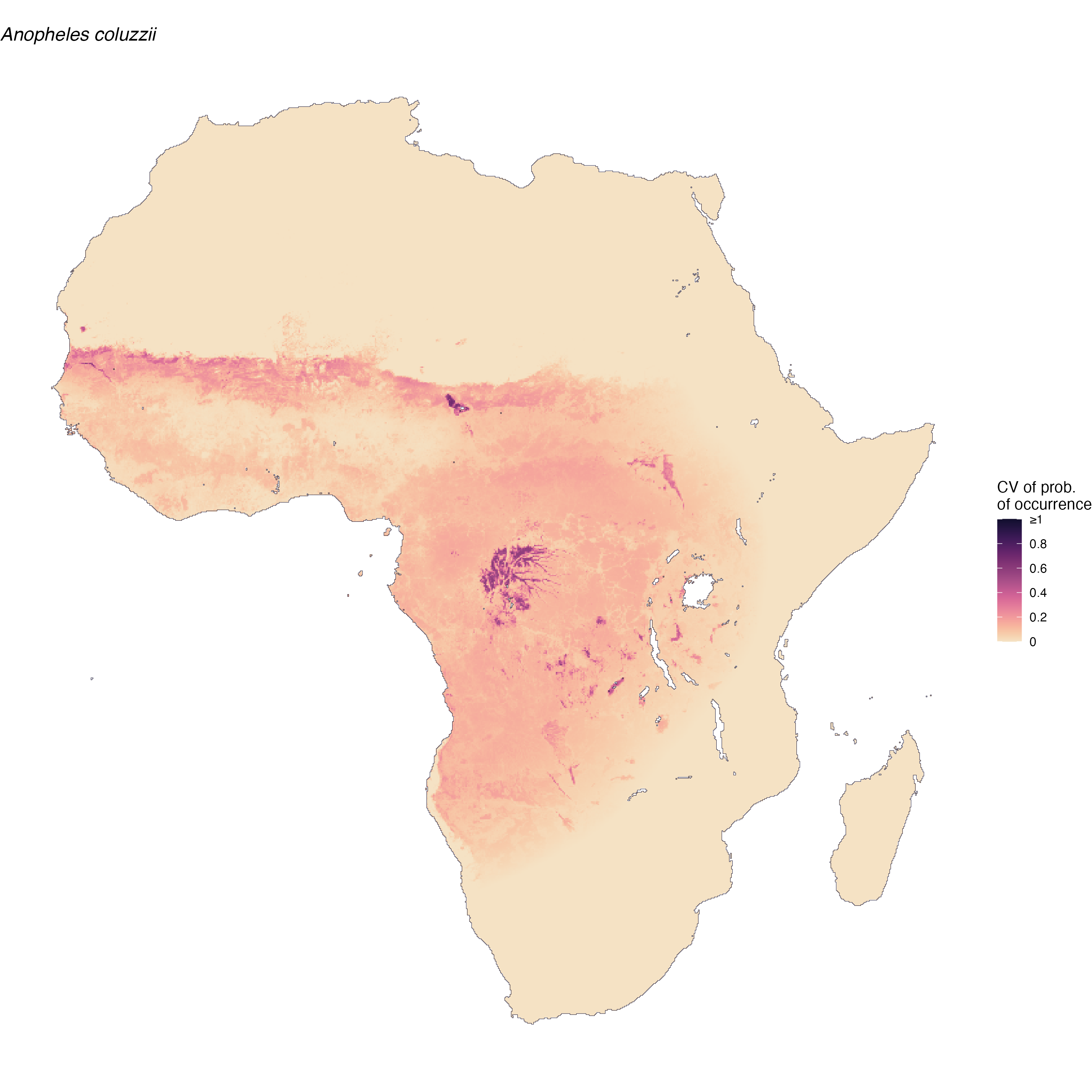

Figure S7: Coefficient of variation (posterior standard deviation divided by posterior mean) of the predicted probability of occurrence of Anopheles coluzzii.

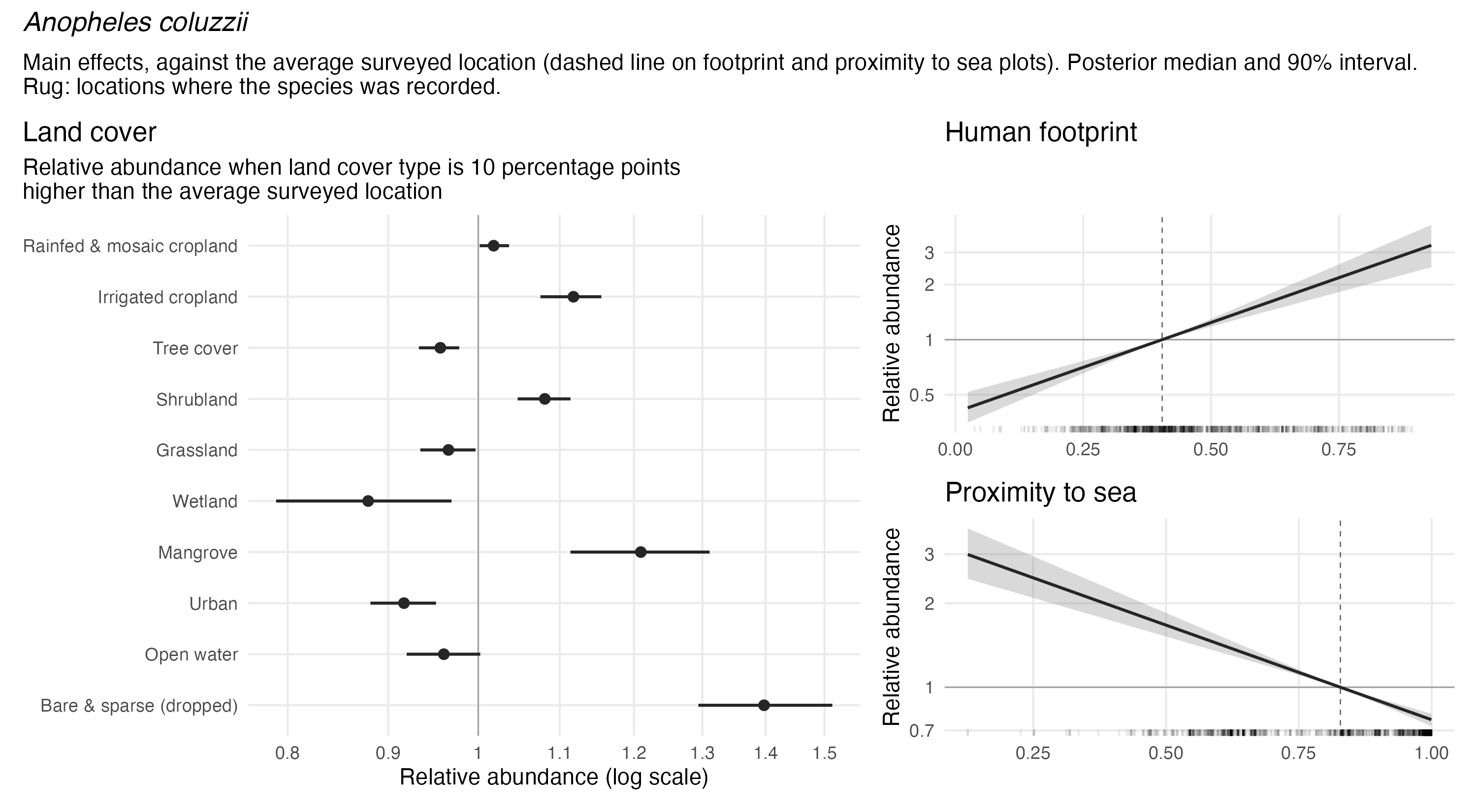

Figure S8: Main effects of land cover, human footprint and proximity to sea on the relative abundance of Anopheles coluzzii, against the average surveyed location (posterior median and 90% credible interval; log scale). Left: relative abundance when each land cover type is 10 percentage points higher than at the average surveyed location. Right: relative abundance across the range of human footprint (top) and proximity to sea (bottom); the dashed line marks the average surveyed location. Rug: locations where the species was recorded.

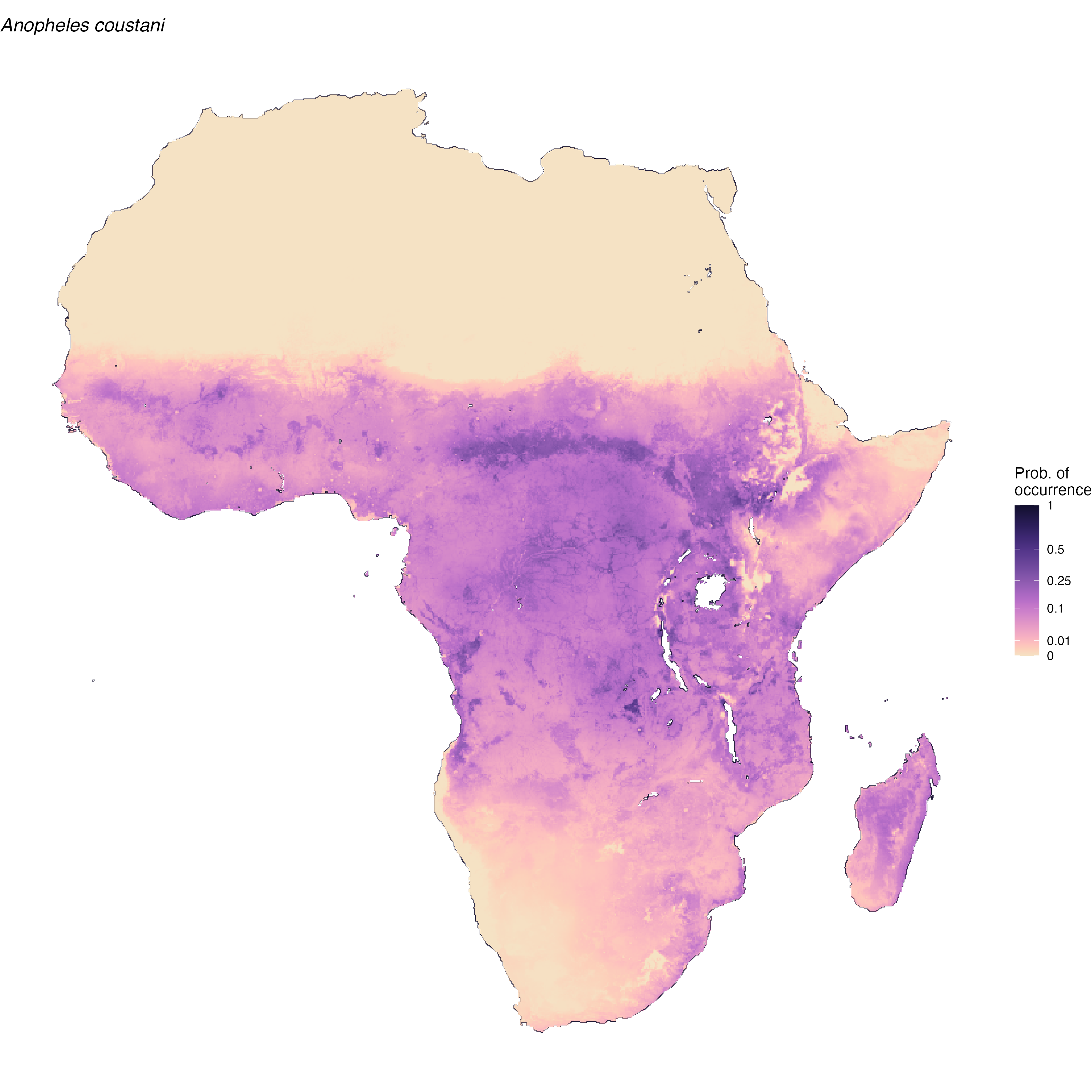

Figure S9: Predicted probability of occurrence of Anopheles coustani (posterior mean of probability of one or more individuals present for indoor human landing catch). Shading on square-root scale.

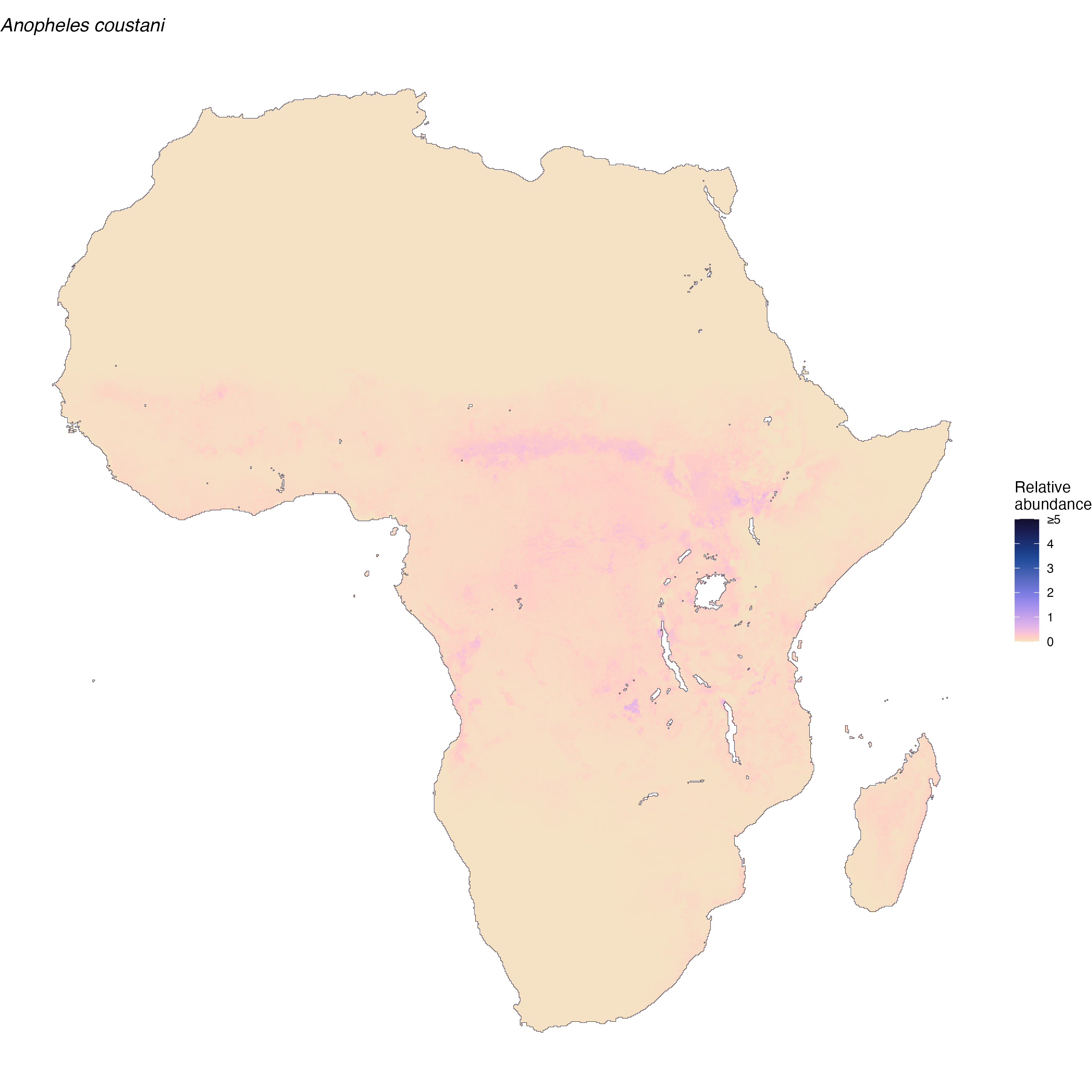

Figure S10: Predicted relative abundance of Anopheles coustani (posterior median of λ for indoor human landing catch).

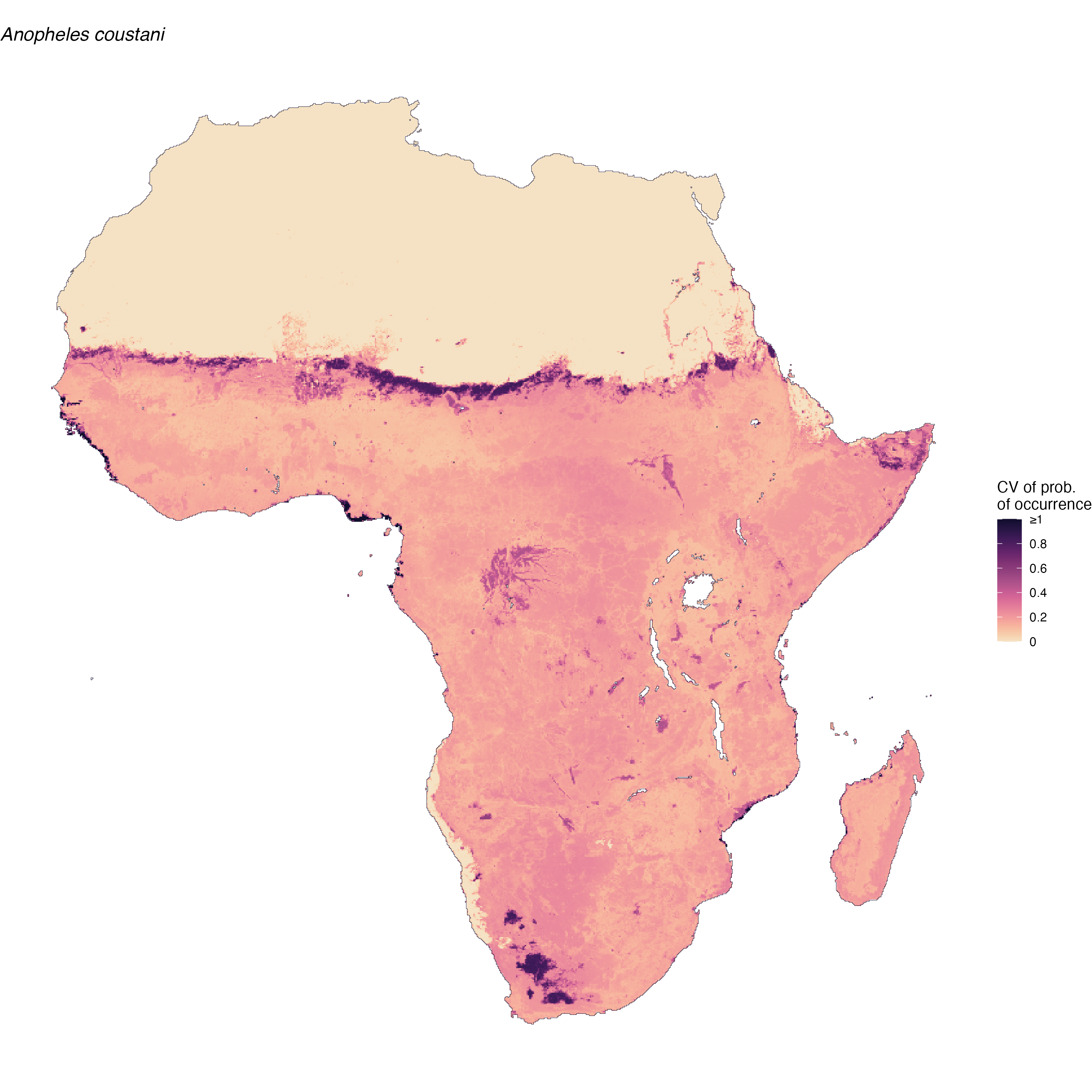

Figure S11: Coefficient of variation (posterior standard deviation divided by posterior mean) of the predicted probability of occurrence of Anopheles coustani.

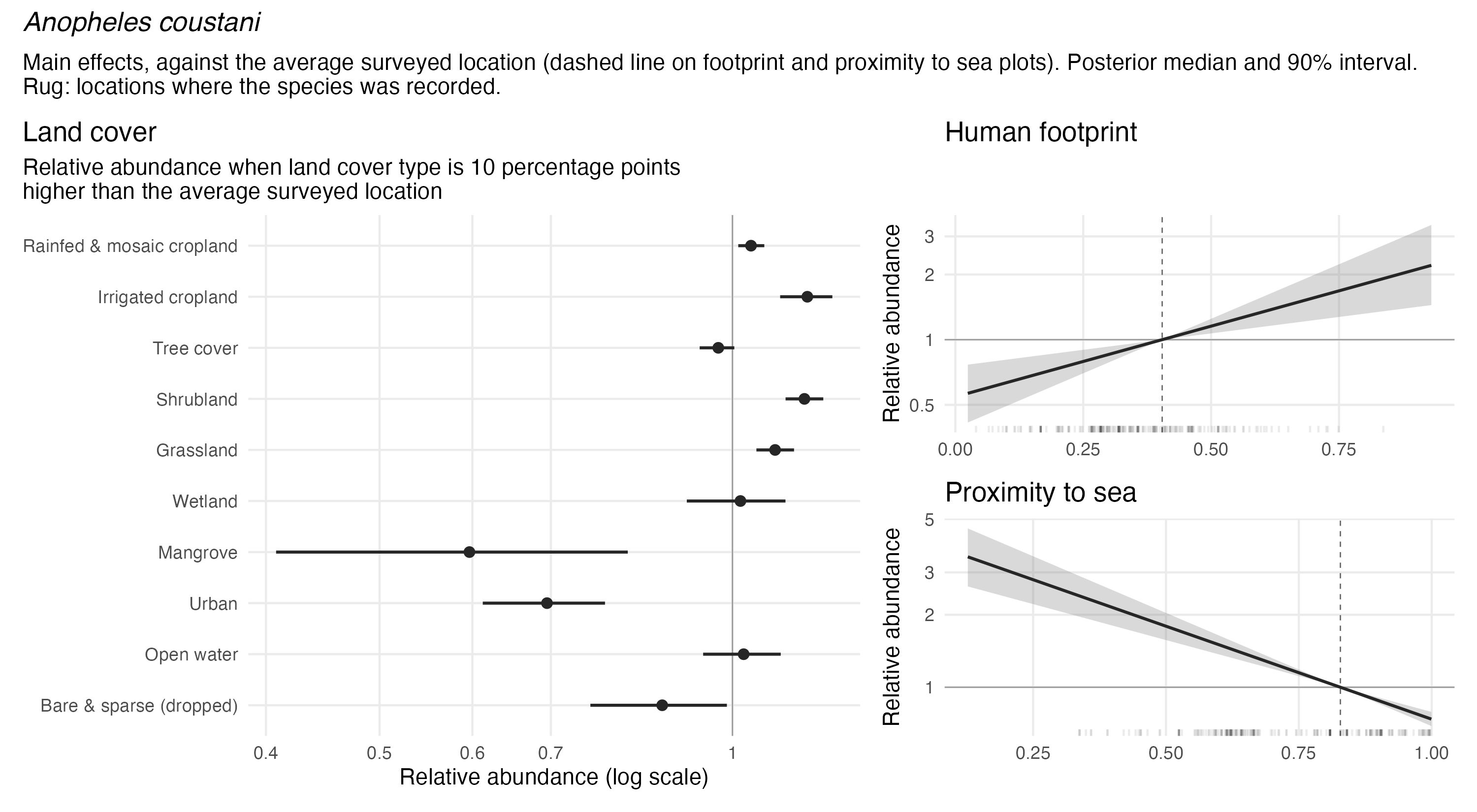

Figure S12: Main effects of land cover, human footprint and proximity to sea on the relative abundance of Anopheles coustani, against the average surveyed location (posterior median and 90% credible interval; log scale). Left: relative abundance when each land cover type is 10 percentage points higher than at the average surveyed location. Right: relative abundance across the range of human footprint (top) and proximity to sea (bottom); the dashed line marks the average surveyed location. Rug: locations where the species was recorded.

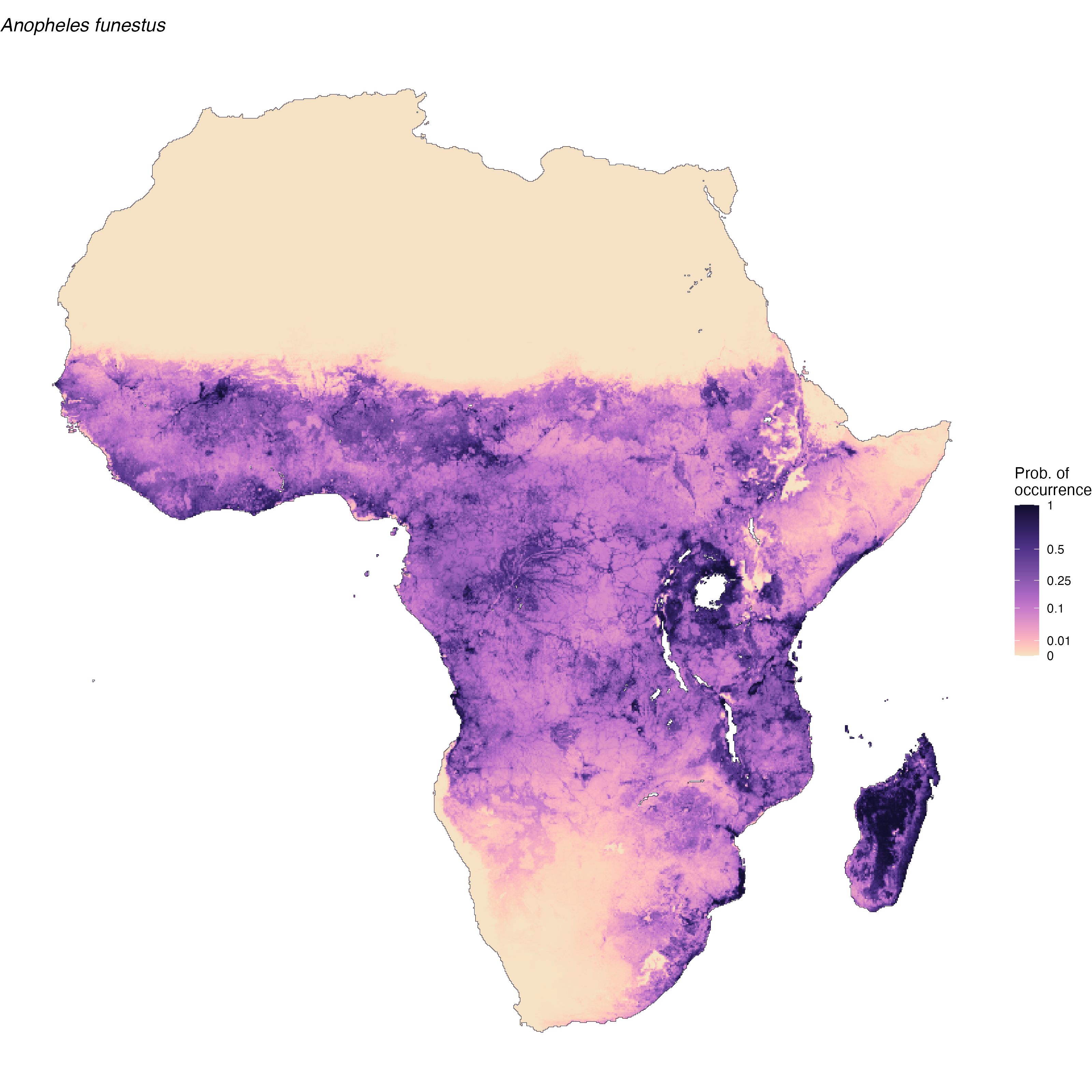

Figure S13: Predicted probability of occurrence of Anopheles funestus (posterior mean of probability of one or more individuals present for indoor human landing catch). Shading on square-root scale.

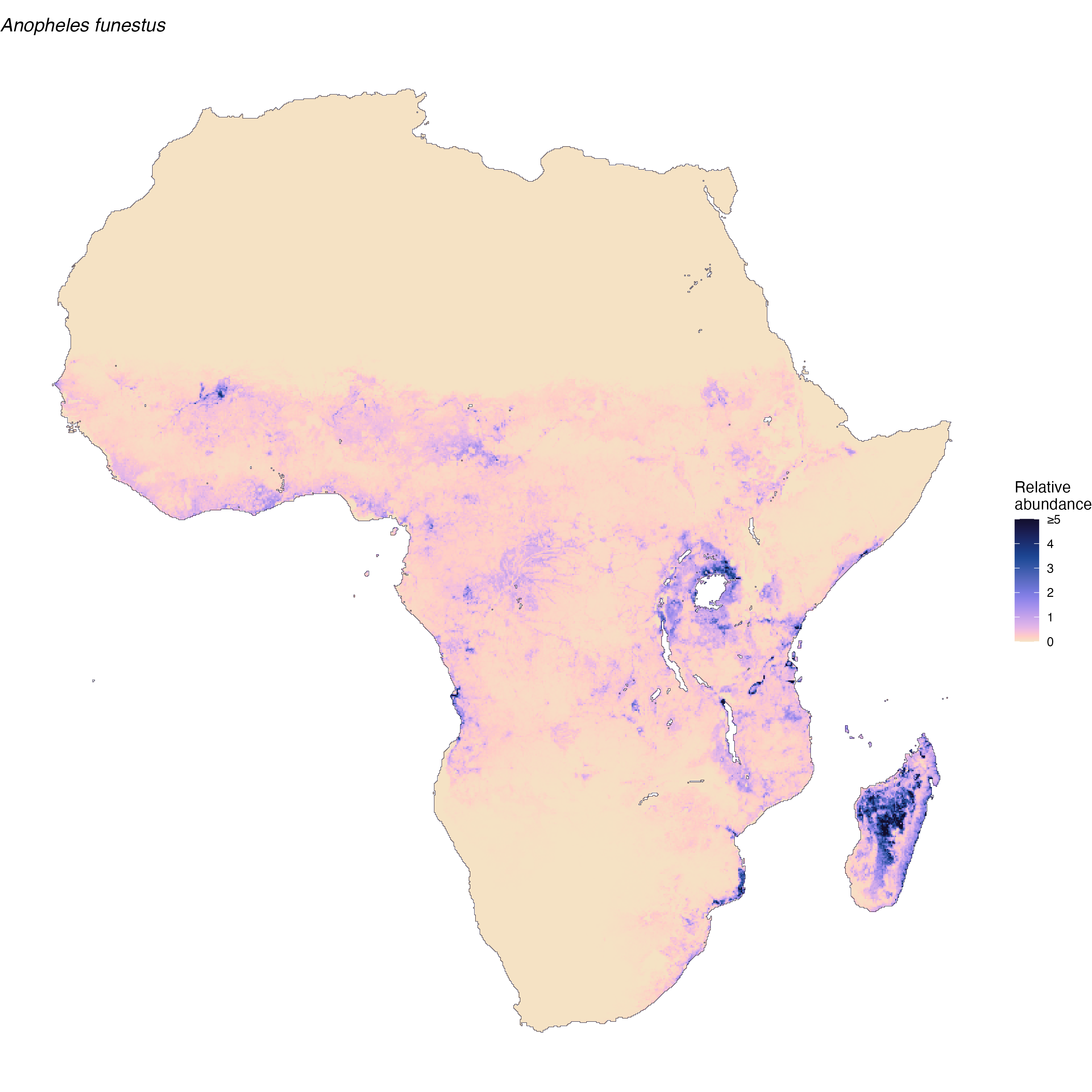

Figure S14: Predicted relative abundance of Anopheles funestus (posterior median of λ for indoor human landing catch).

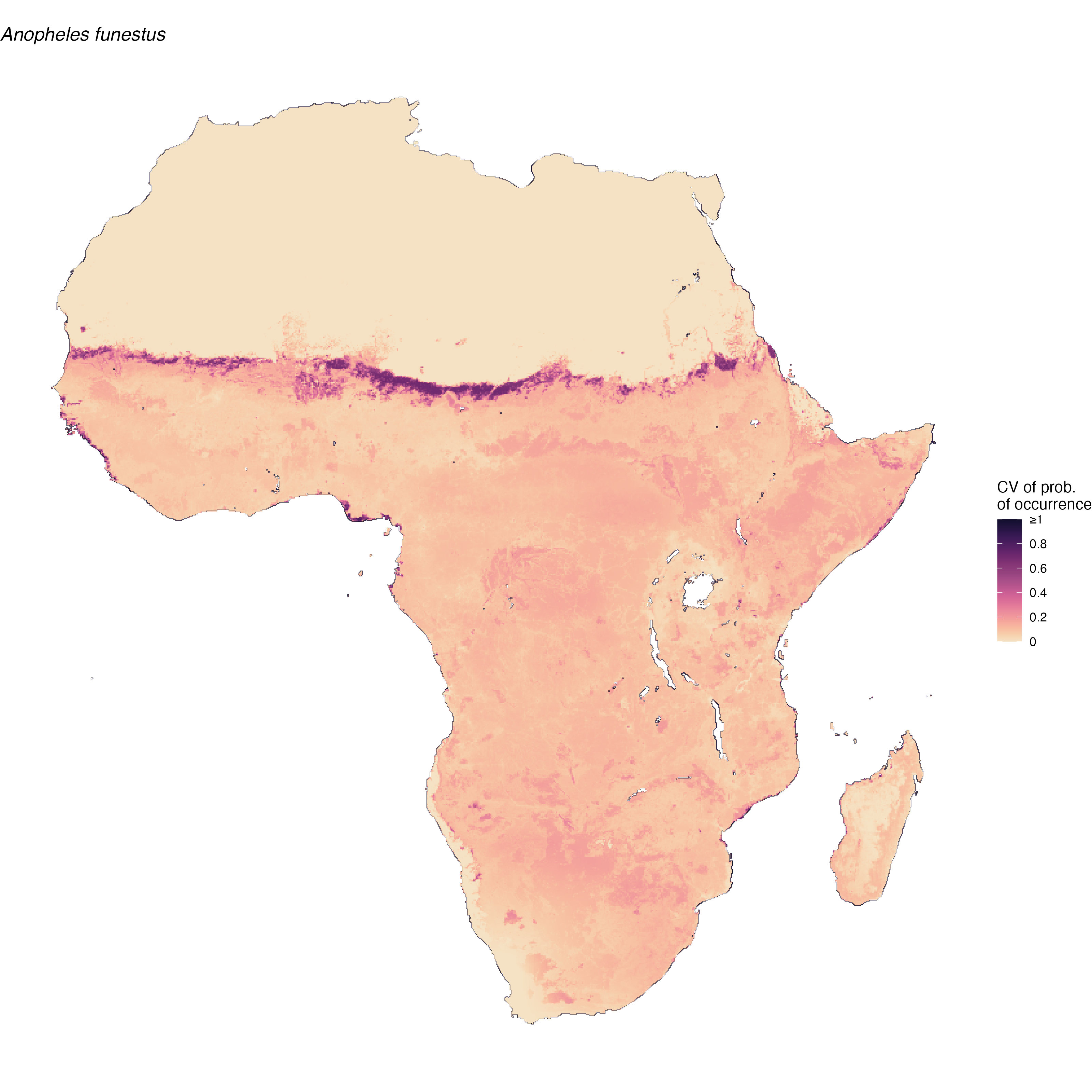

Figure S15: Coefficient of variation (posterior standard deviation divided by posterior mean) of the predicted probability of occurrence of Anopheles funestus.

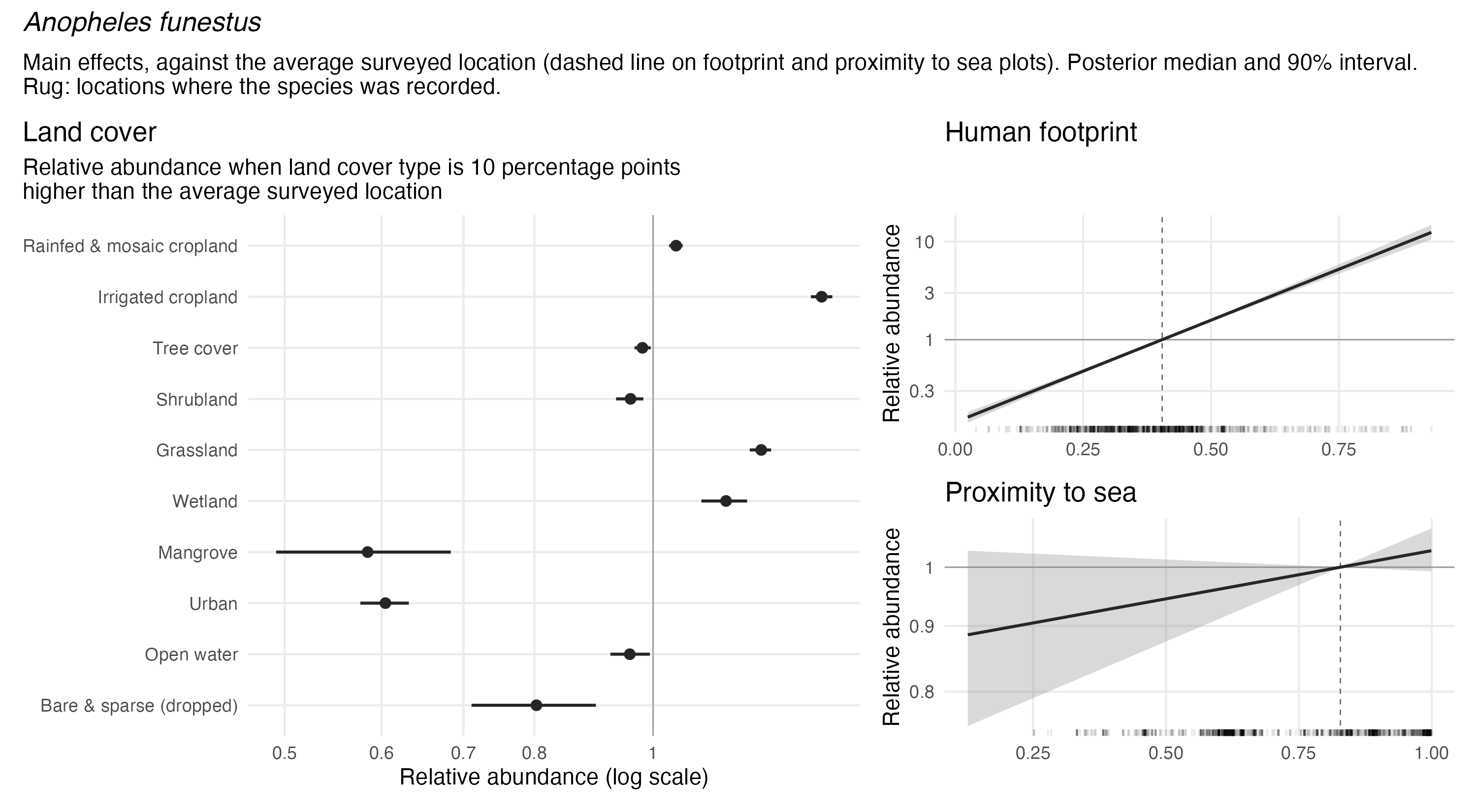

Figure S16: Main effects of land cover, human footprint and proximity to sea on the relative abundance of Anopheles funestus, against the average surveyed location (posterior median and 90% credible interval; log scale). Left: relative abundance when each land cover type is 10 percentage points higher than at the average surveyed location. Right: relative abundance across the range of human footprint (top) and proximity to sea (bottom); the dashed line marks the average surveyed location. Rug: locations where the species was recorded.

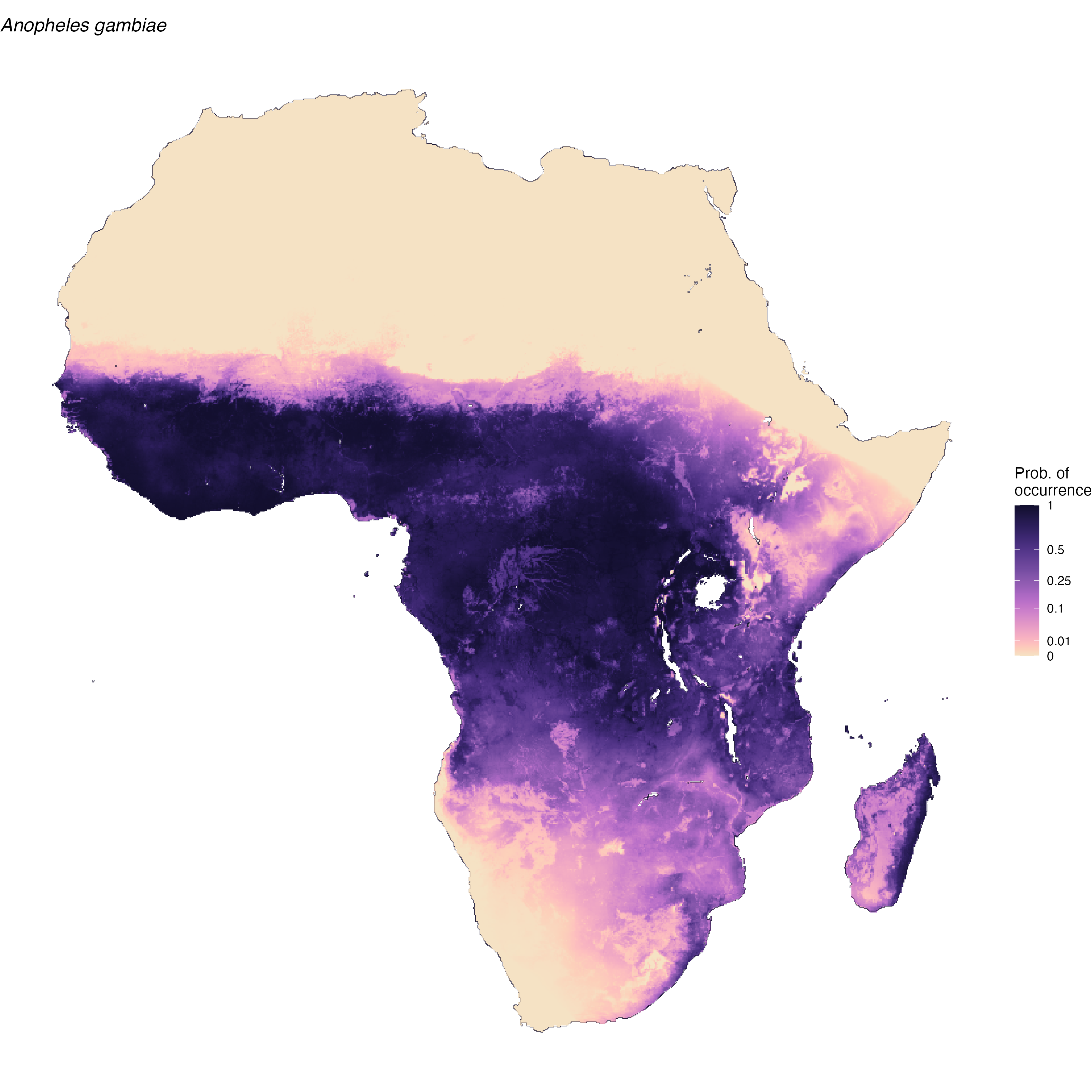

Figure S17: Predicted probability of occurrence of Anopheles gambiae (posterior mean of probability of one or more individuals present for indoor human landing catch). Shading on square-root scale.

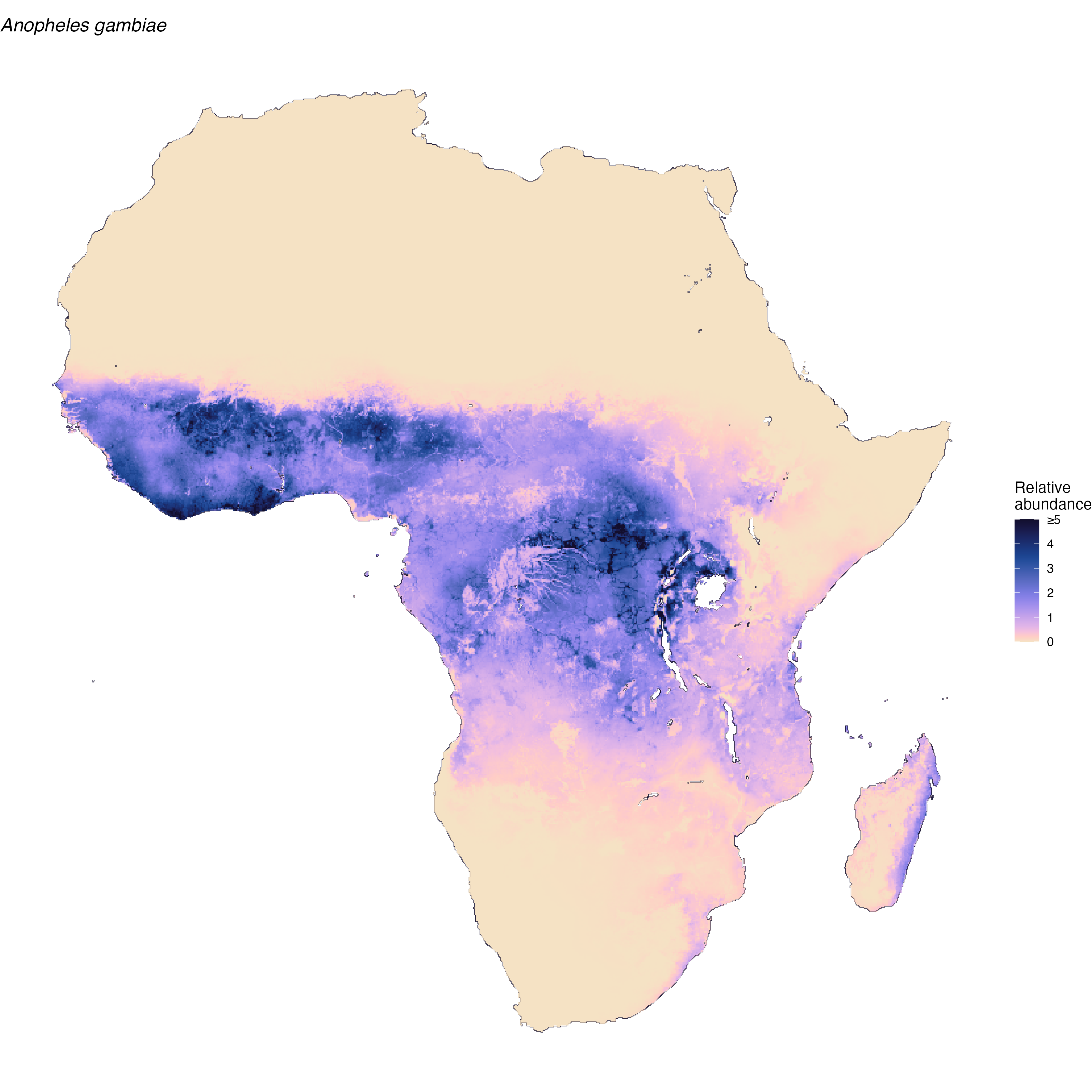

Figure S18: Predicted relative abundance of Anopheles gambiae (posterior median of λ for indoor human landing catch).

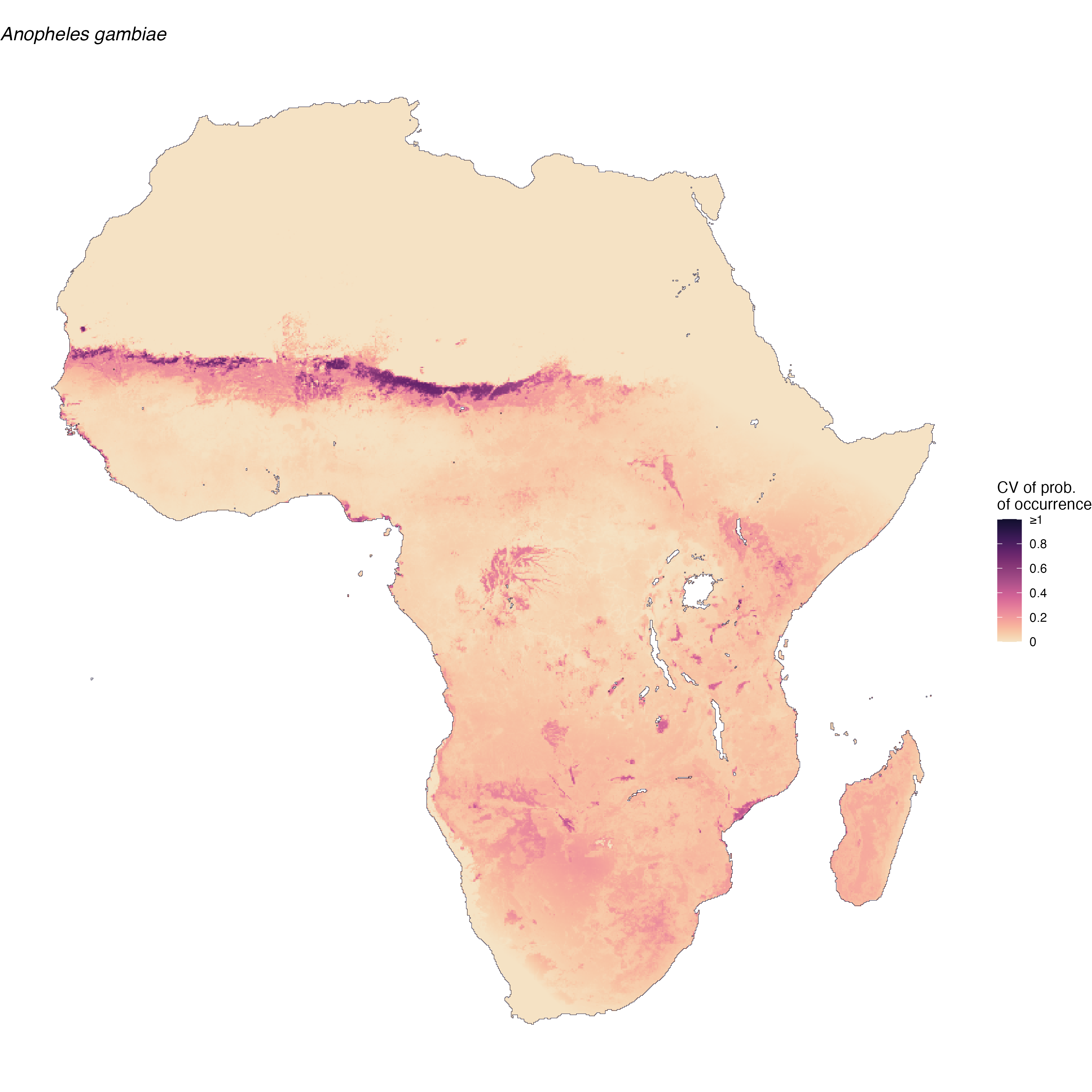

Figure S19: Coefficient of variation (posterior standard deviation divided by posterior mean) of the predicted probability of occurrence of Anopheles gambiae.

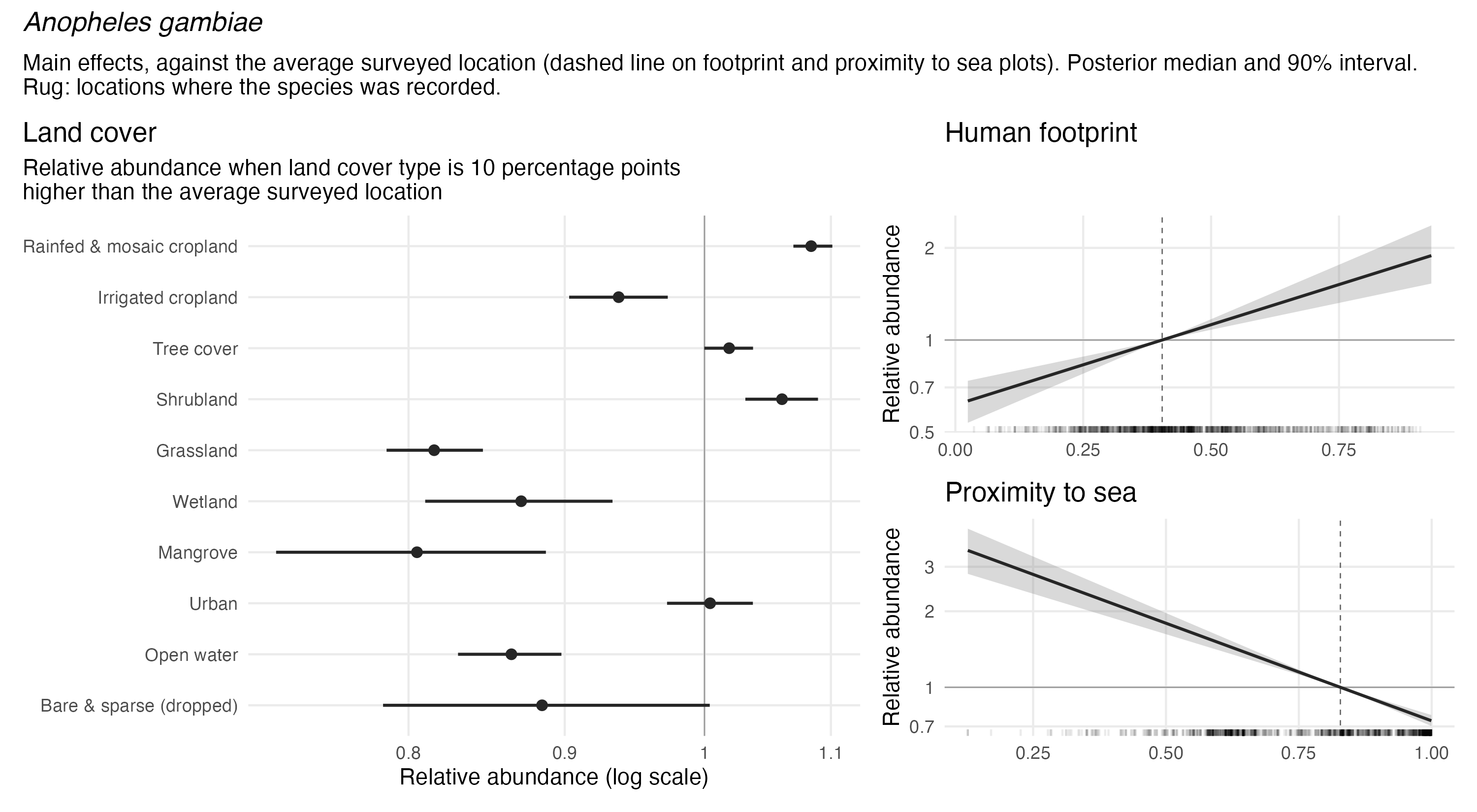

Figure S20: Main effects of land cover, human footprint and proximity to sea on the relative abundance of Anopheles gambiae, against the average surveyed location (posterior median and 90% credible interval; log scale). Left: relative abundance when each land cover type is 10 percentage points higher than at the average surveyed location. Right: relative abundance across the range of human footprint (top) and proximity to sea (bottom); the dashed line marks the average surveyed location. Rug: locations where the species was recorded.

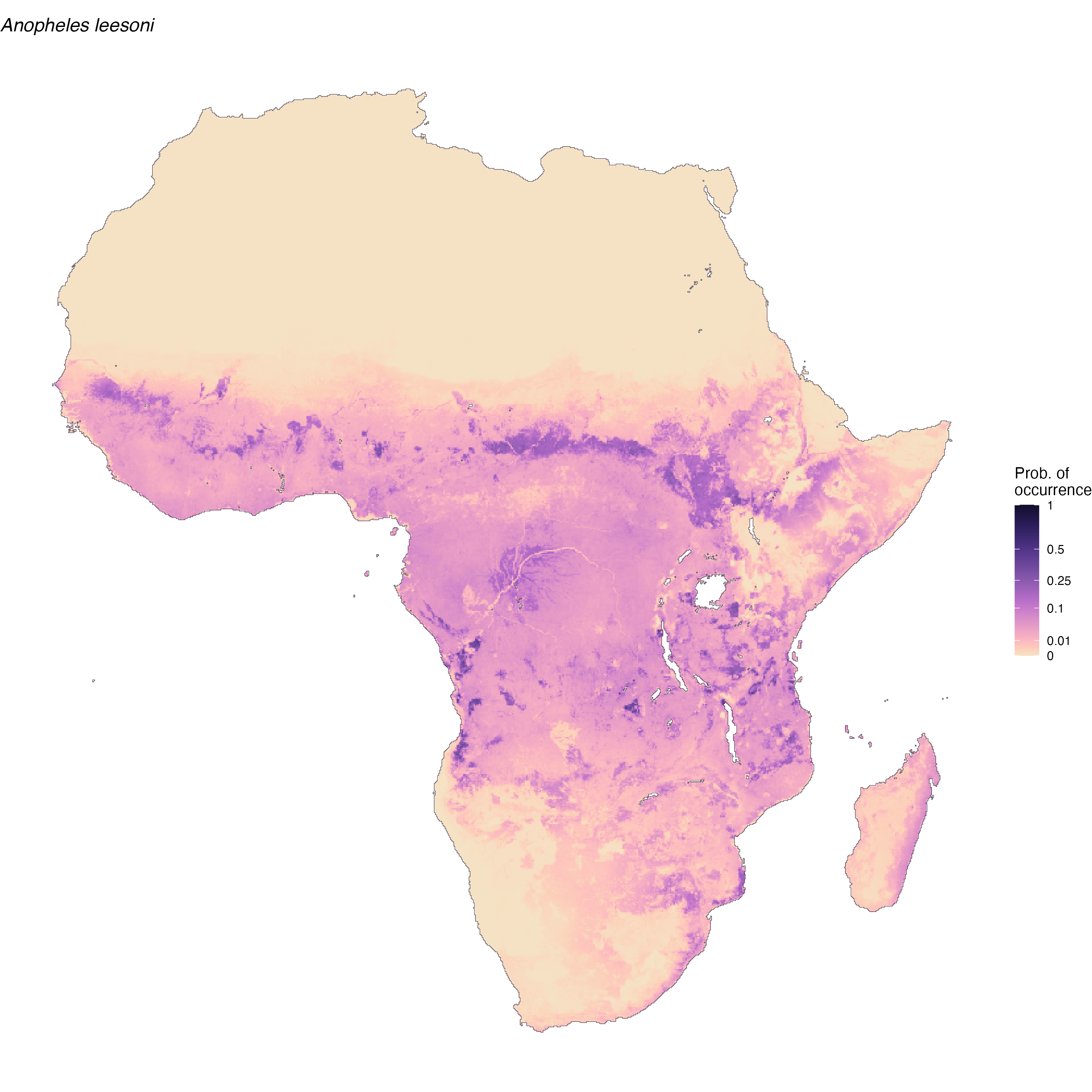

Figure S21: Predicted probability of occurrence of Anopheles leesoni (posterior mean of probability of one or more individuals present for indoor human landing catch). Shading on square-root scale.

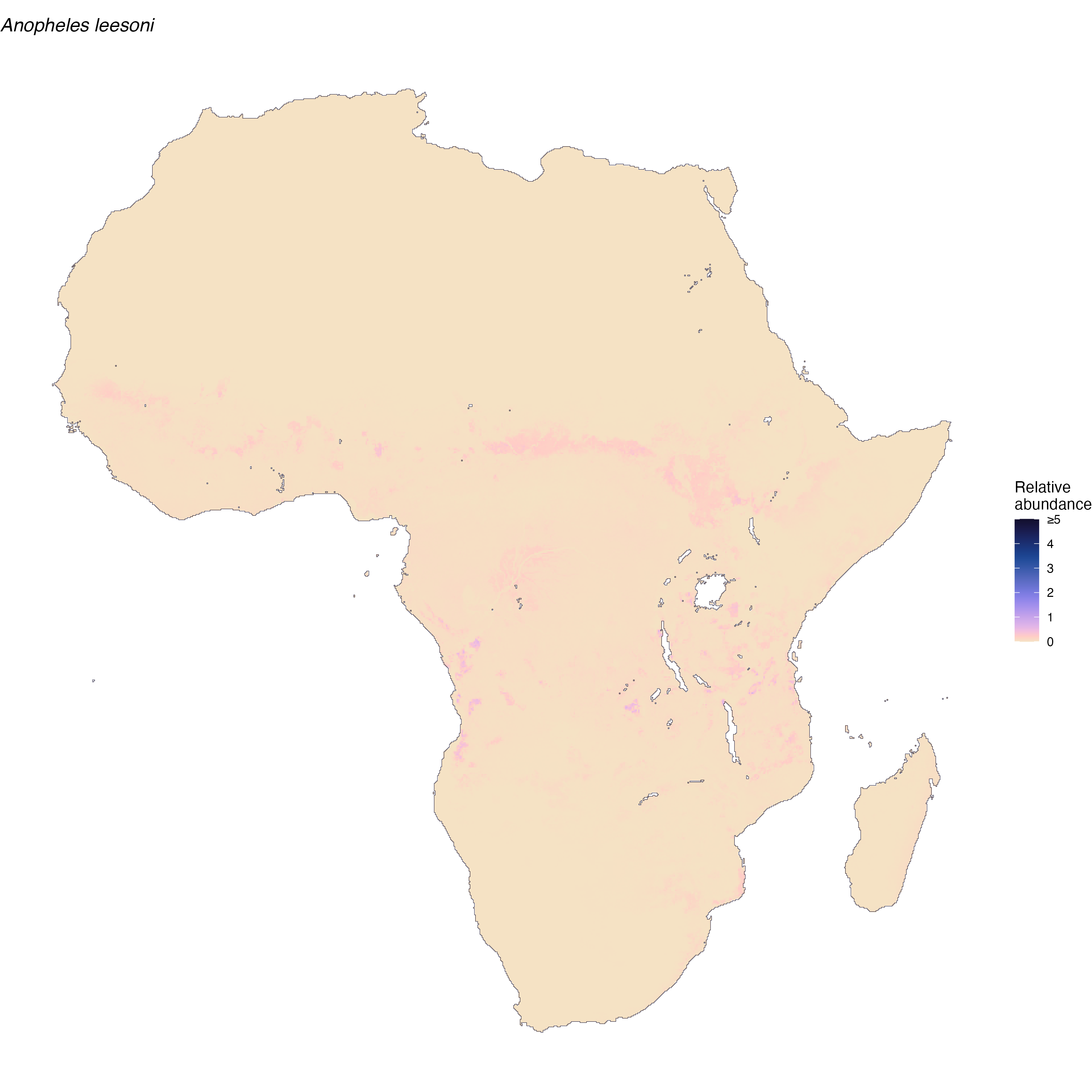

Figure S22: Predicted relative abundance of Anopheles leesoni (posterior median of λ for indoor human landing catch).

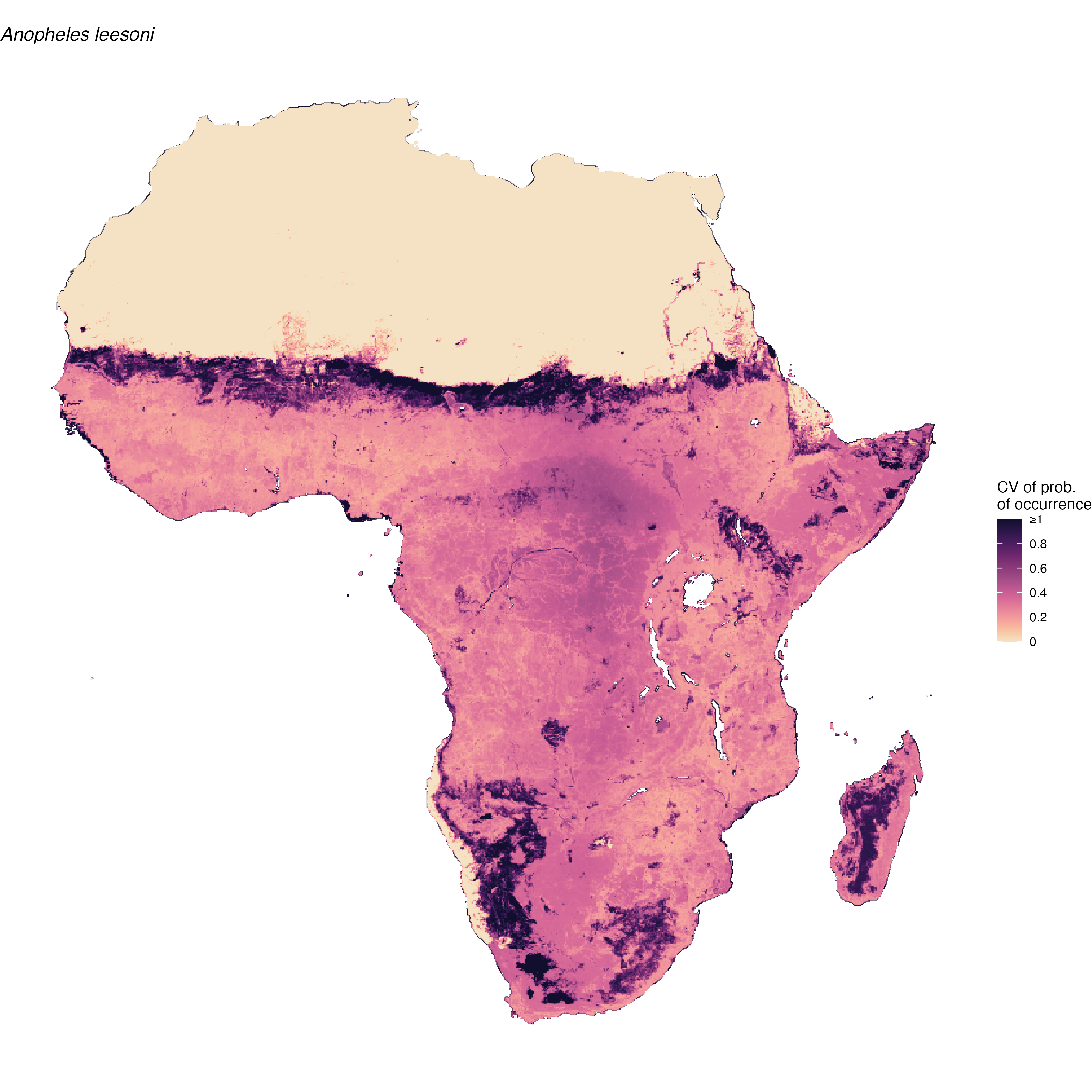

Figure S23: Coefficient of variation (posterior standard deviation divided by posterior mean) of the predicted probability of occurrence of Anopheles leesoni.

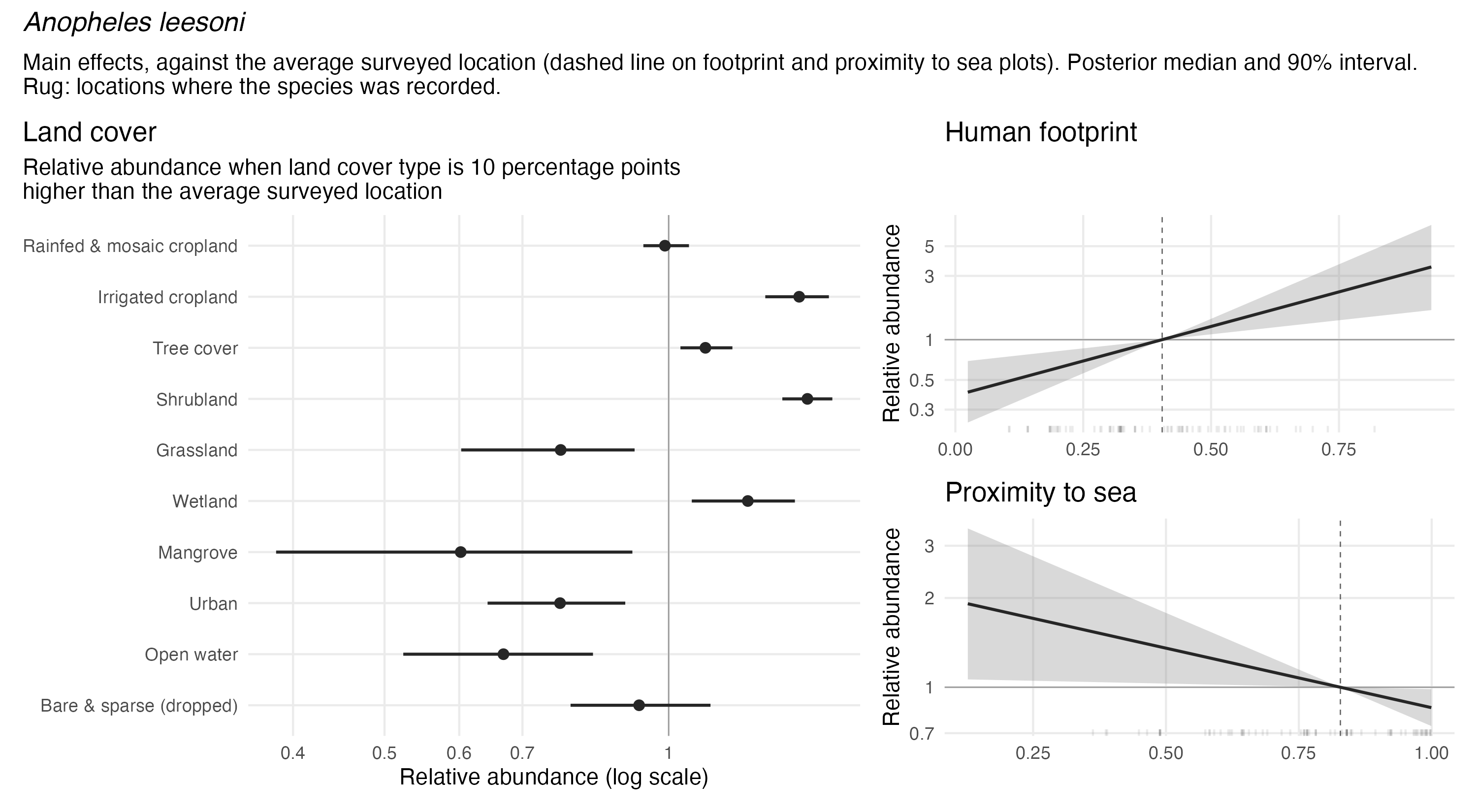

Figure S24: Main effects of land cover, human footprint and proximity to sea on the relative abundance of Anopheles leesoni, against the average surveyed location (posterior median and 90% credible interval; log scale). Left: relative abundance when each land cover type is 10 percentage points higher than at the average surveyed location. Right: relative abundance across the range of human footprint (top) and proximity to sea (bottom); the dashed line marks the average surveyed location. Rug: locations where the species was recorded.

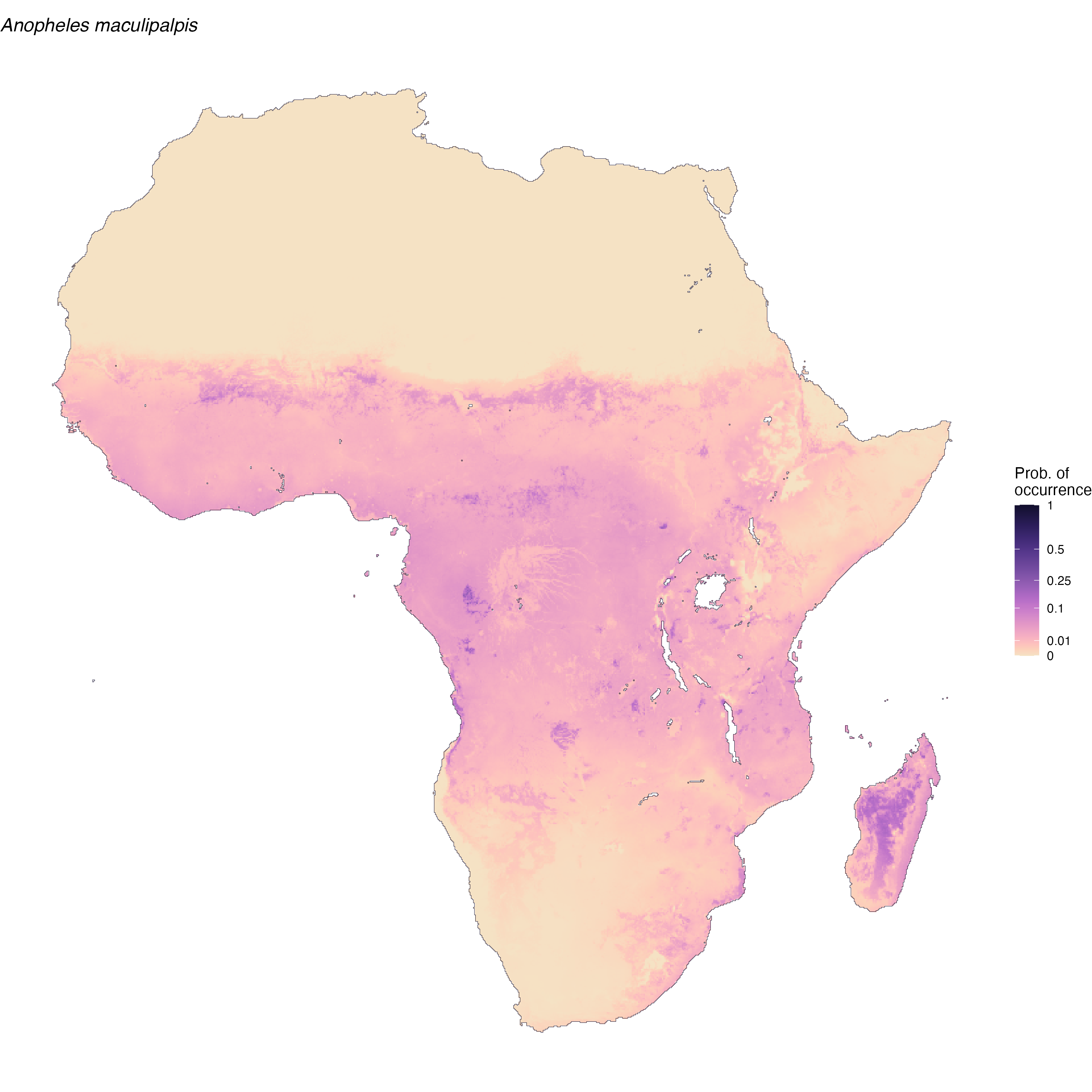

Figure S25: Predicted probability of occurrence of Anopheles maculipalpis (posterior mean of probability of one or more individuals present for indoor human landing catch). Shading on square-root scale.

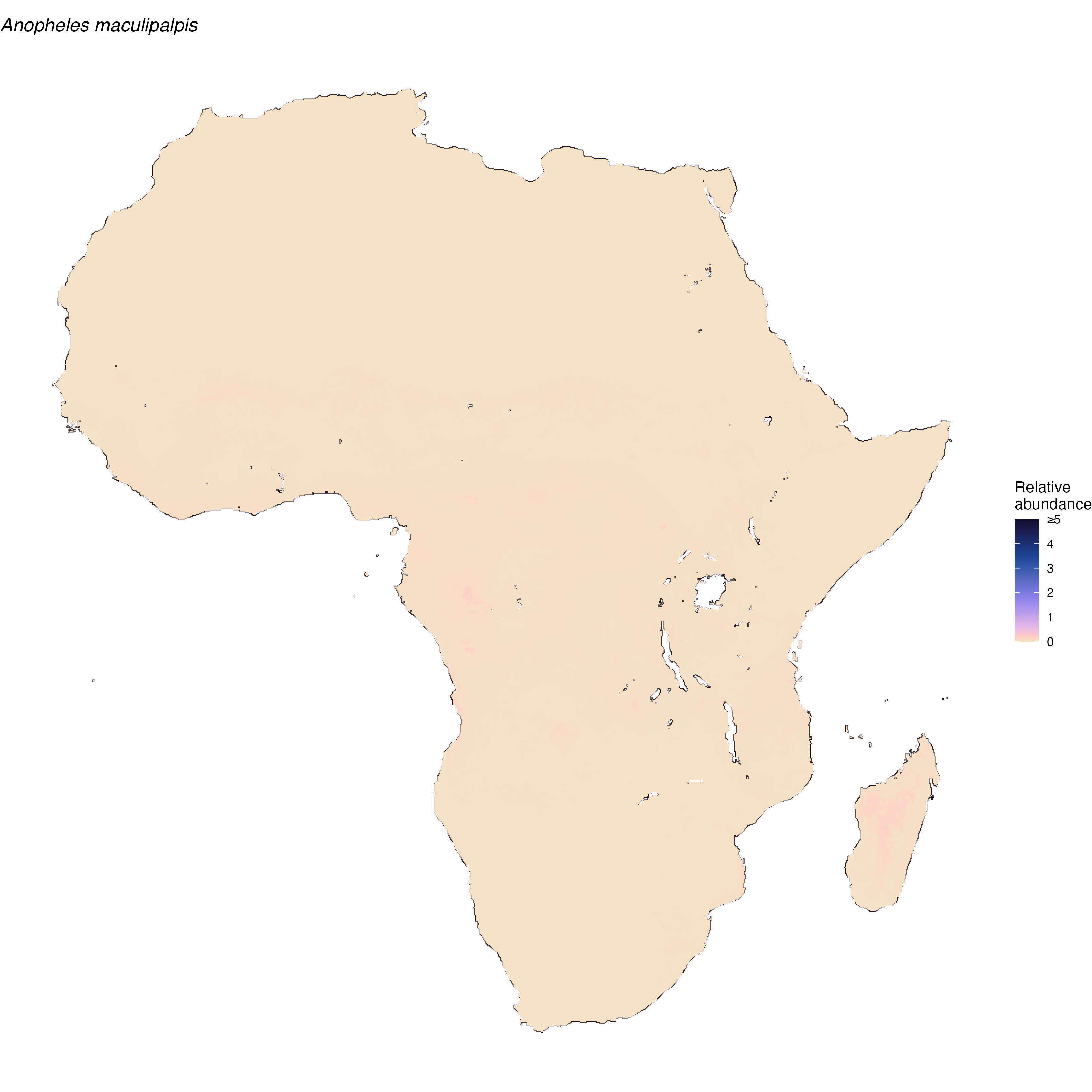

Figure S26: Predicted relative abundance of Anopheles maculipalpis (posterior median of λ for indoor human landing catch).

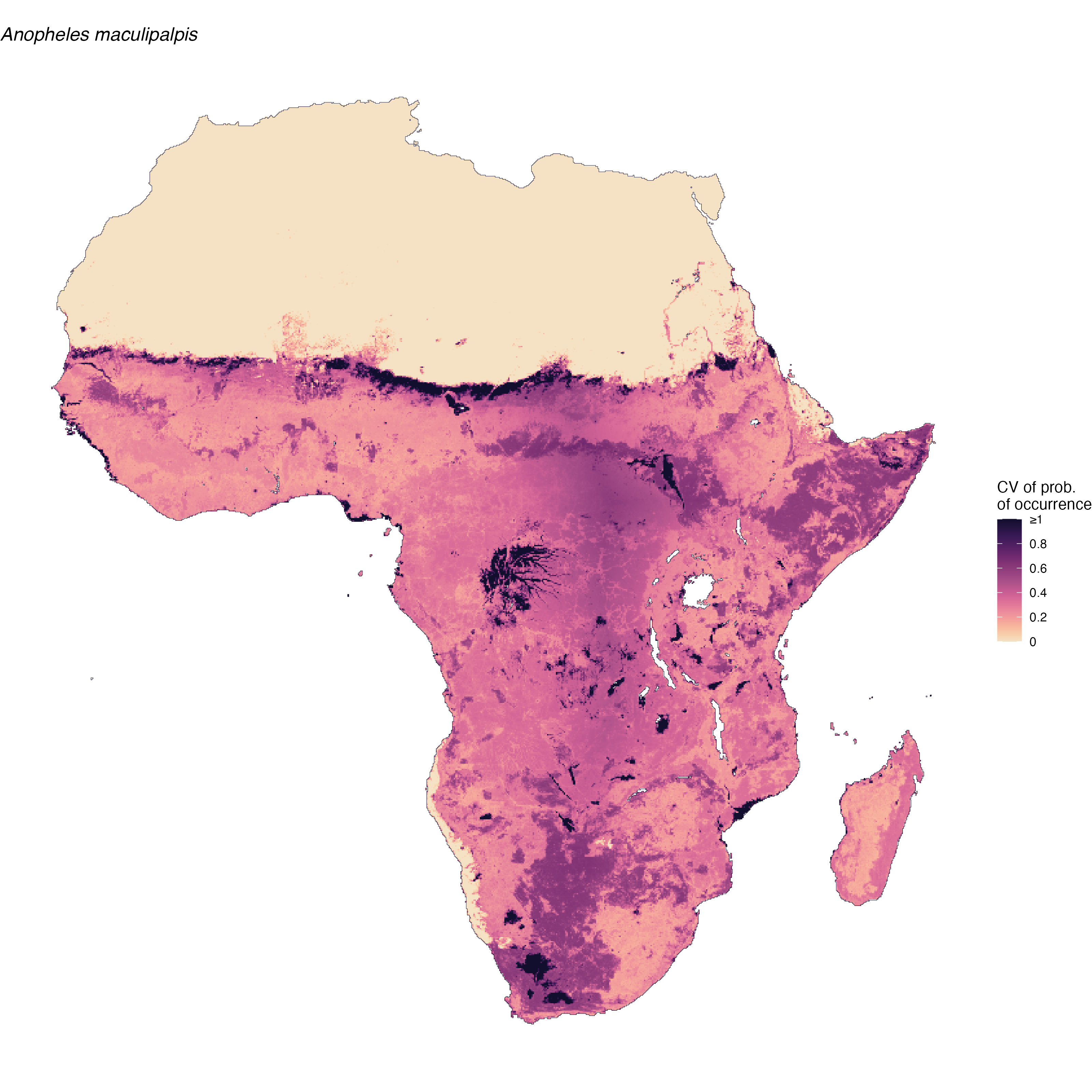

Figure S27: Coefficient of variation (posterior standard deviation divided by posterior mean) of the predicted probability of occurrence of Anopheles maculipalpis.

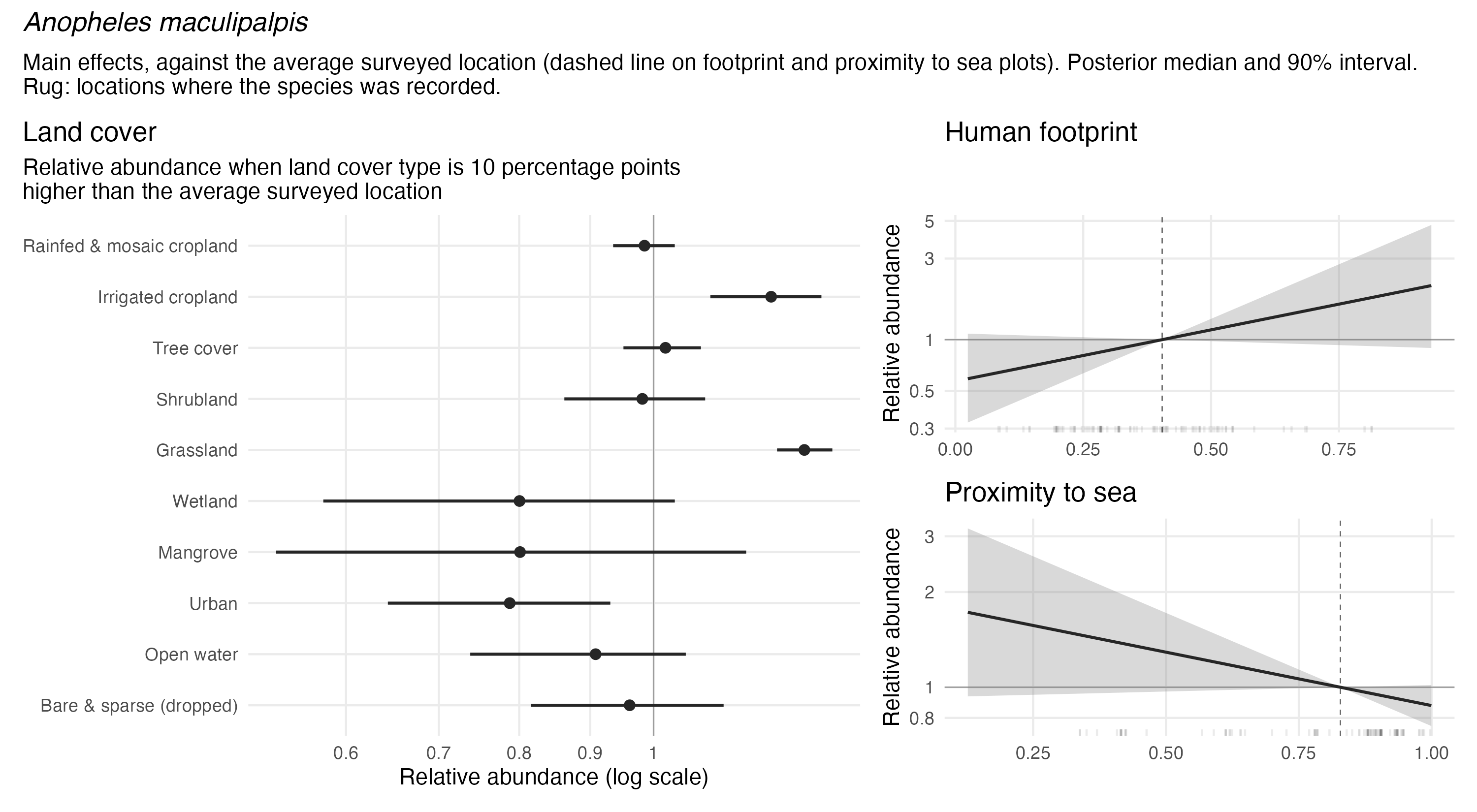

Figure S28: Main effects of land cover, human footprint and proximity to sea on the relative abundance of Anopheles maculipalpis, against the average surveyed location (posterior median and 90% credible interval; log scale). Left: relative abundance when each land cover type is 10 percentage points higher than at the average surveyed location. Right: relative abundance across the range of human footprint (top) and proximity to sea (bottom); the dashed line marks the average surveyed location. Rug: locations where the species was recorded.

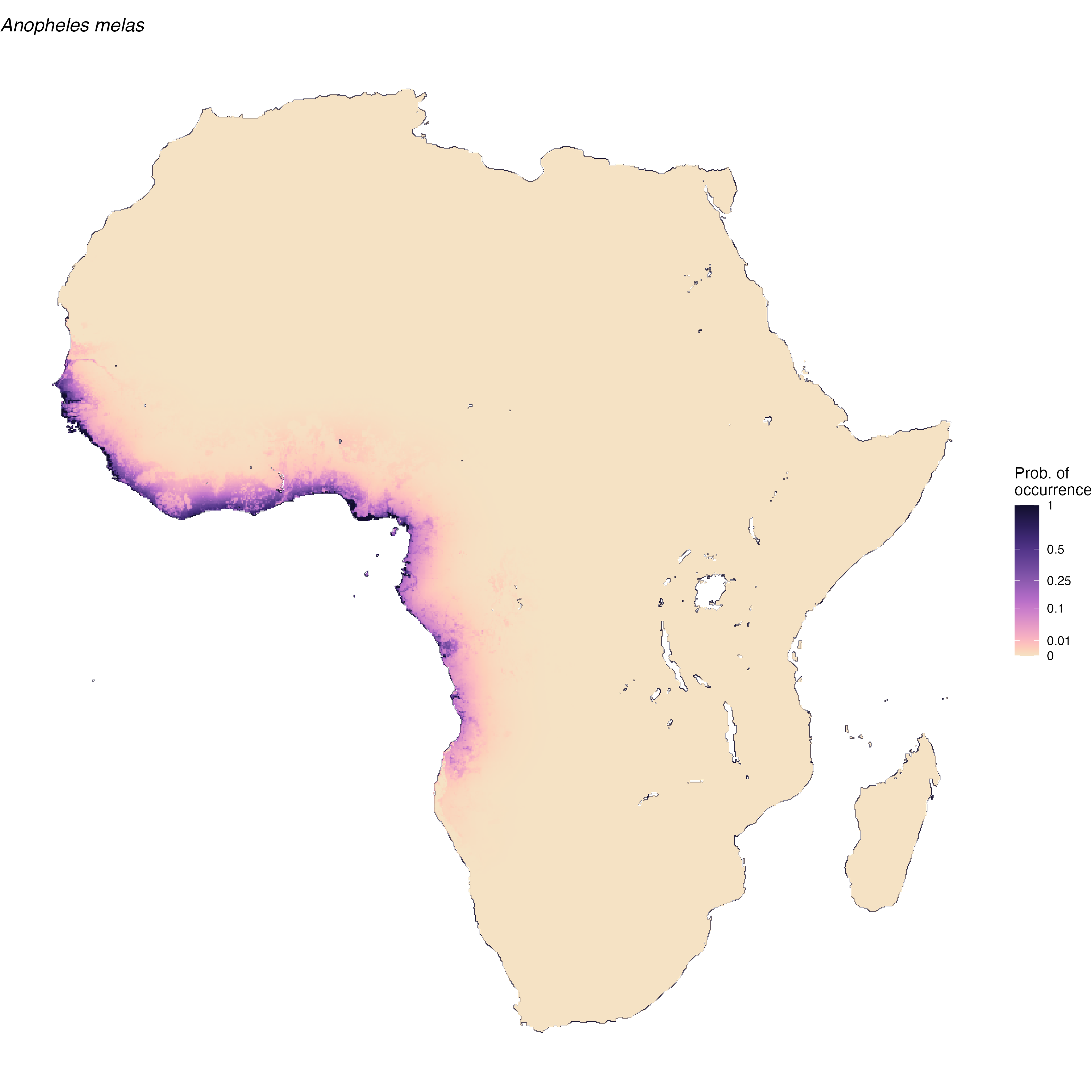

Figure S29: Predicted probability of occurrence of Anopheles melas (posterior mean of probability of one or more individuals present for indoor human landing catch). Shading on square-root scale.

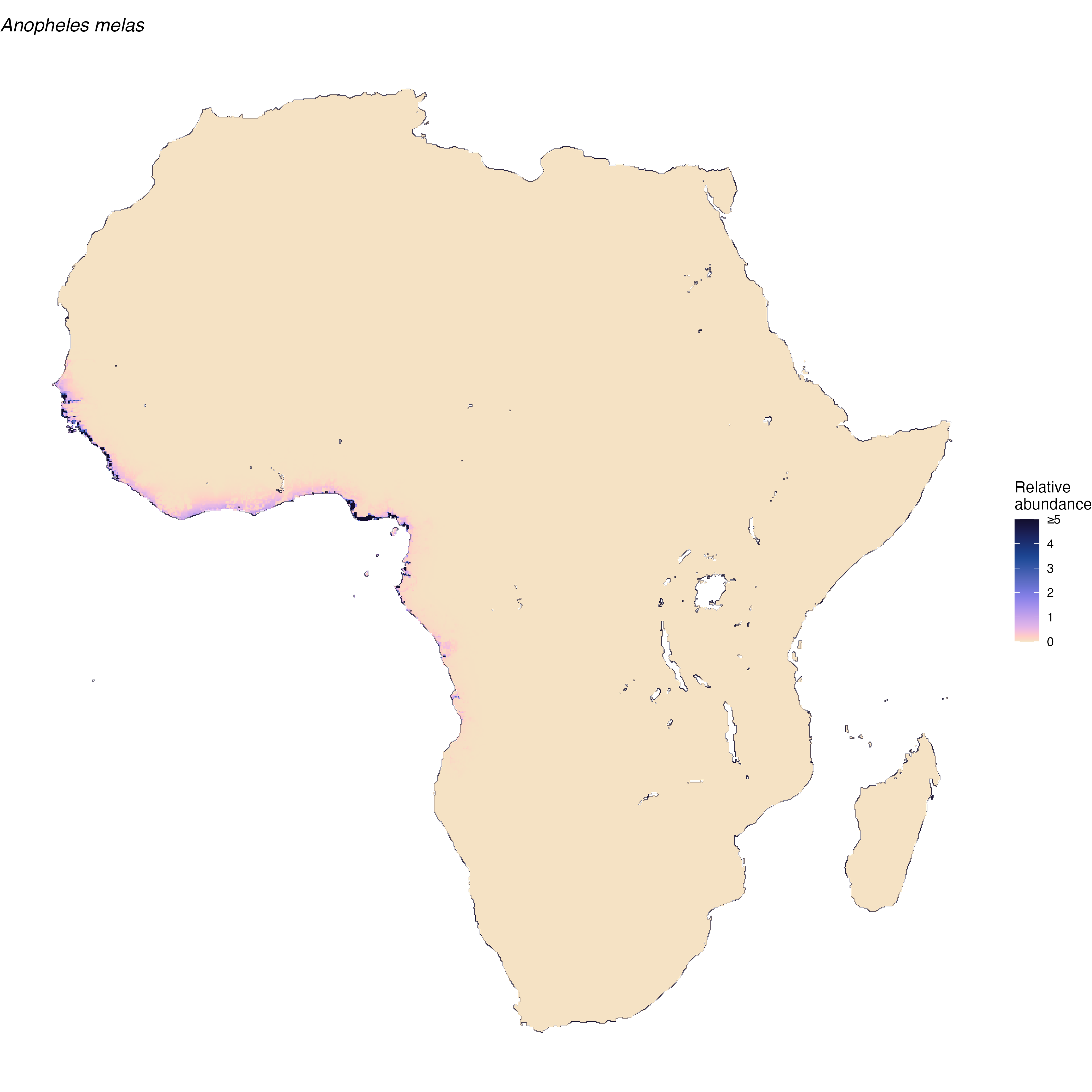

Figure S30: Predicted relative abundance of Anopheles melas (posterior median of λ for indoor human landing catch).

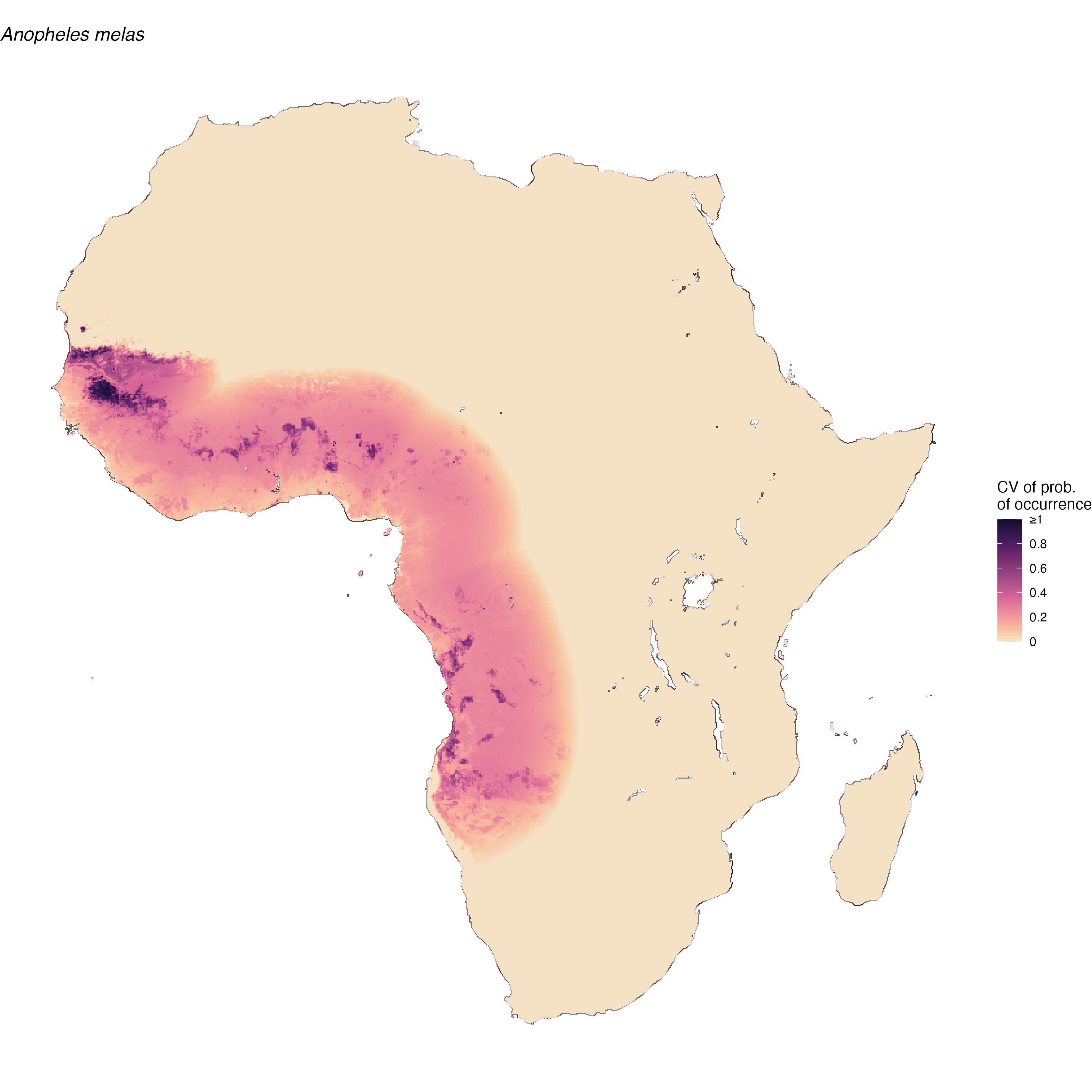

Figure S31: Coefficient of variation (posterior standard deviation divided by posterior mean) of the predicted probability of occurrence of Anopheles melas.

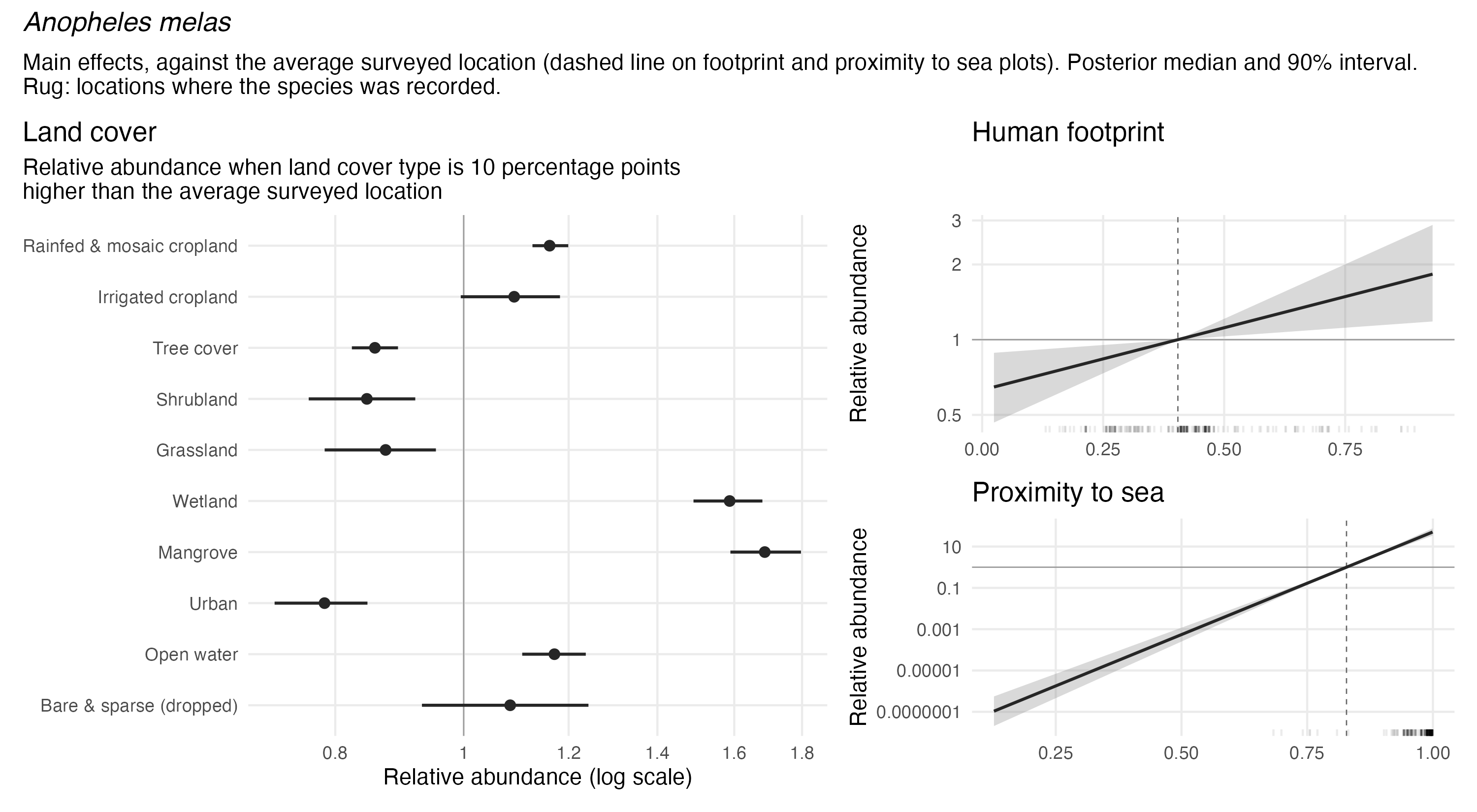

Figure S32: Main effects of land cover, human footprint and proximity to sea on the relative abundance of Anopheles melas, against the average surveyed location (posterior median and 90% credible interval; log scale). Left: relative abundance when each land cover type is 10 percentage points higher than at the average surveyed location. Right: relative abundance across the range of human footprint (top) and proximity to sea (bottom); the dashed line marks the average surveyed location. Rug: locations where the species was recorded.

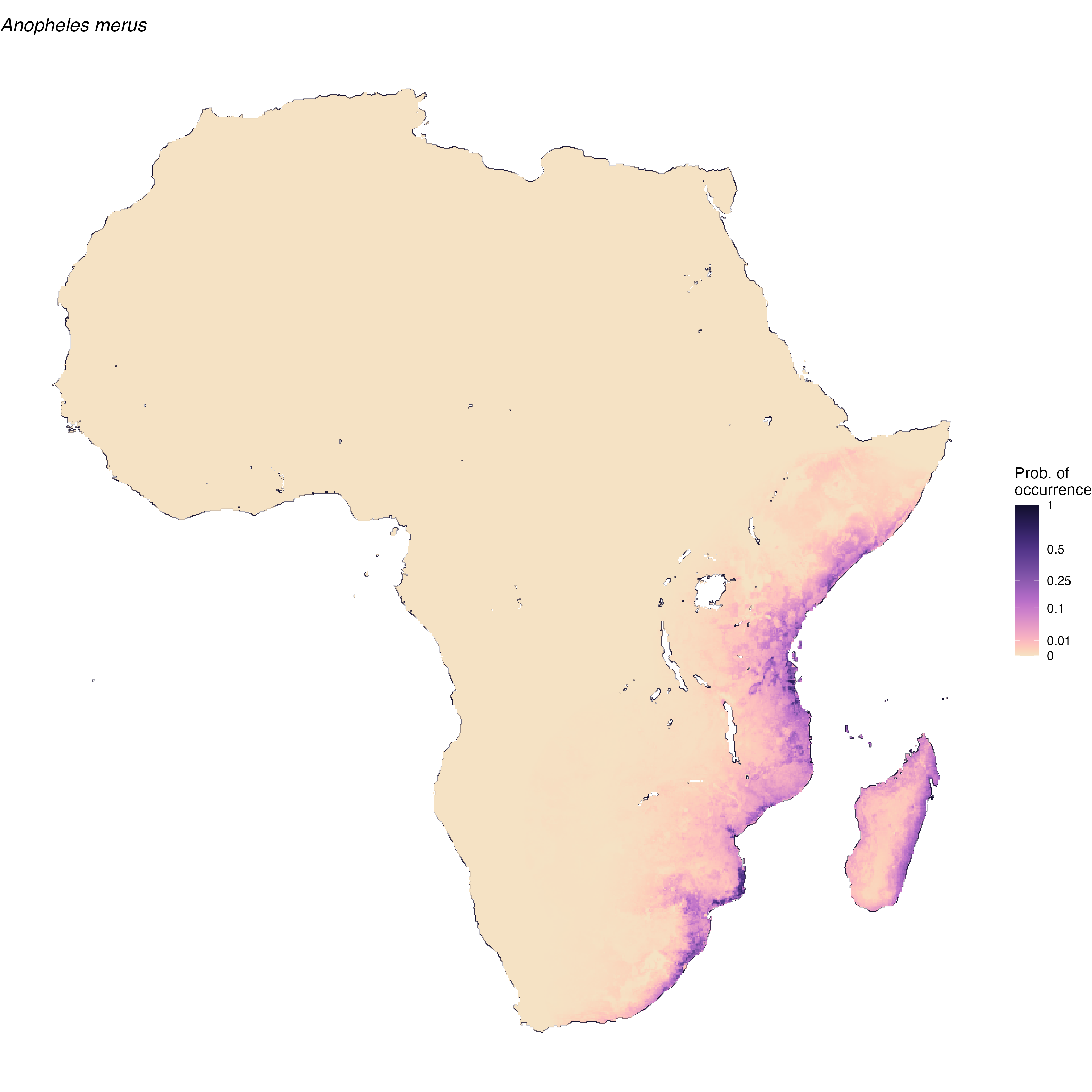

Figure S33: Predicted probability of occurrence of Anopheles merus (posterior mean of probability of one or more individuals present for indoor human landing catch). Shading on square-root scale.

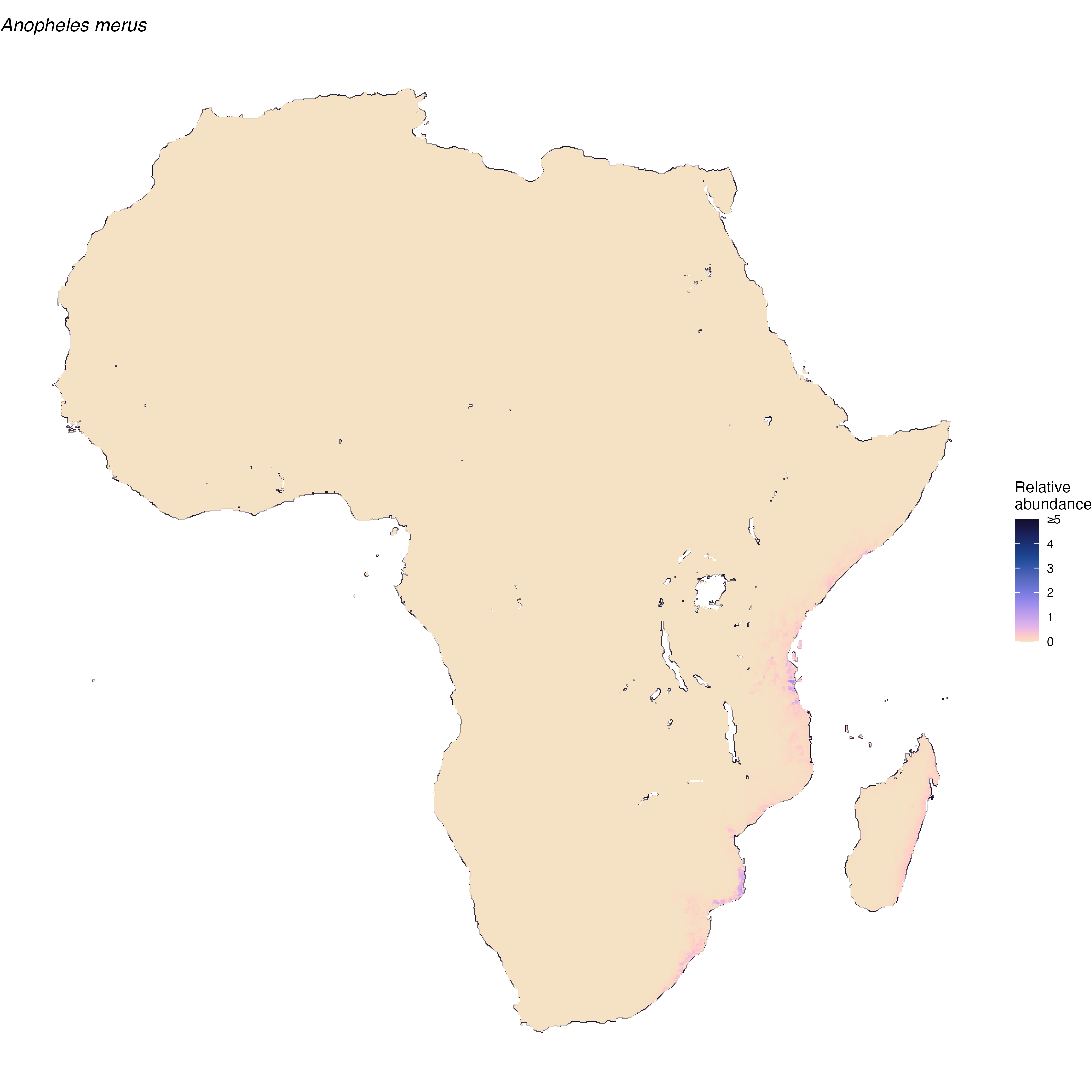

Figure S34: Predicted relative abundance of Anopheles merus (posterior median of λ for indoor human landing catch).

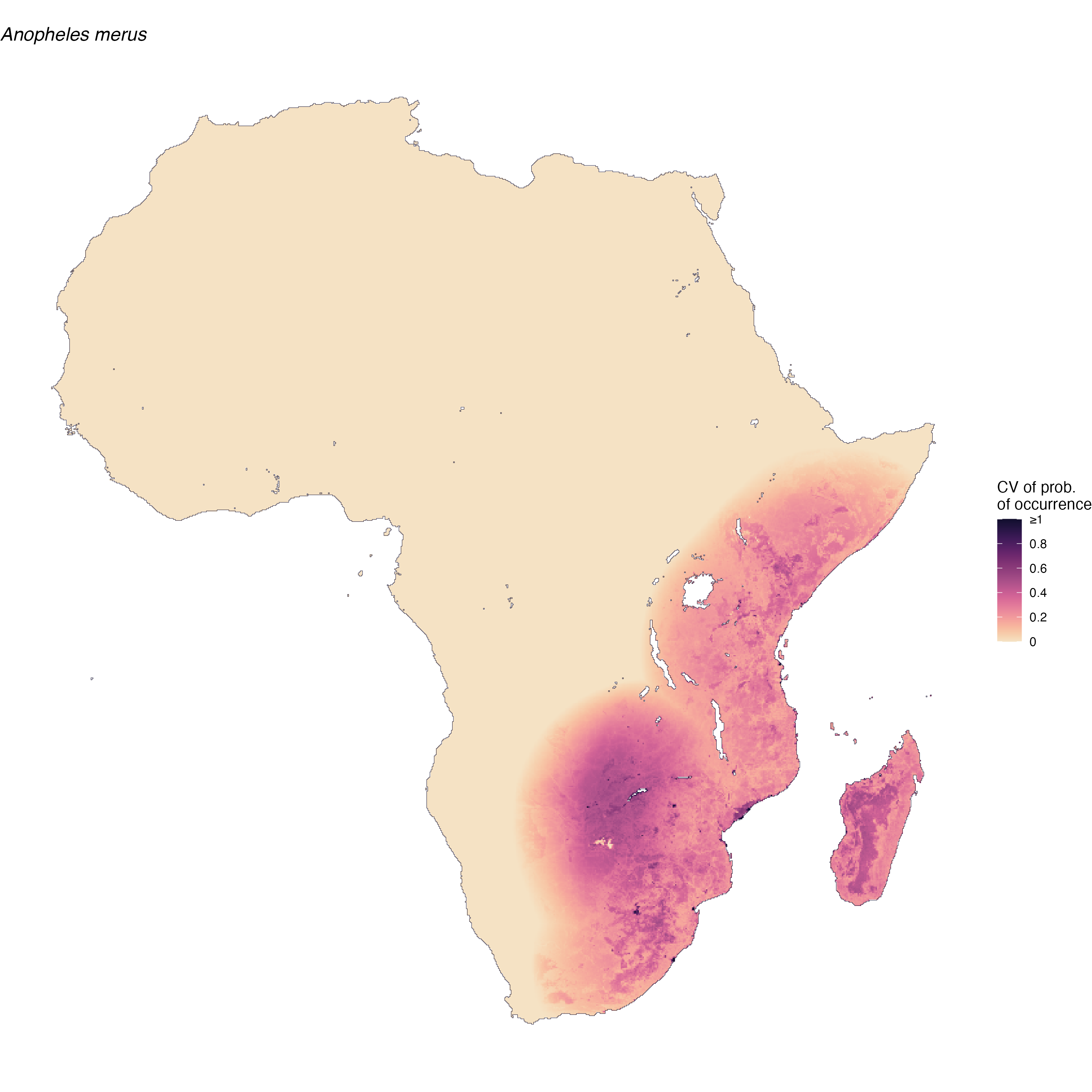

Figure S35: Coefficient of variation (posterior standard deviation divided by posterior mean) of the predicted probability of occurrence of Anopheles merus.

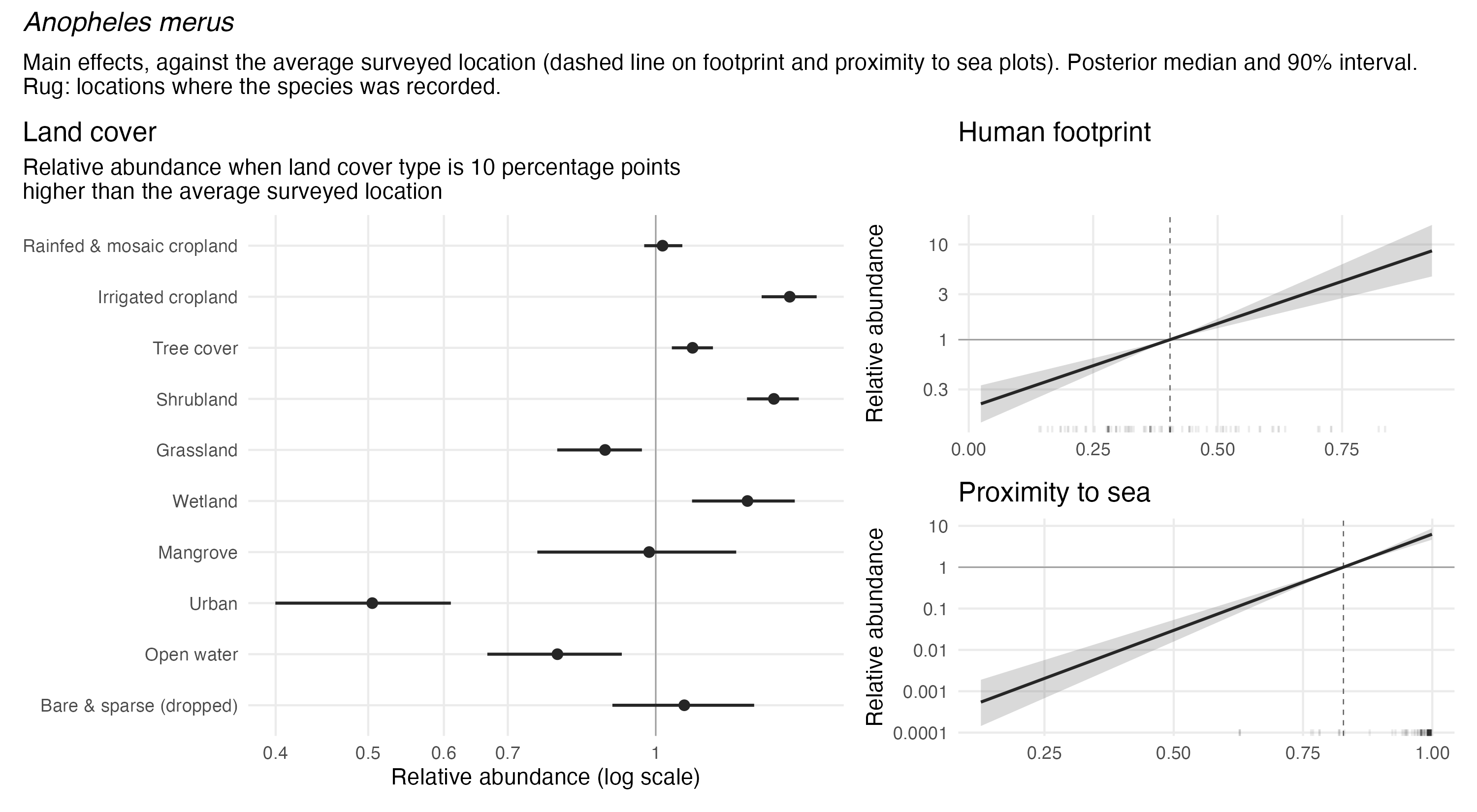

Figure S36: Main effects of land cover, human footprint and proximity to sea on the relative abundance of Anopheles merus, against the average surveyed location (posterior median and 90% credible interval; log scale). Left: relative abundance when each land cover type is 10 percentage points higher than at the average surveyed location. Right: relative abundance across the range of human footprint (top) and proximity to sea (bottom); the dashed line marks the average surveyed location. Rug: locations where the species was recorded.

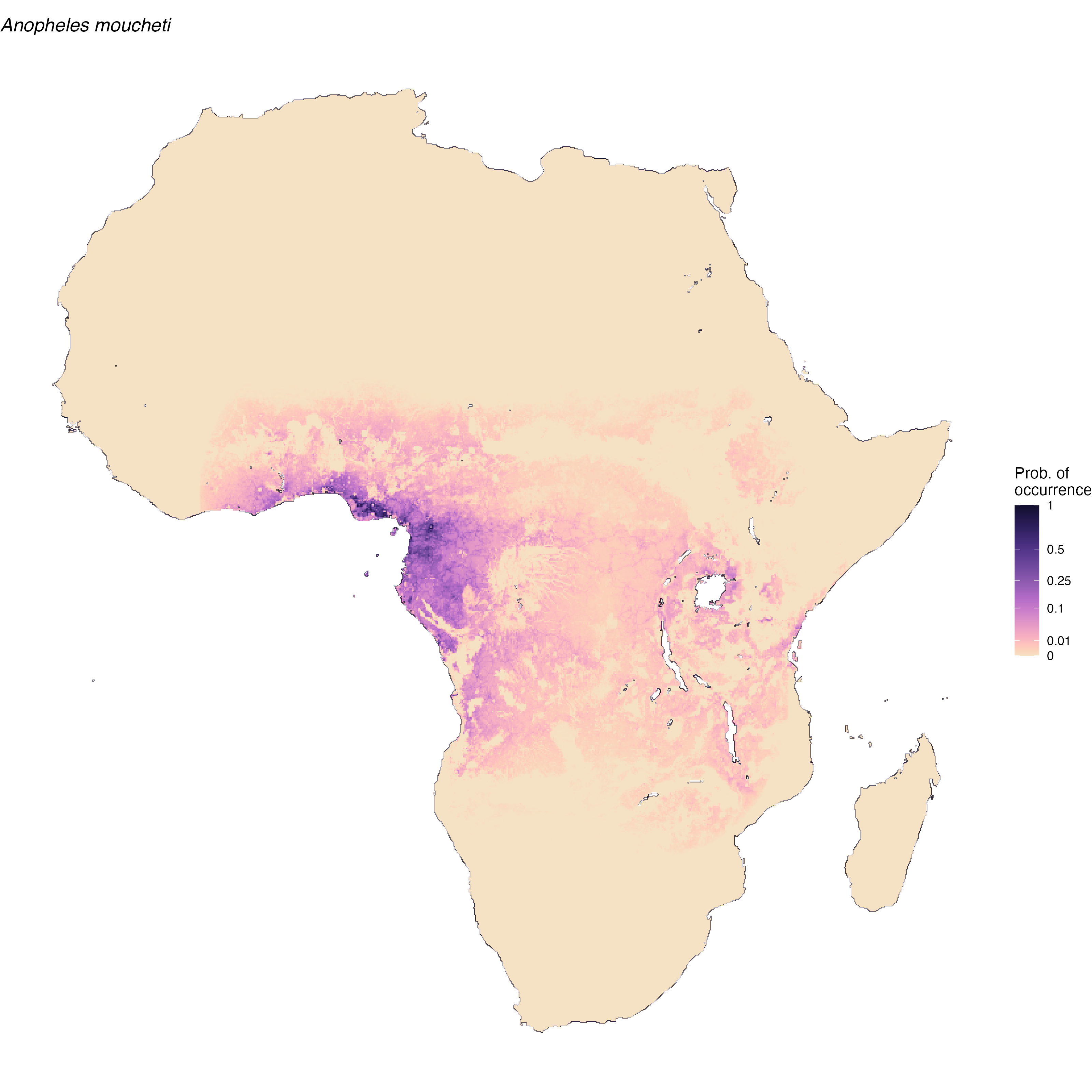

Figure S37: Predicted probability of occurrence of Anopheles moucheti (posterior mean of probability of one or more individuals present for indoor human landing catch). Shading on square-root scale.

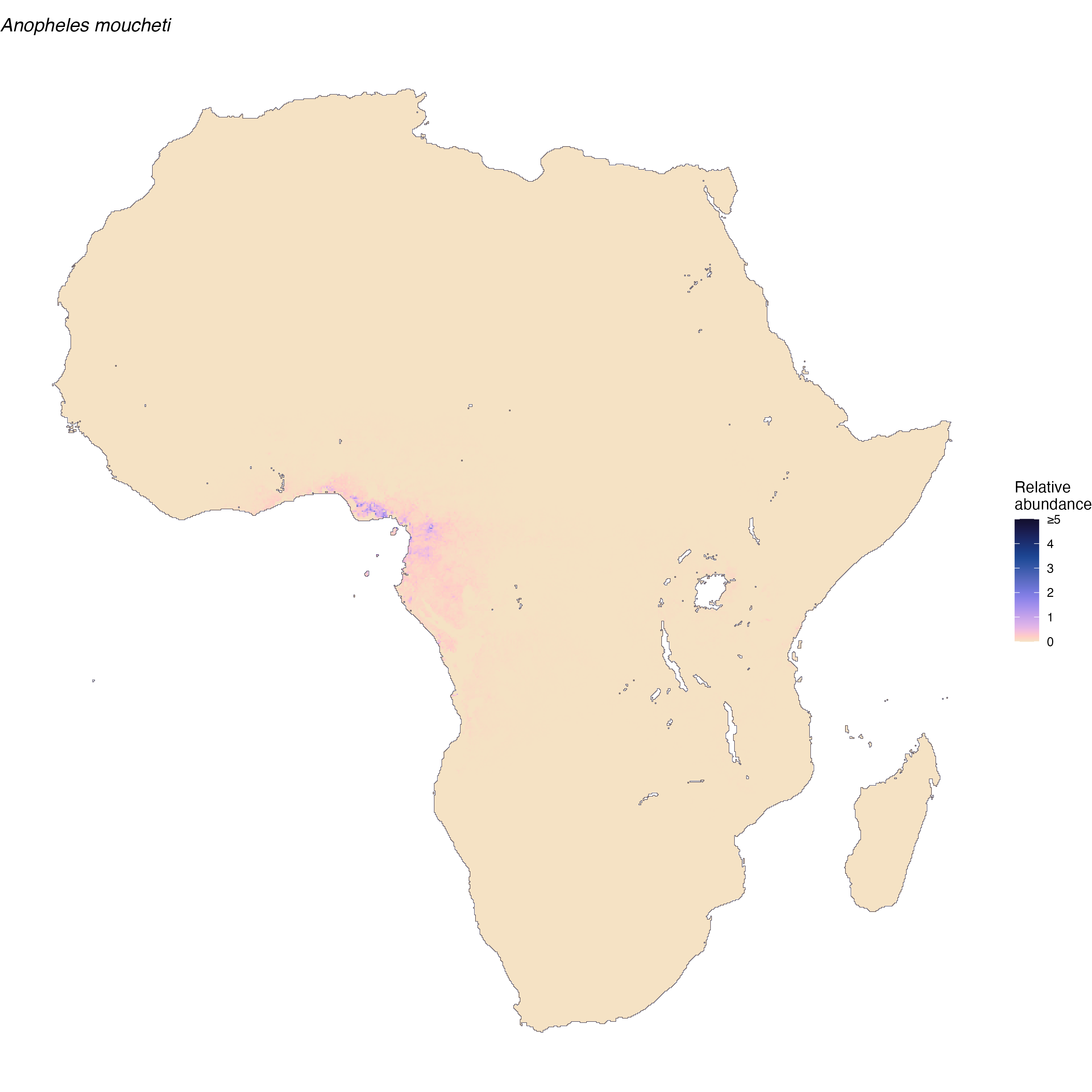

Figure S38: Predicted relative abundance of Anopheles moucheti (posterior median of λ for indoor human landing catch).

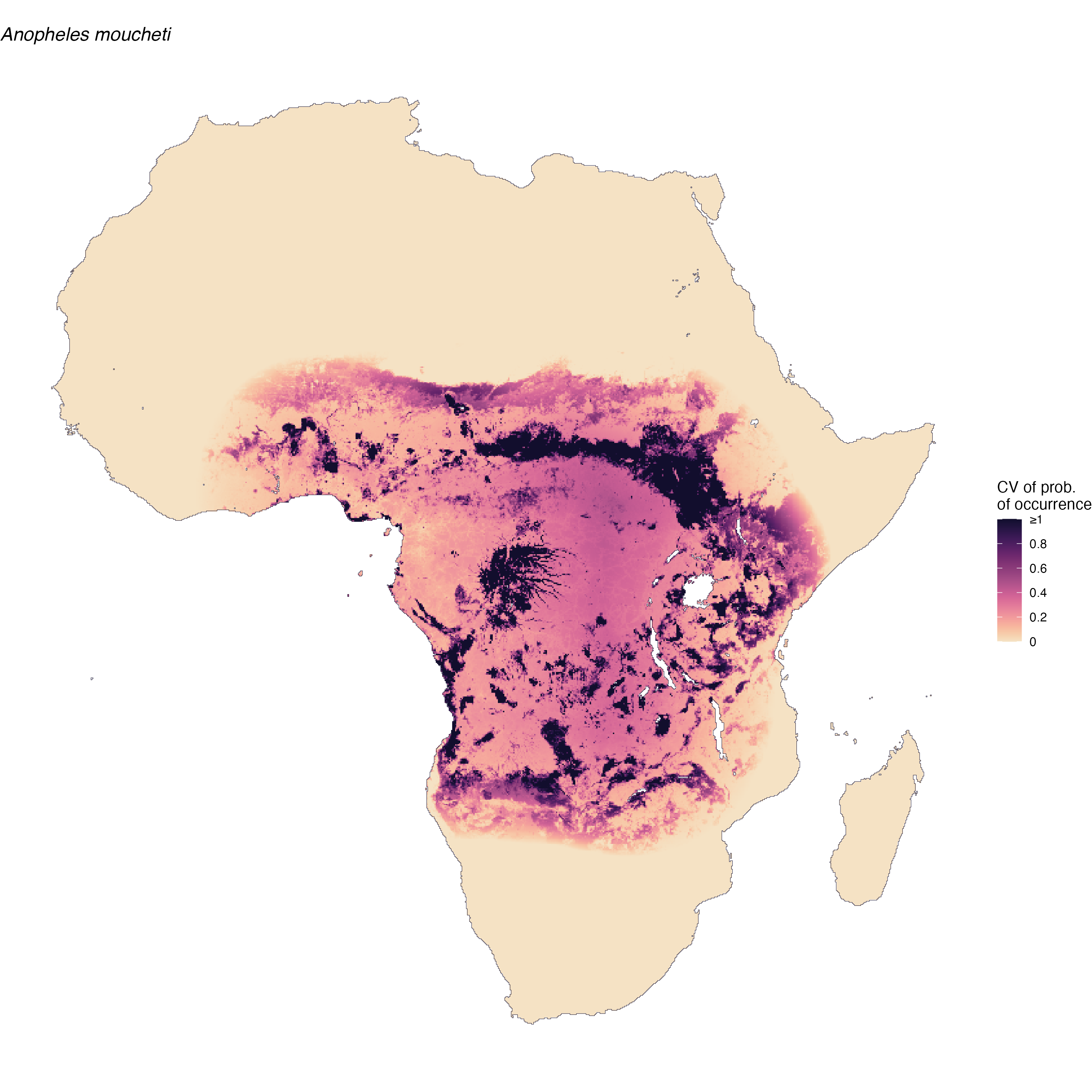

Figure S39: Coefficient of variation (posterior standard deviation divided by posterior mean) of the predicted probability of occurrence of Anopheles moucheti.

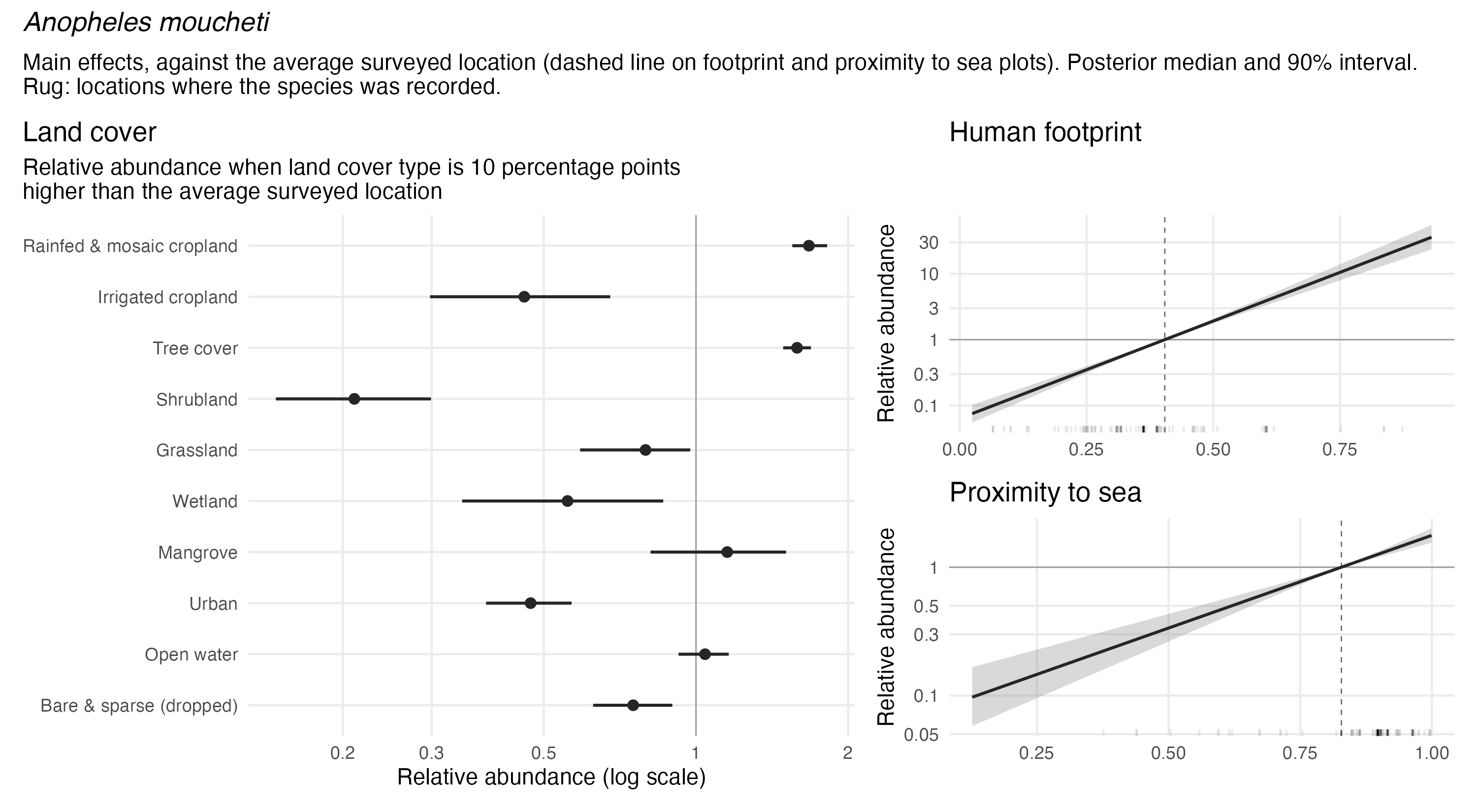

Figure S40: Main effects of land cover, human footprint and proximity to sea on the relative abundance of Anopheles moucheti, against the average surveyed location (posterior median and 90% credible interval; log scale). Left: relative abundance when each land cover type is 10 percentage points higher than at the average surveyed location. Right: relative abundance across the range of human footprint (top) and proximity to sea (bottom); the dashed line marks the average surveyed location. Rug: locations where the species was recorded.

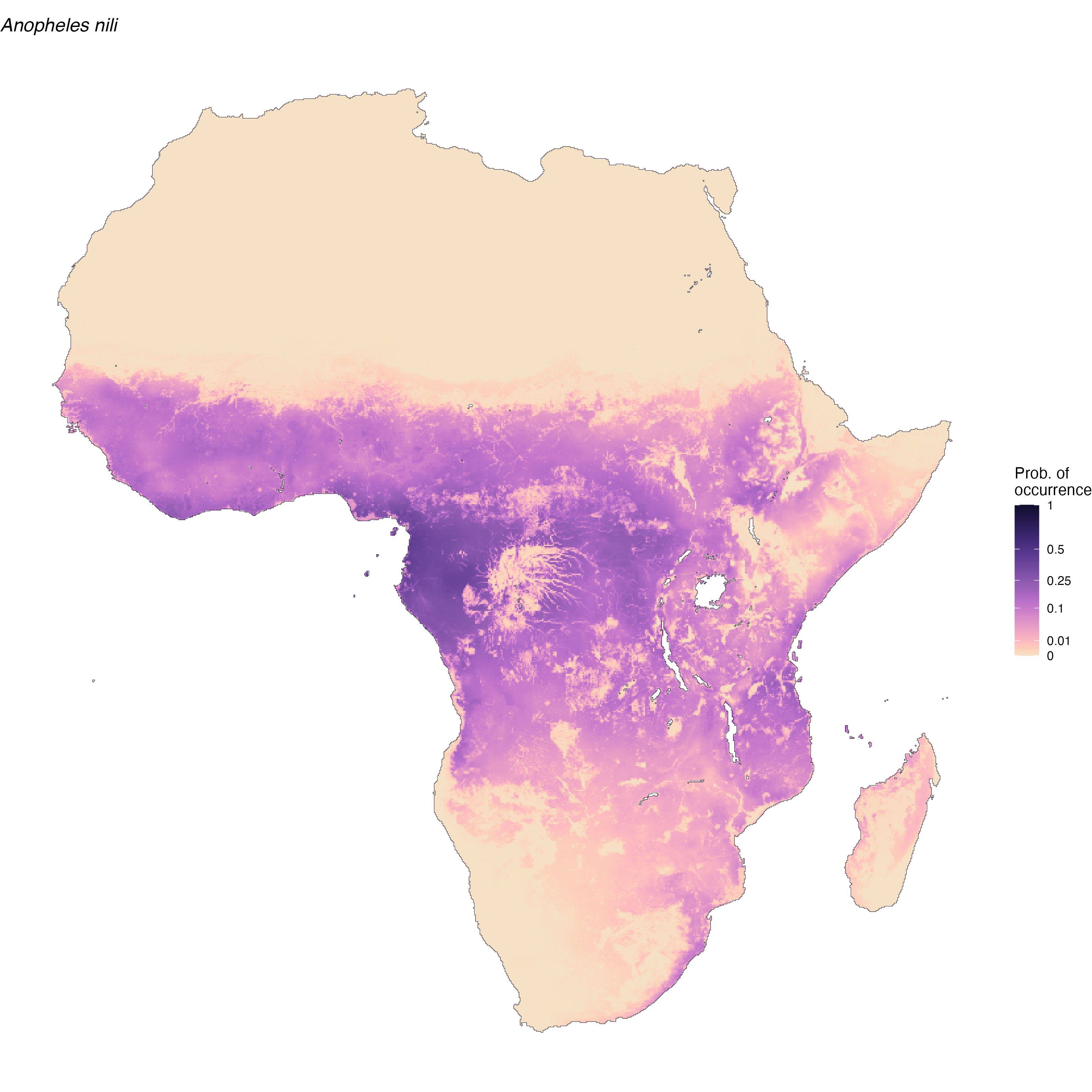

Figure S41: Predicted probability of occurrence of Anopheles nili (posterior mean of probability of one or more individuals present for indoor human landing catch). Shading on square-root scale.

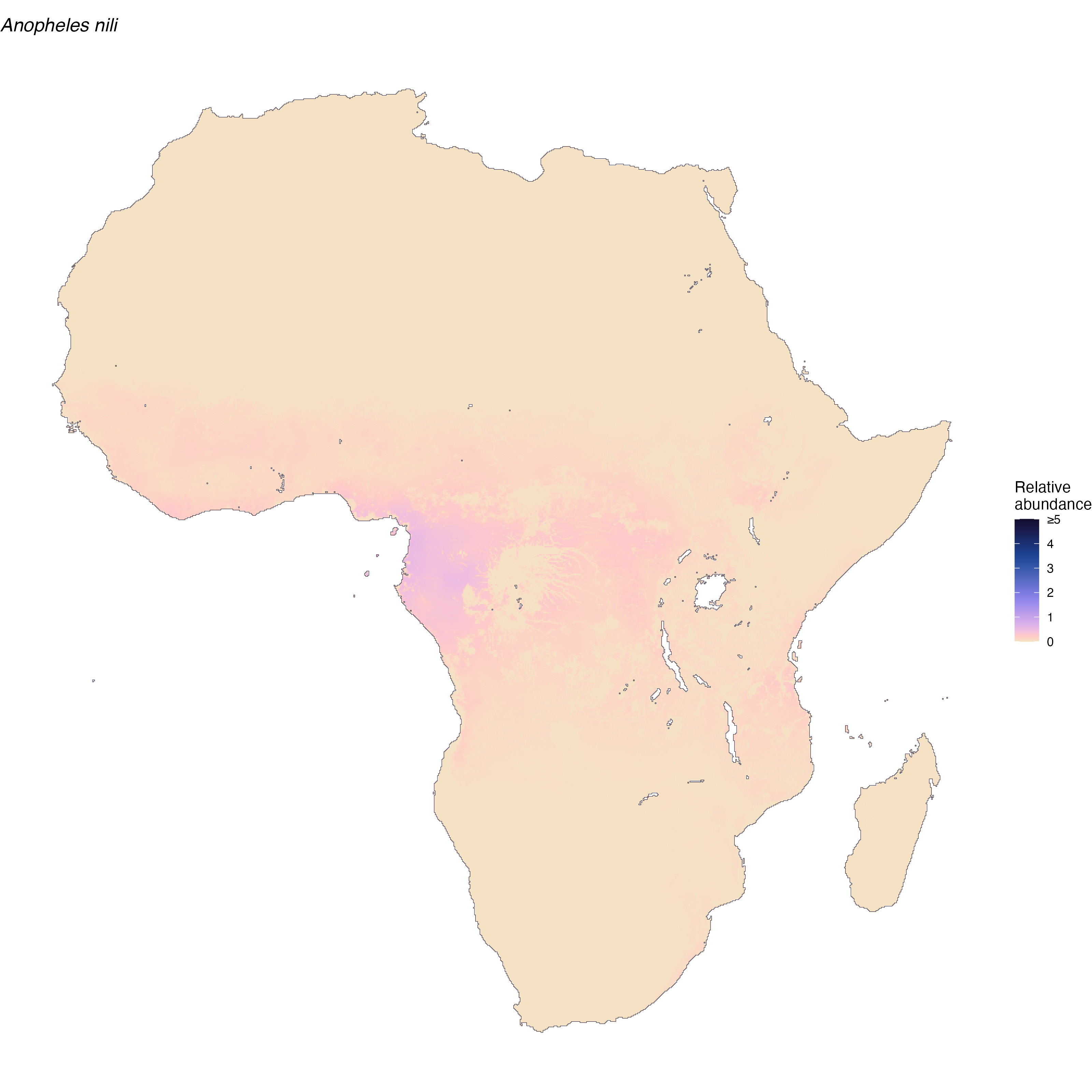

Figure S42: Predicted relative abundance of Anopheles nili (posterior median of λ for indoor human landing catch).

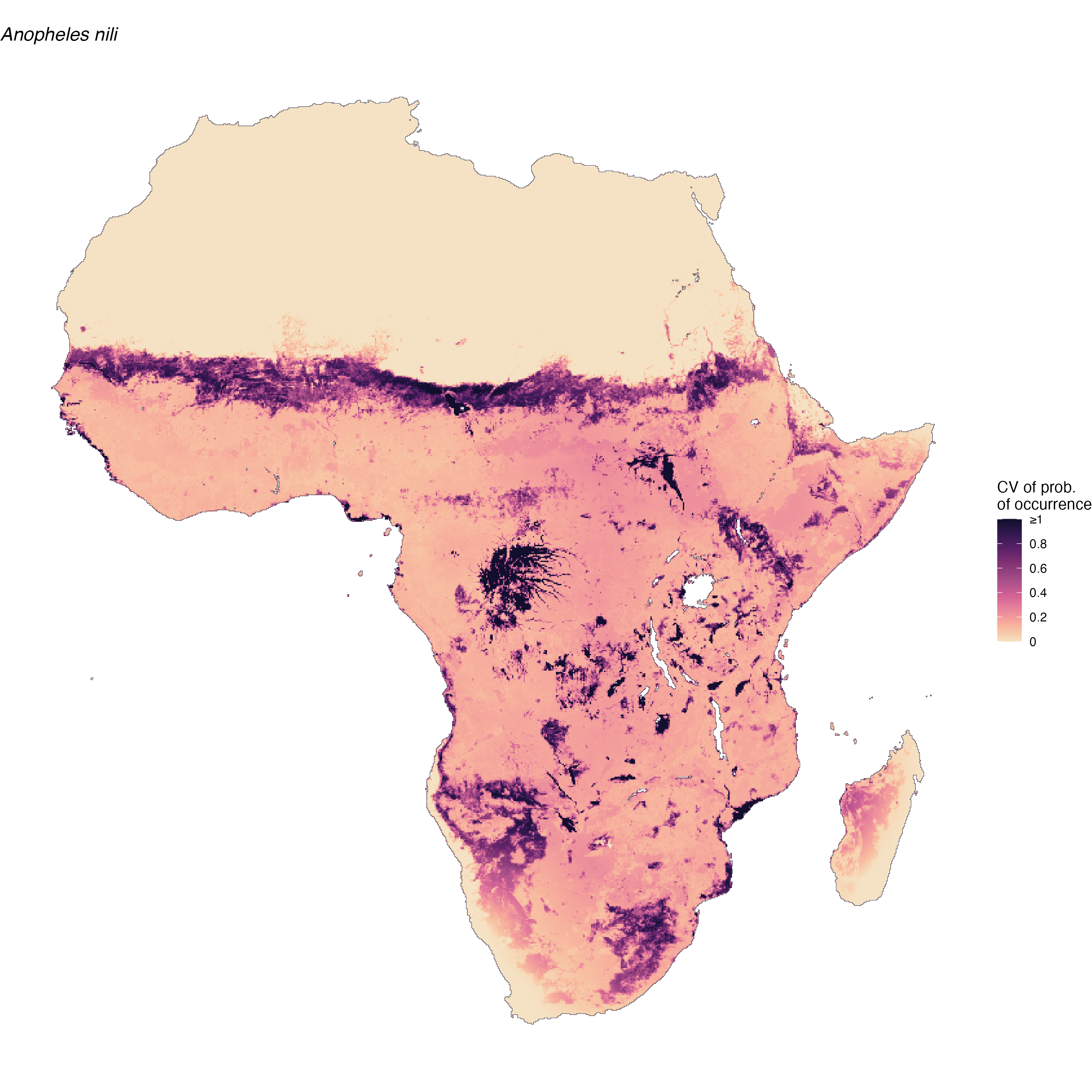

Figure S43: Coefficient of variation (posterior standard deviation divided by posterior mean) of the predicted probability of occurrence of Anopheles nili.

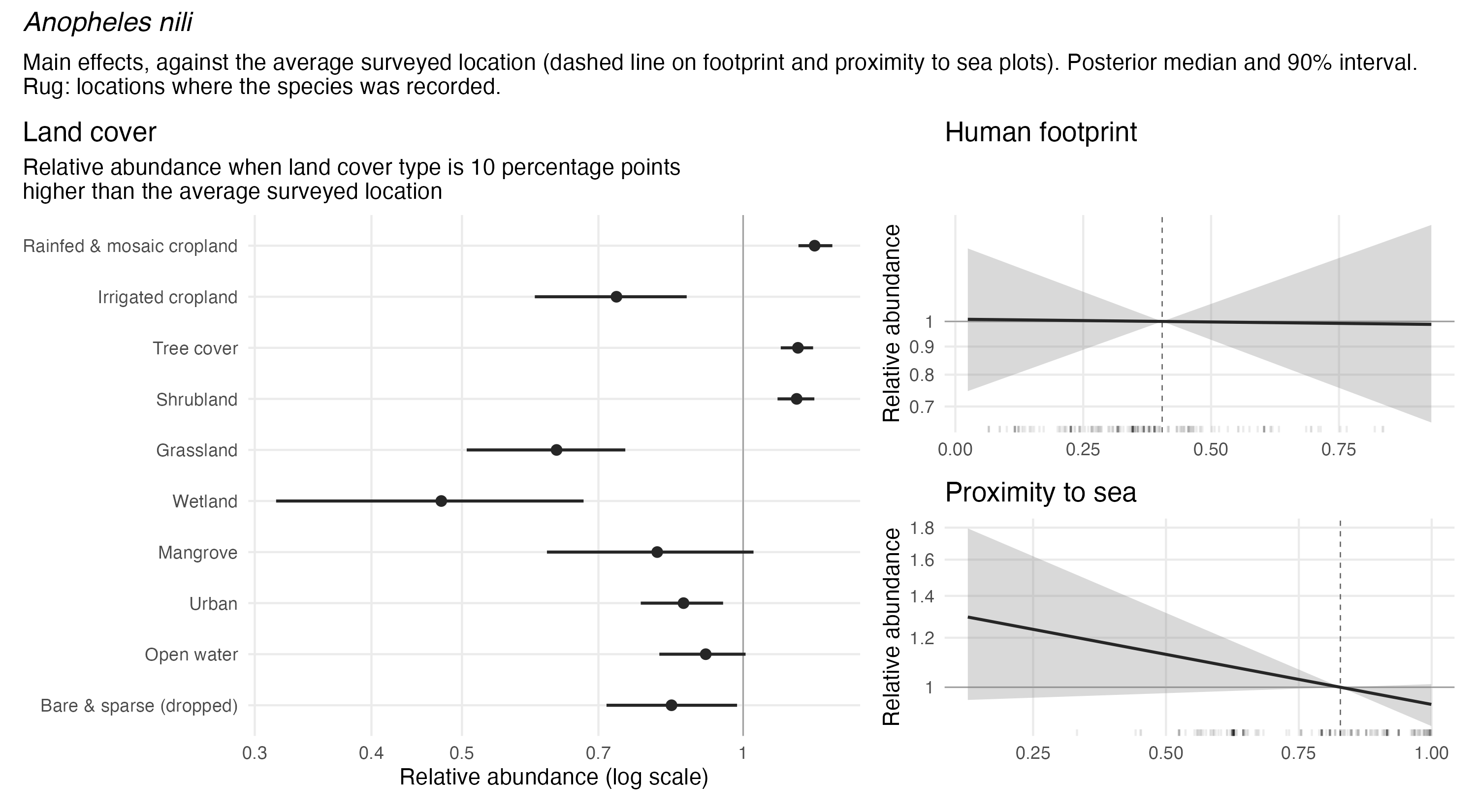

Figure S44: Main effects of land cover, human footprint and proximity to sea on the relative abundance of Anopheles nili, against the average surveyed location (posterior median and 90% credible interval; log scale). Left: relative abundance when each land cover type is 10 percentage points higher than at the average surveyed location. Right: relative abundance across the range of human footprint (top) and proximity to sea (bottom); the dashed line marks the average surveyed location. Rug: locations where the species was recorded.

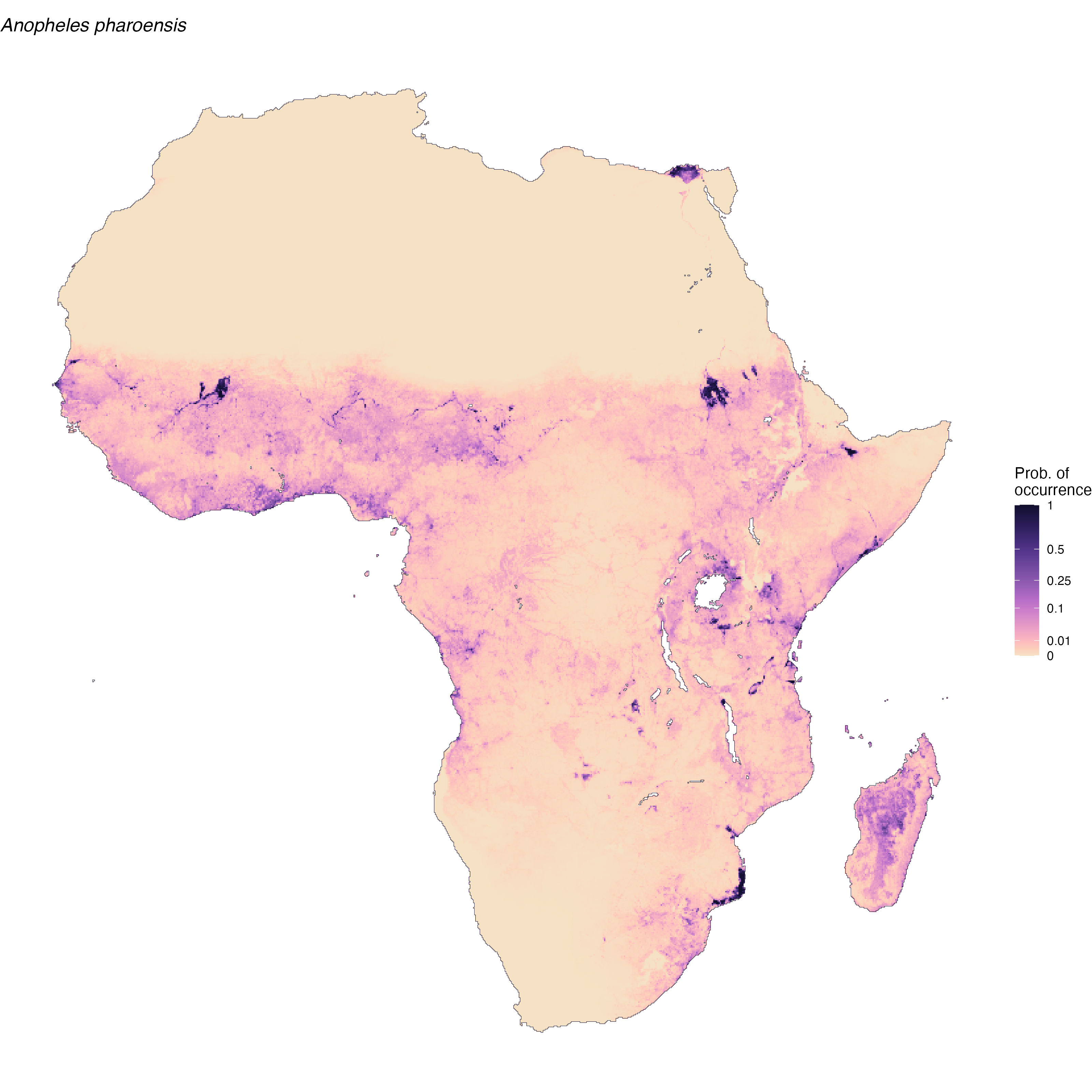

Figure S45: Predicted probability of occurrence of Anopheles pharoensis (posterior mean of probability of one or more individuals present for indoor human landing catch). Shading on square-root scale.

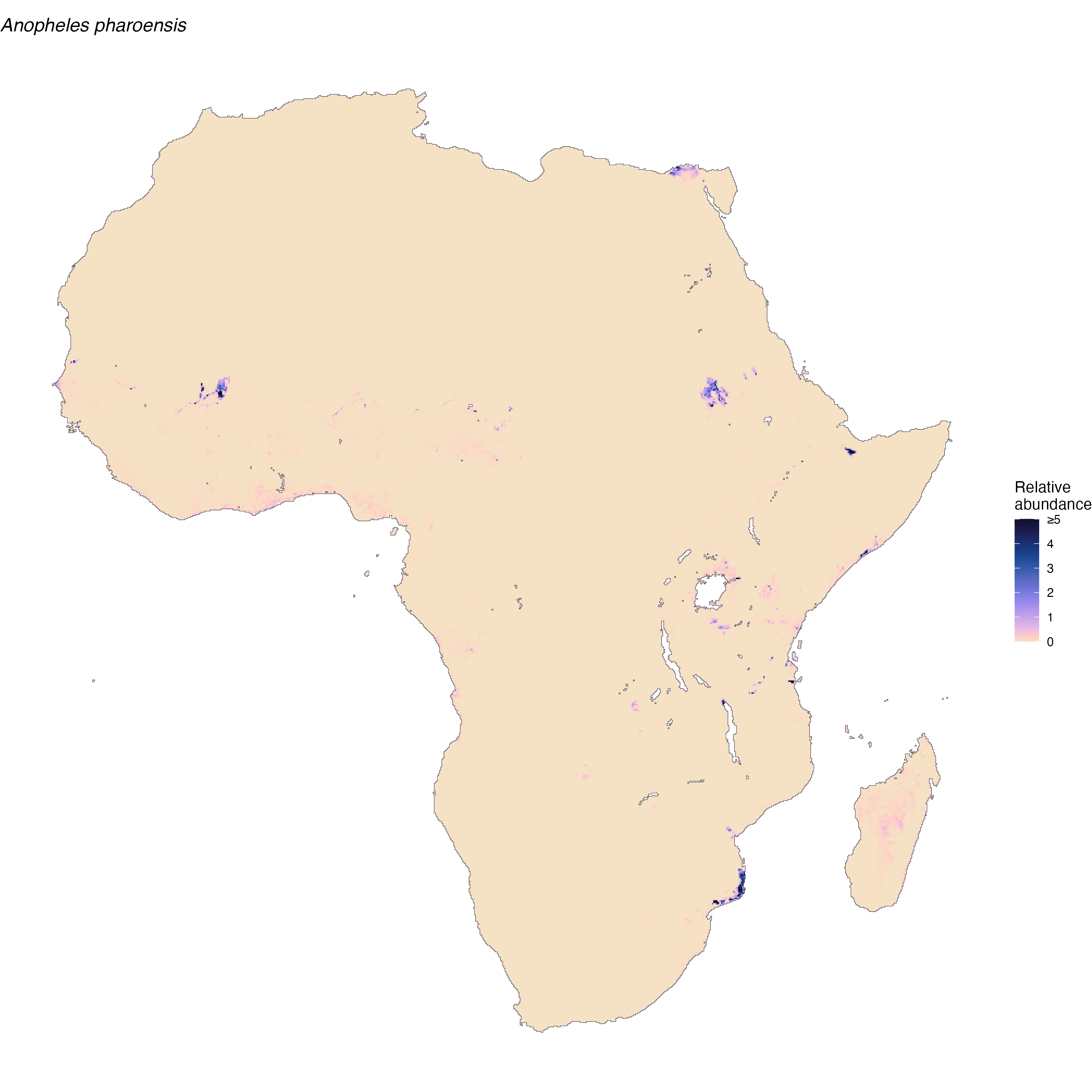

Figure S46: Predicted relative abundance of Anopheles pharoensis (posterior median of λ for indoor human landing catch).

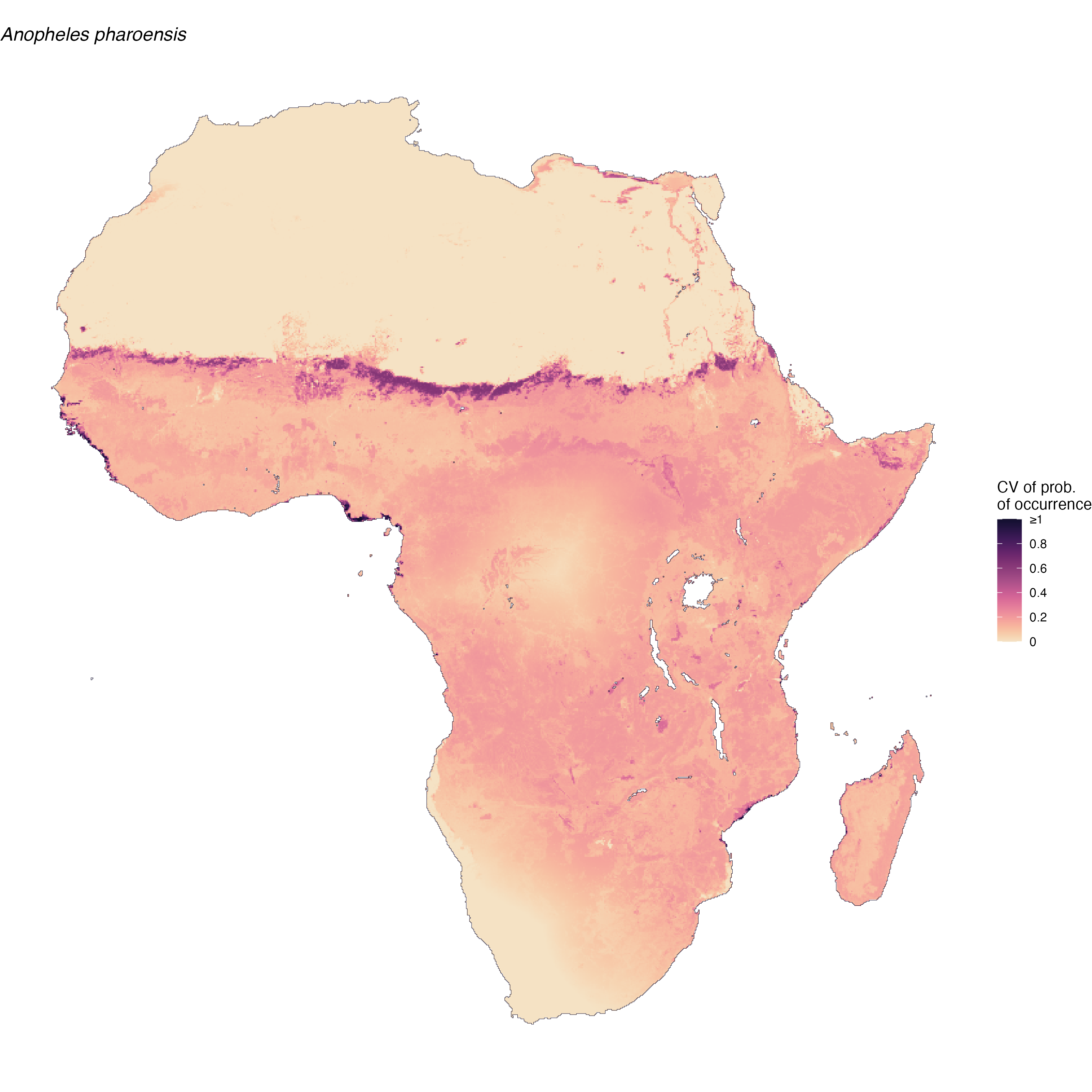

Figure S47: Coefficient of variation (posterior standard deviation divided by posterior mean) of the predicted probability of occurrence of Anopheles pharoensis.

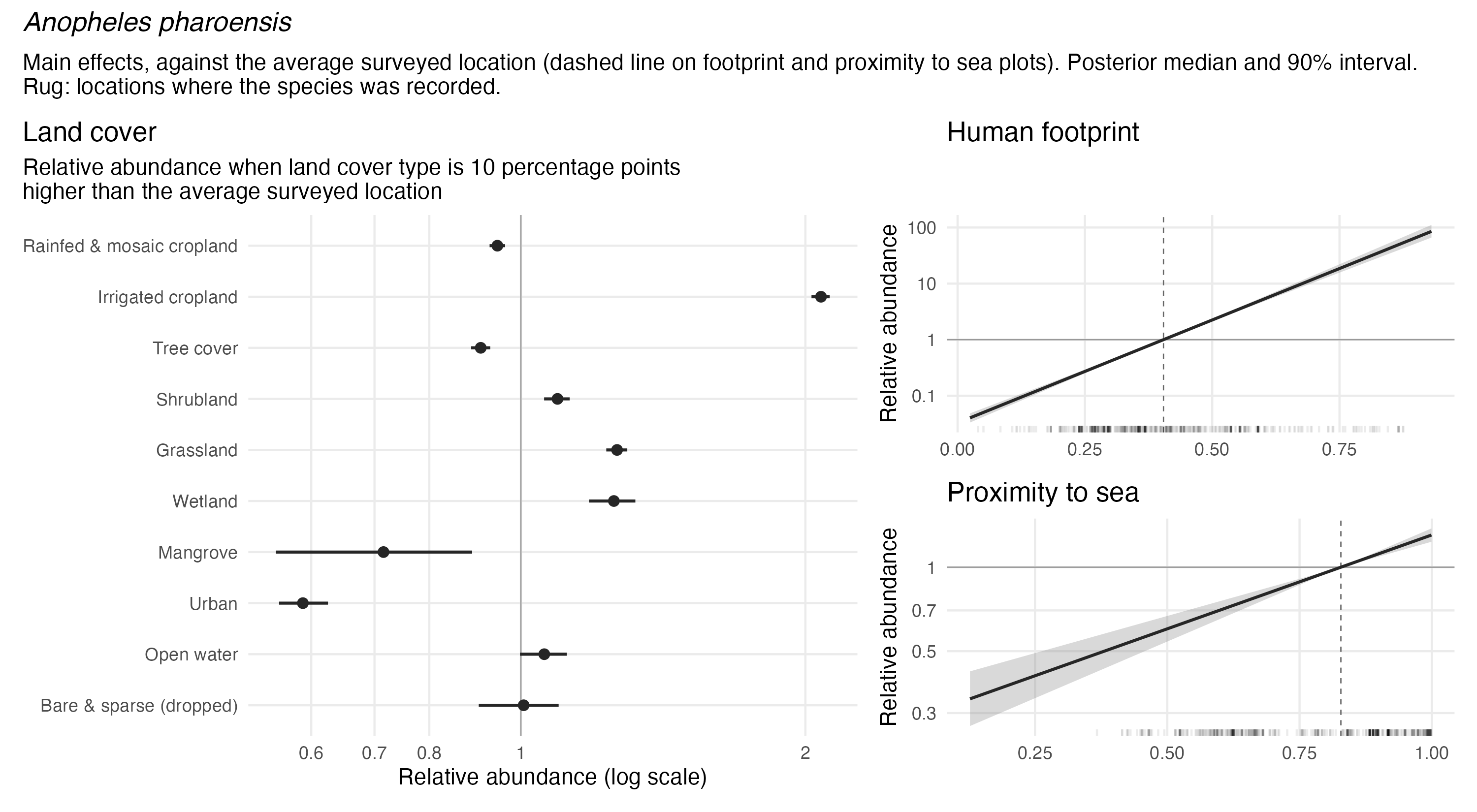

Figure S48: Main effects of land cover, human footprint and proximity to sea on the relative abundance of Anopheles pharoensis, against the average surveyed location (posterior median and 90% credible interval; log scale). Left: relative abundance when each land cover type is 10 percentage points higher than at the average surveyed location. Right: relative abundance across the range of human footprint (top) and proximity to sea (bottom); the dashed line marks the average surveyed location. Rug: locations where the species was recorded.

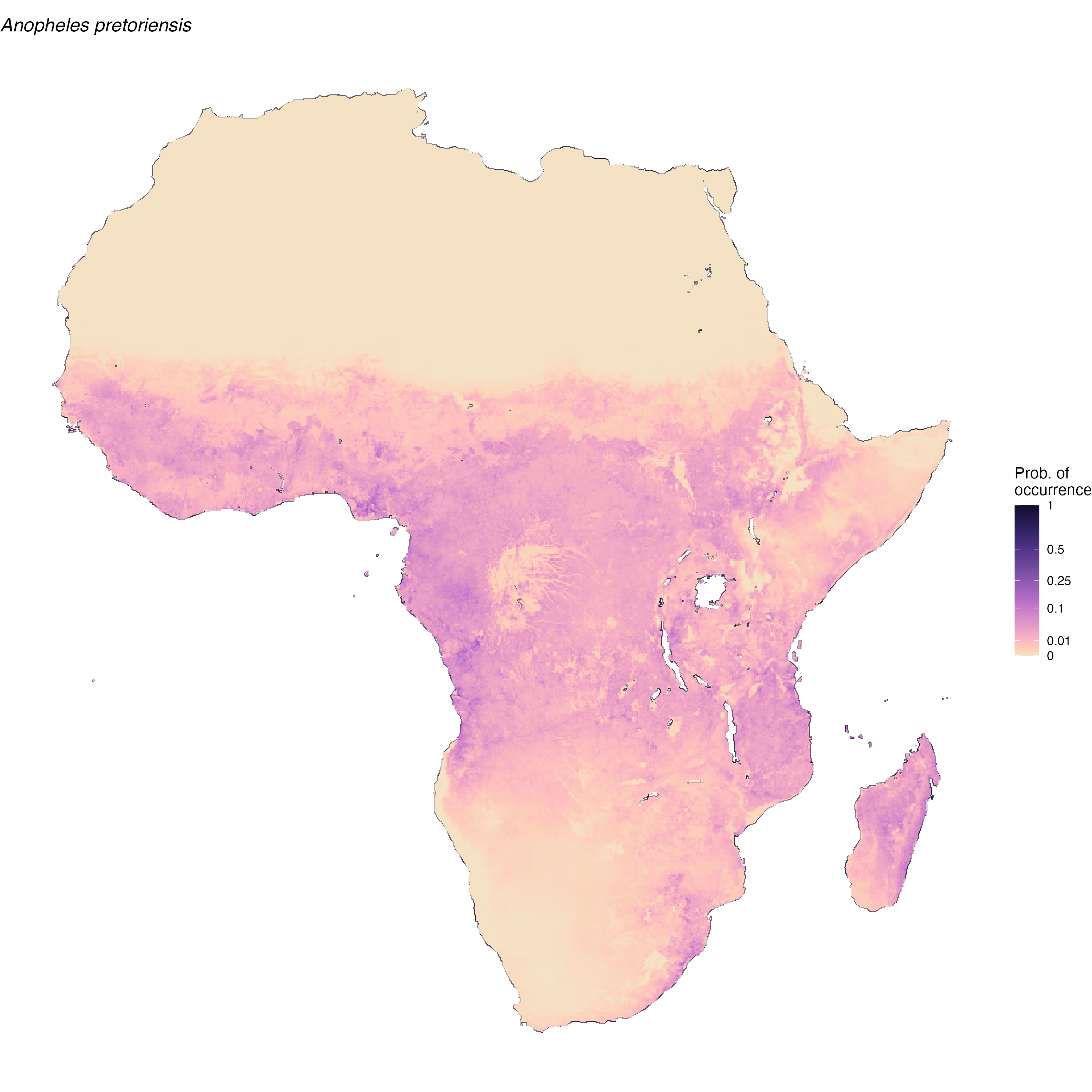

Figure S49: Predicted probability of occurrence of Anopheles pretoriensis (posterior mean of probability of one or more individuals present for indoor human landing catch). Shading on square-root scale.

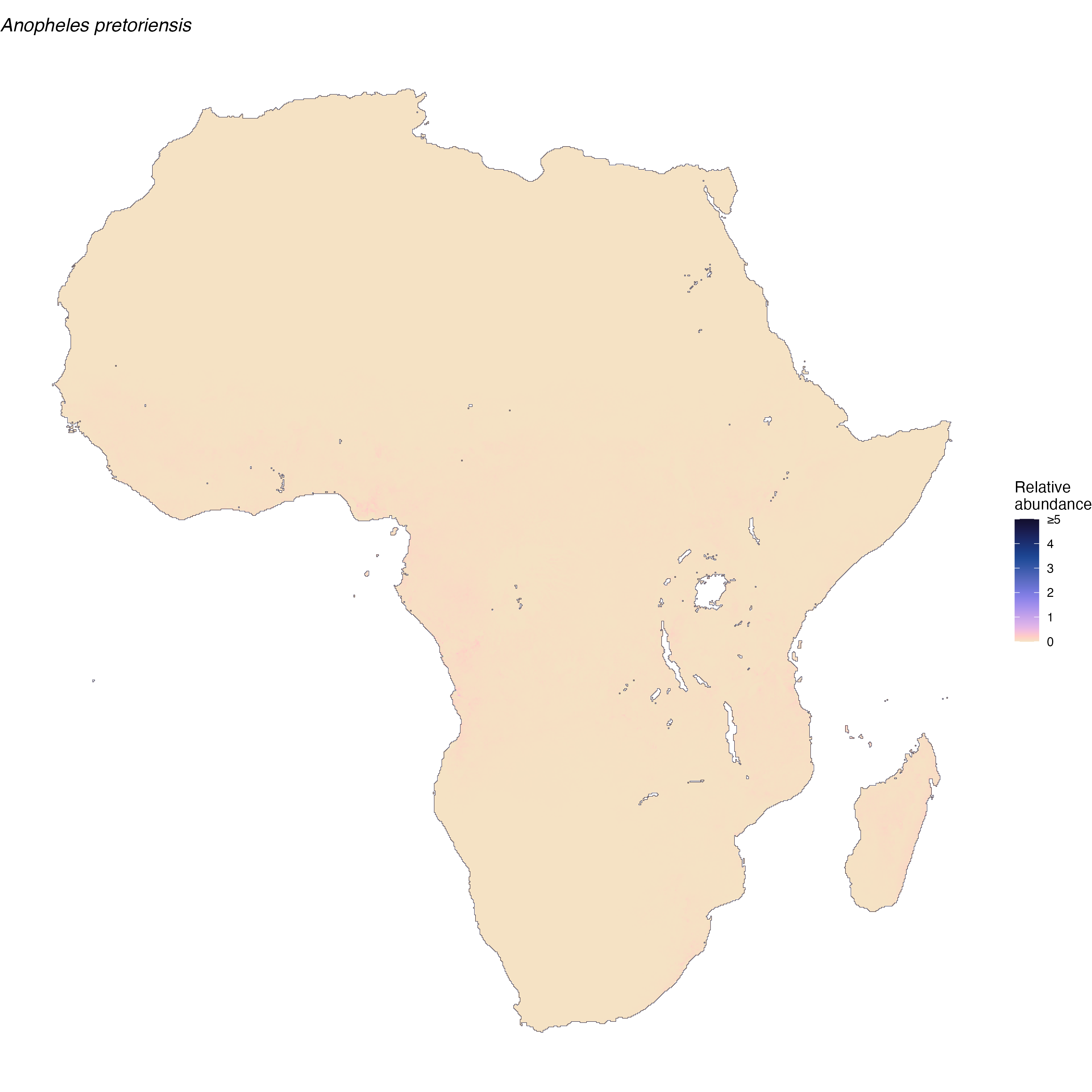

Figure S50: Predicted relative abundance of Anopheles pretoriensis (posterior median of λ for indoor human landing catch).

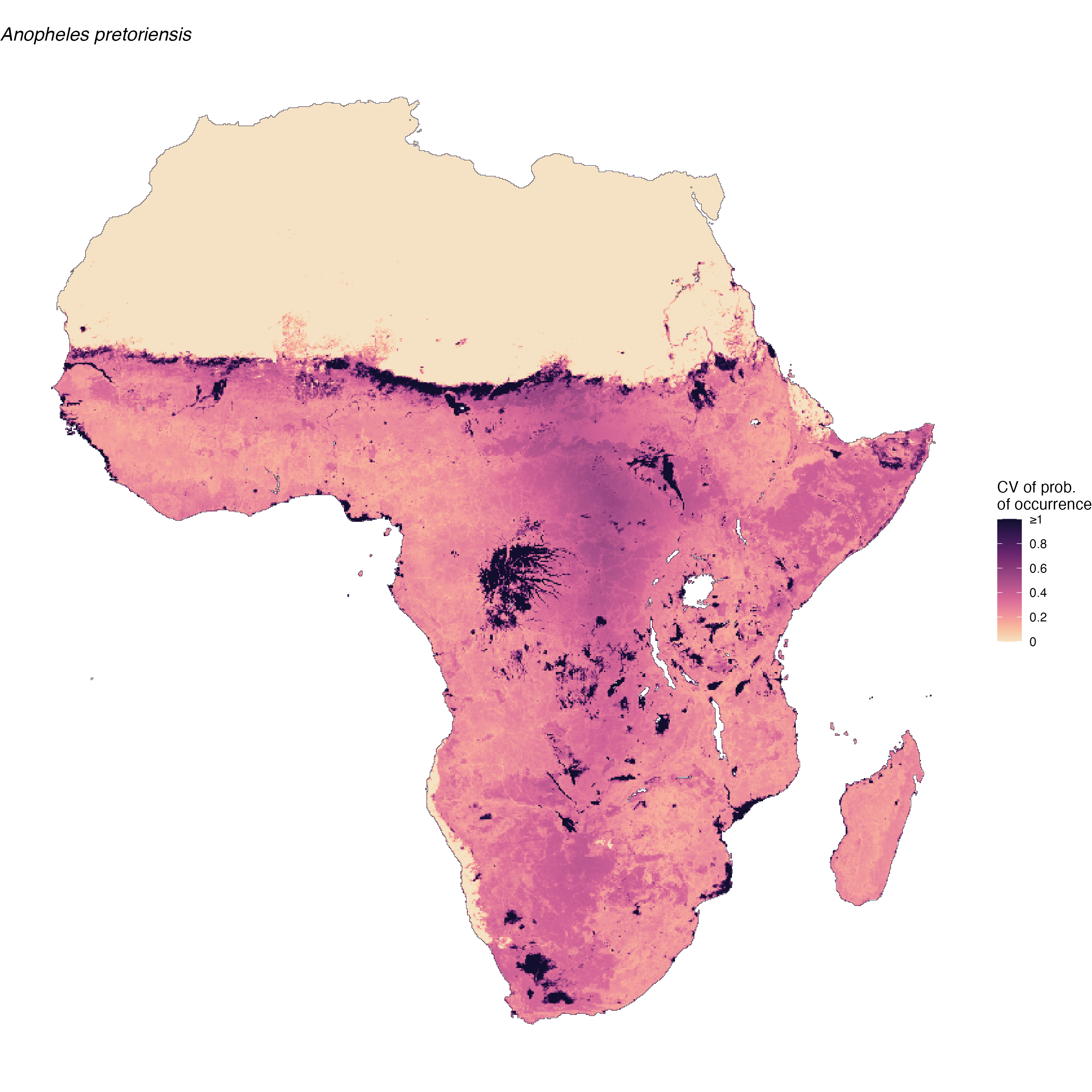

Figure S51: Coefficient of variation (posterior standard deviation divided by posterior mean) of the predicted probability of occurrence of Anopheles pretoriensis.

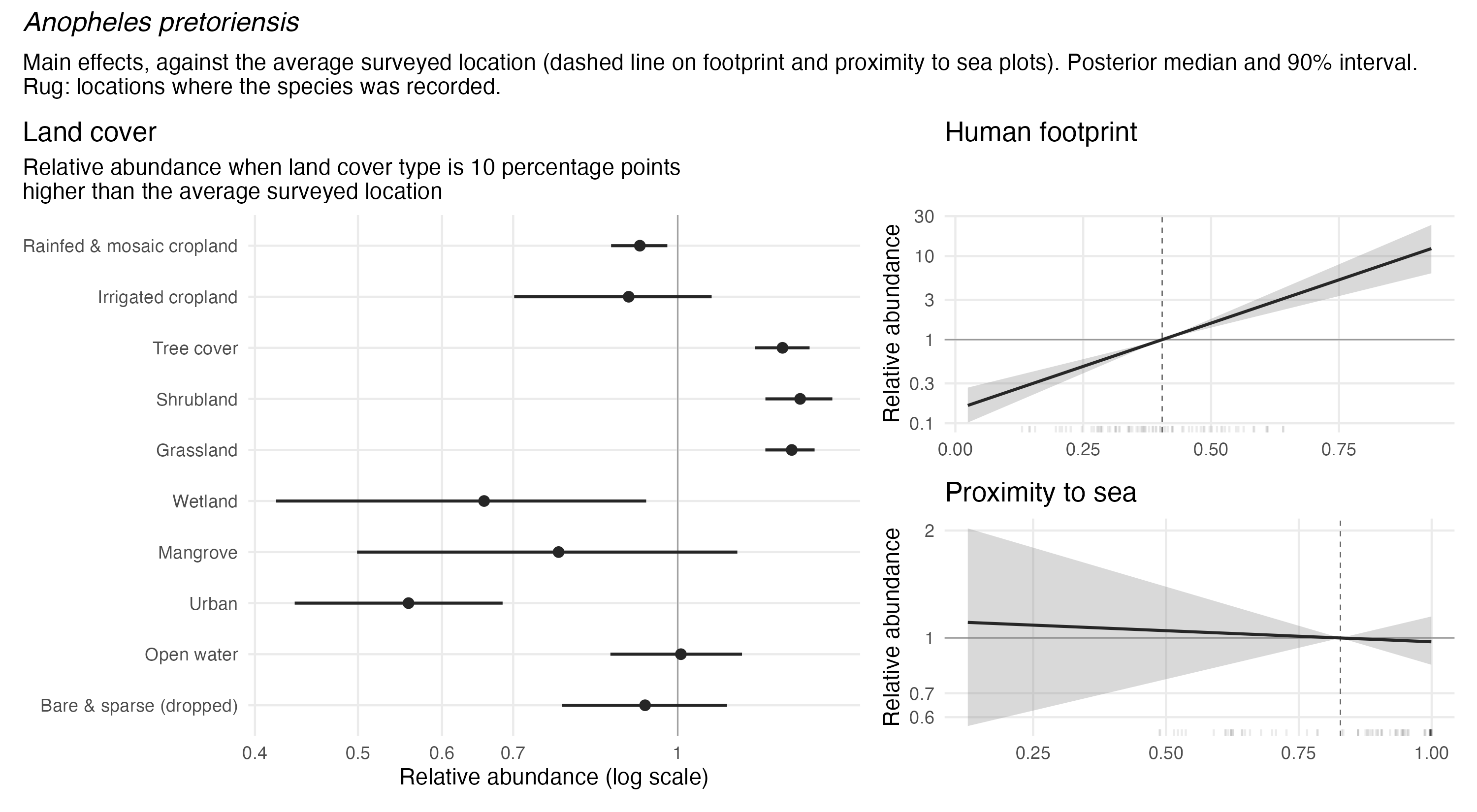

Figure S52: Main effects of land cover, human footprint and proximity to sea on the relative abundance of Anopheles pretoriensis, against the average surveyed location (posterior median and 90% credible interval; log scale). Left: relative abundance when each land cover type is 10 percentage points higher than at the average surveyed location. Right: relative abundance across the range of human footprint (top) and proximity to sea (bottom); the dashed line marks the average surveyed location. Rug: locations where the species was recorded.

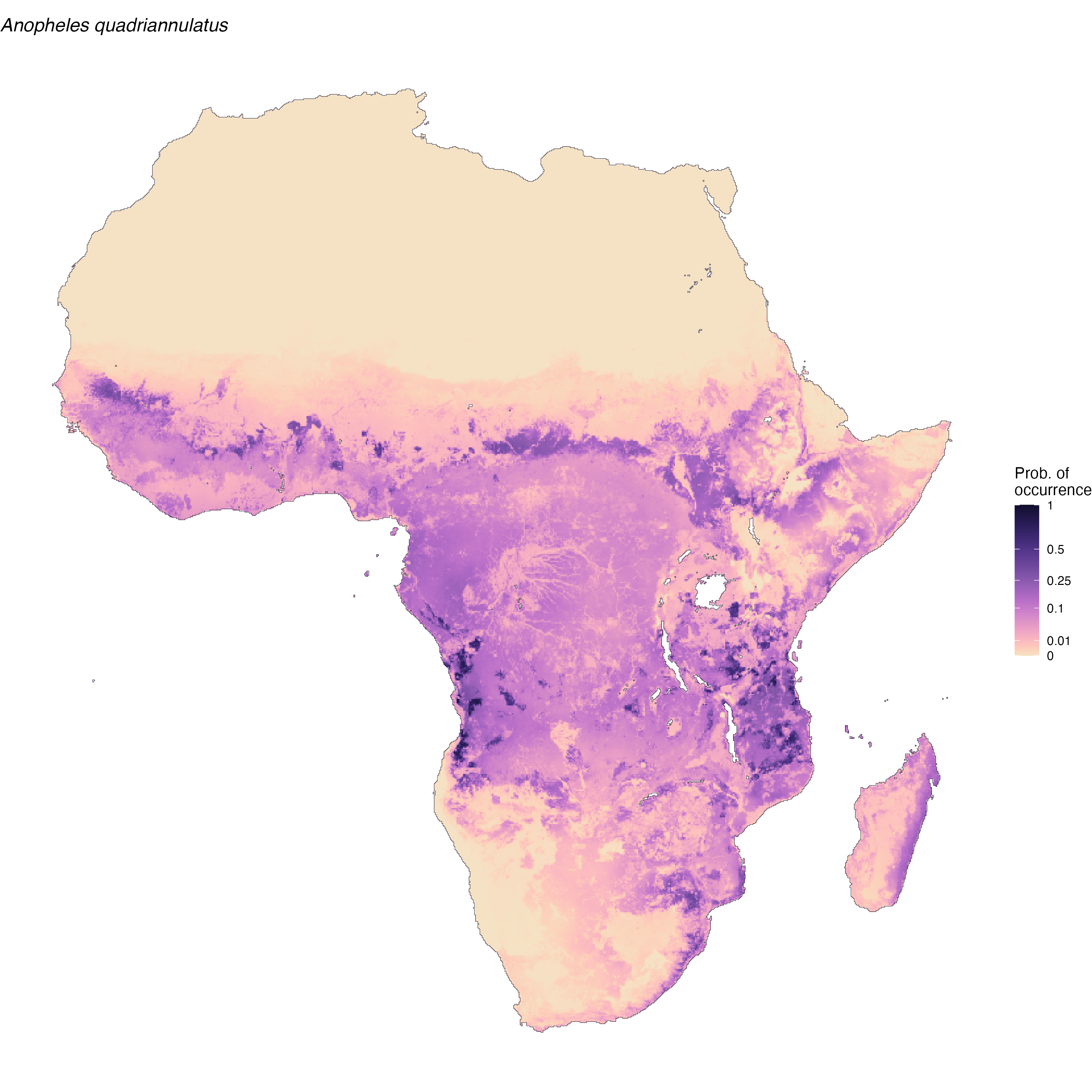

Figure S53: Predicted probability of occurrence of Anopheles quadriannulatus (posterior mean of probability of one or more individuals present for indoor human landing catch). Shading on square-root scale.

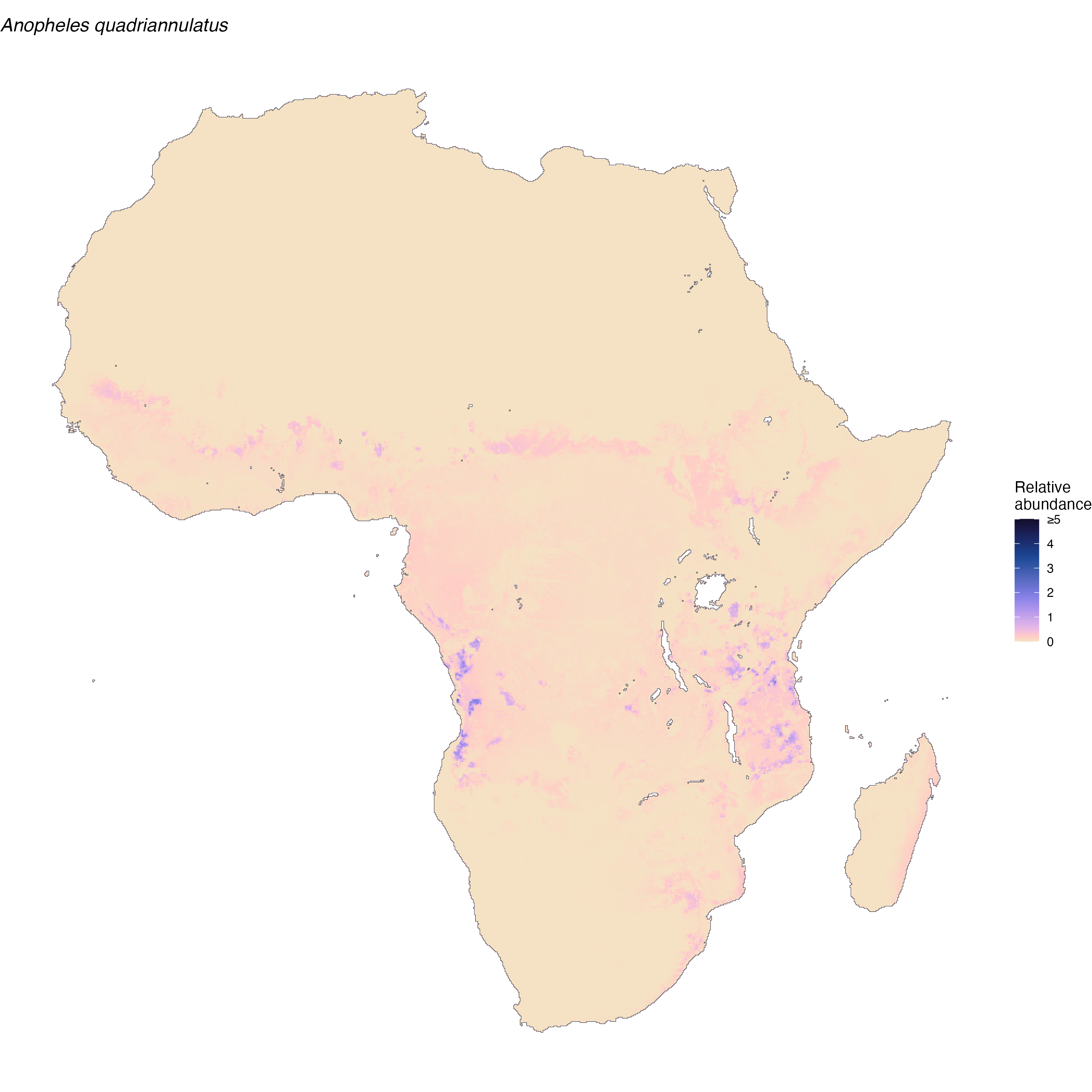

Figure S54: Predicted relative abundance of Anopheles quadriannulatus (posterior median of λ for indoor human landing catch).

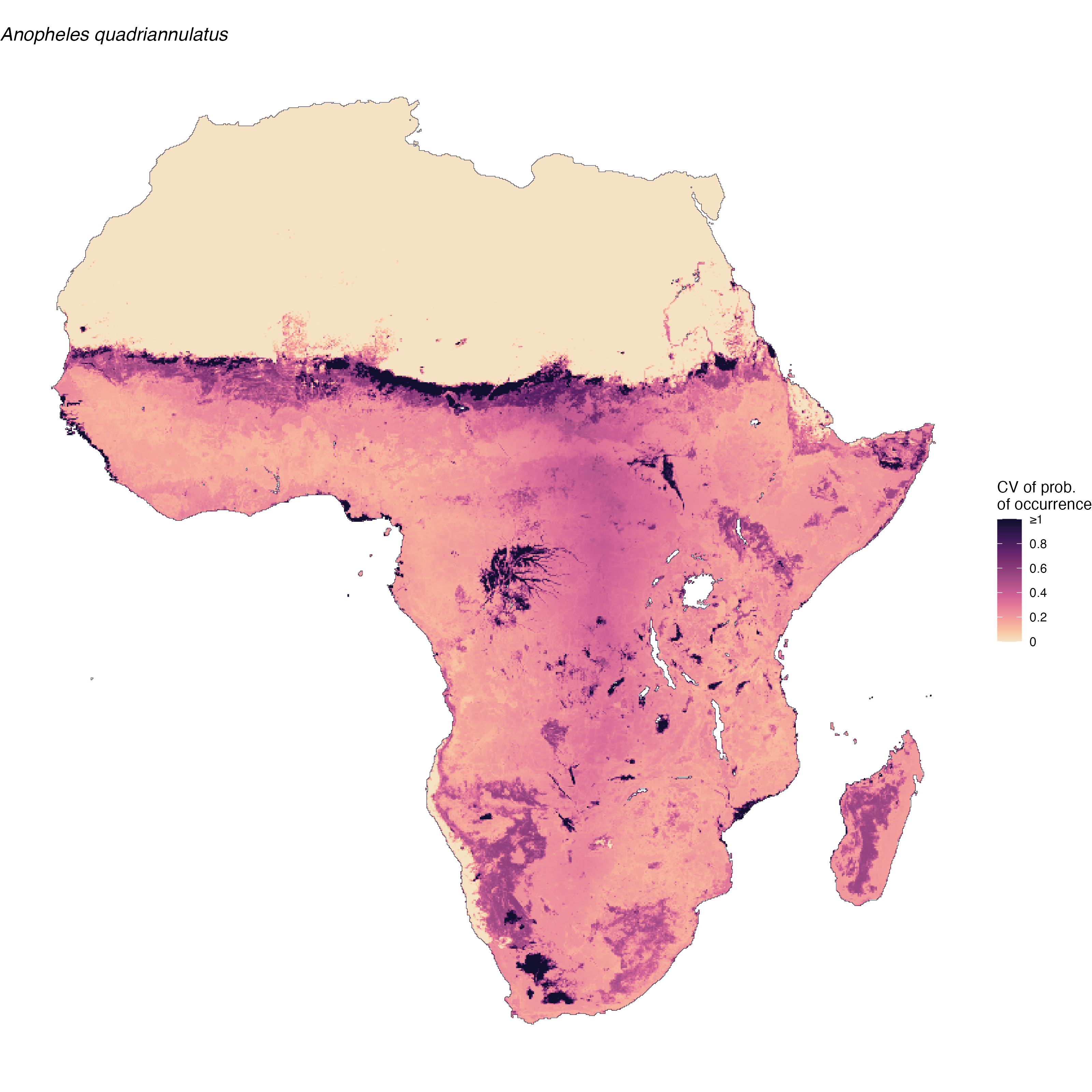

Figure S55: Coefficient of variation (posterior standard deviation divided by posterior mean) of the predicted probability of occurrence of Anopheles quadriannulatus.

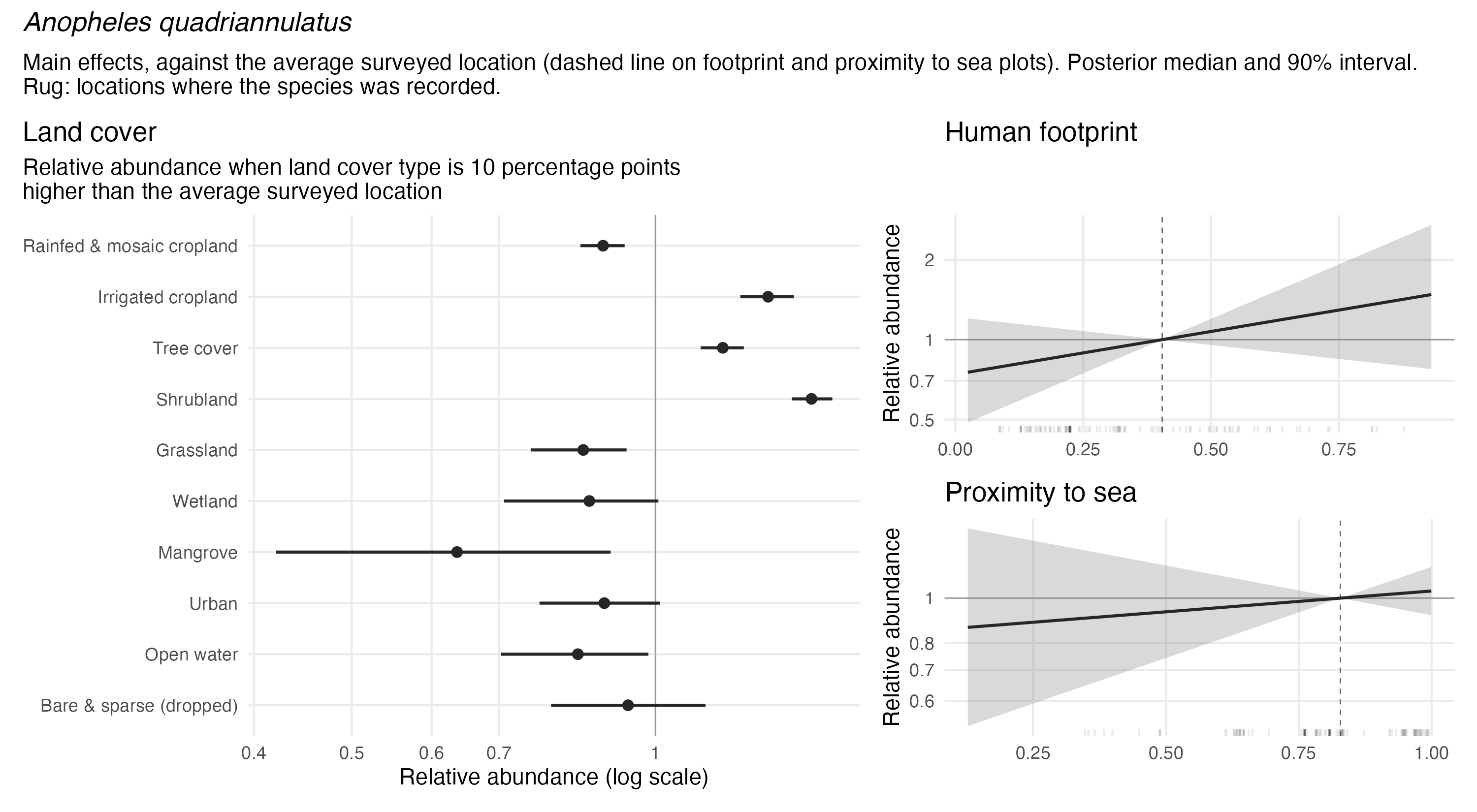

Figure S56: Main effects of land cover, human footprint and proximity to sea on the relative abundance of Anopheles quadriannulatus, against the average surveyed location (posterior median and 90% credible interval; log scale). Left: relative abundance when each land cover type is 10 percentage points higher than at the average surveyed location. Right: relative abundance across the range of human footprint (top) and proximity to sea (bottom); the dashed line marks the average surveyed location. Rug: locations where the species was recorded.

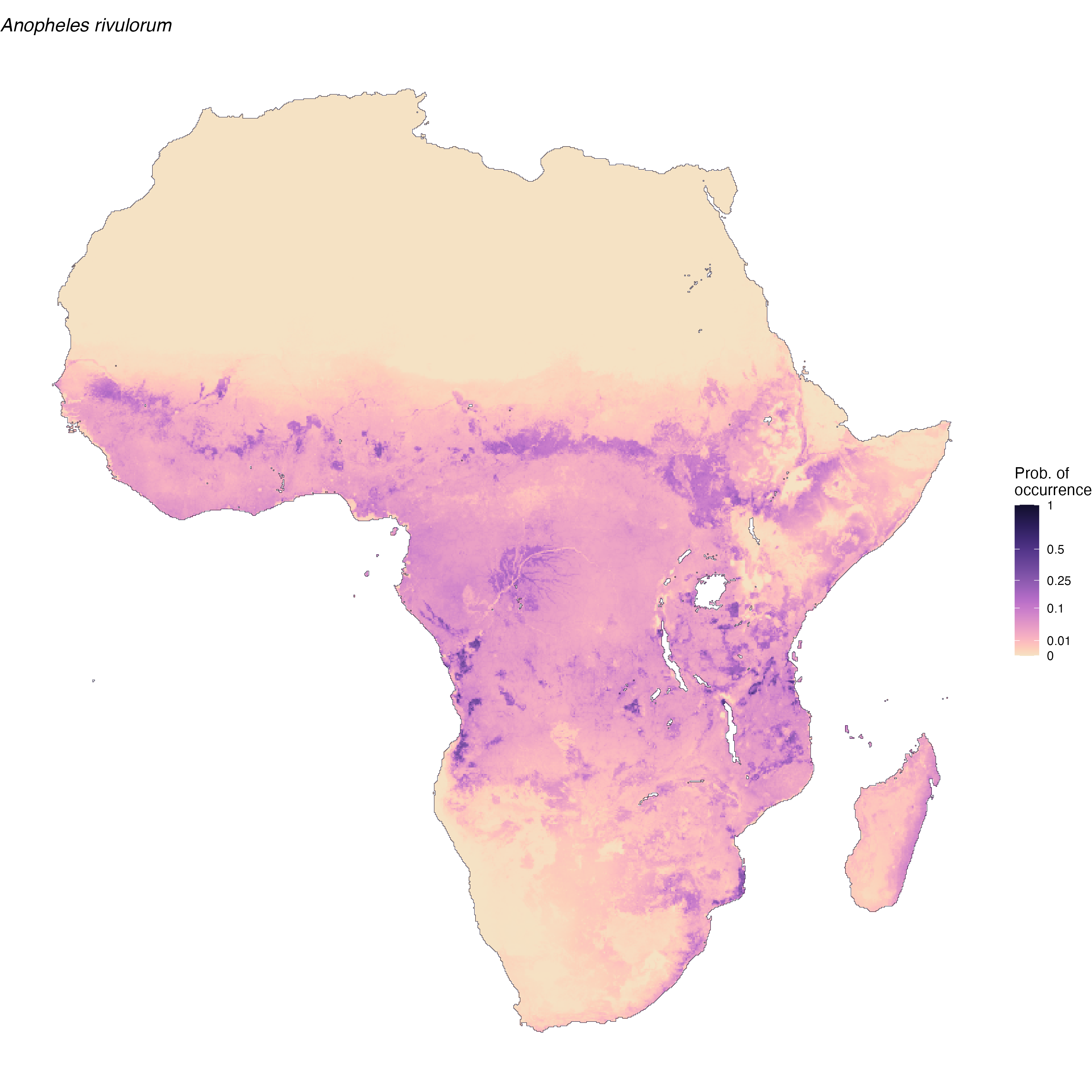

Figure S57: Predicted probability of occurrence of Anopheles rivulorum (posterior mean of probability of one or more individuals present for indoor human landing catch). Shading on square-root scale.

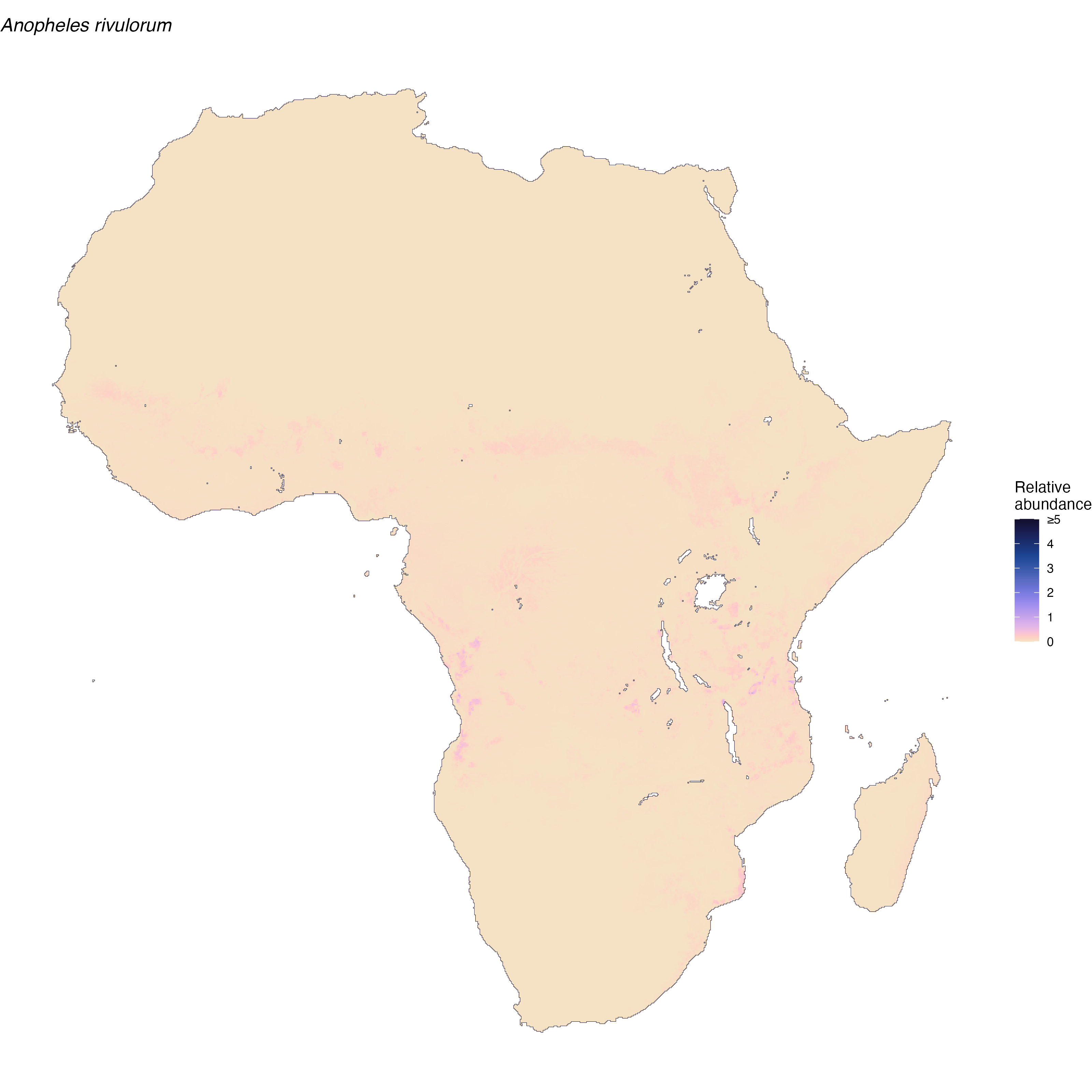

Figure S58: Predicted relative abundance of Anopheles rivulorum (posterior median of λ for indoor human landing catch).

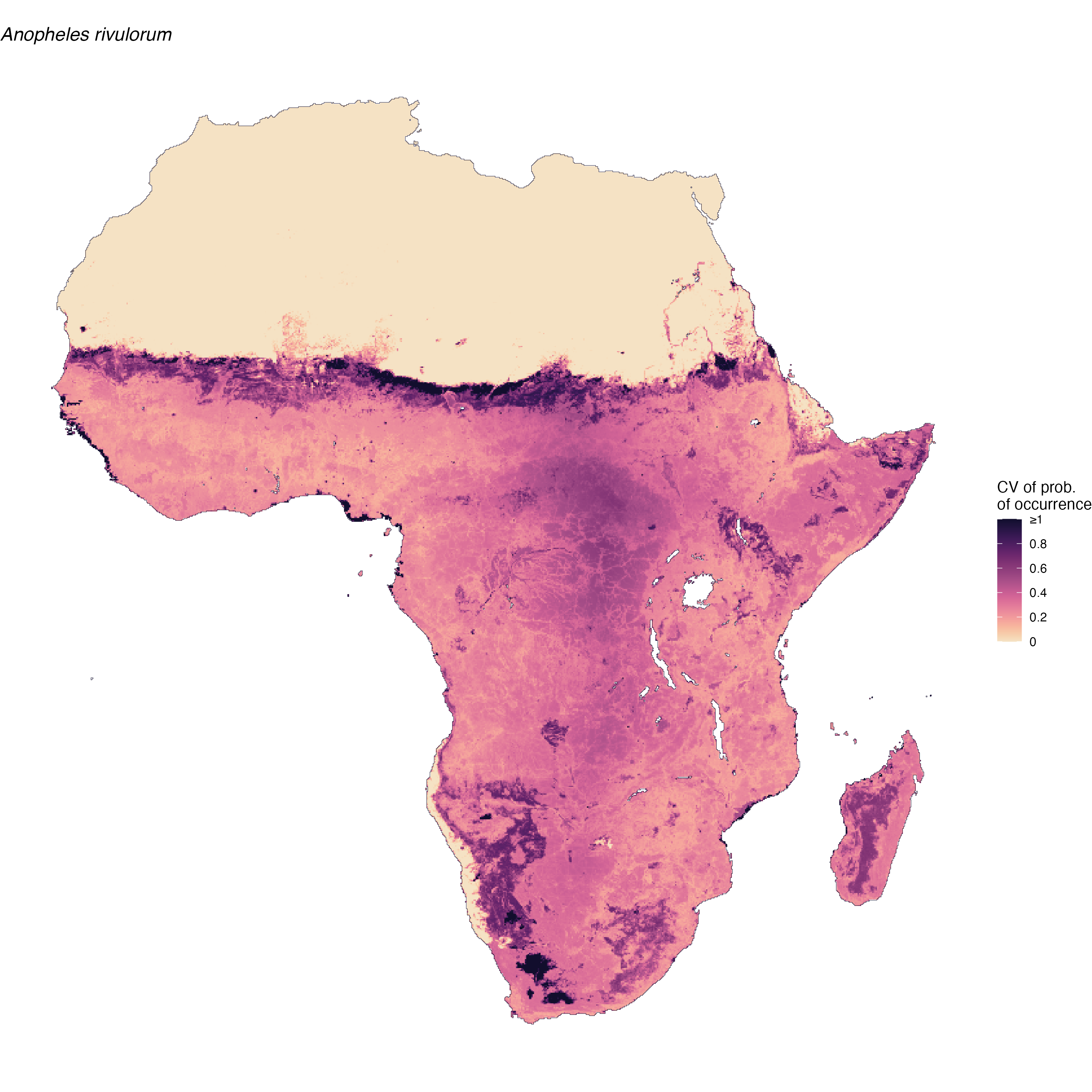

Figure S59: Coefficient of variation (posterior standard deviation divided by posterior mean) of the predicted probability of occurrence of Anopheles rivulorum.

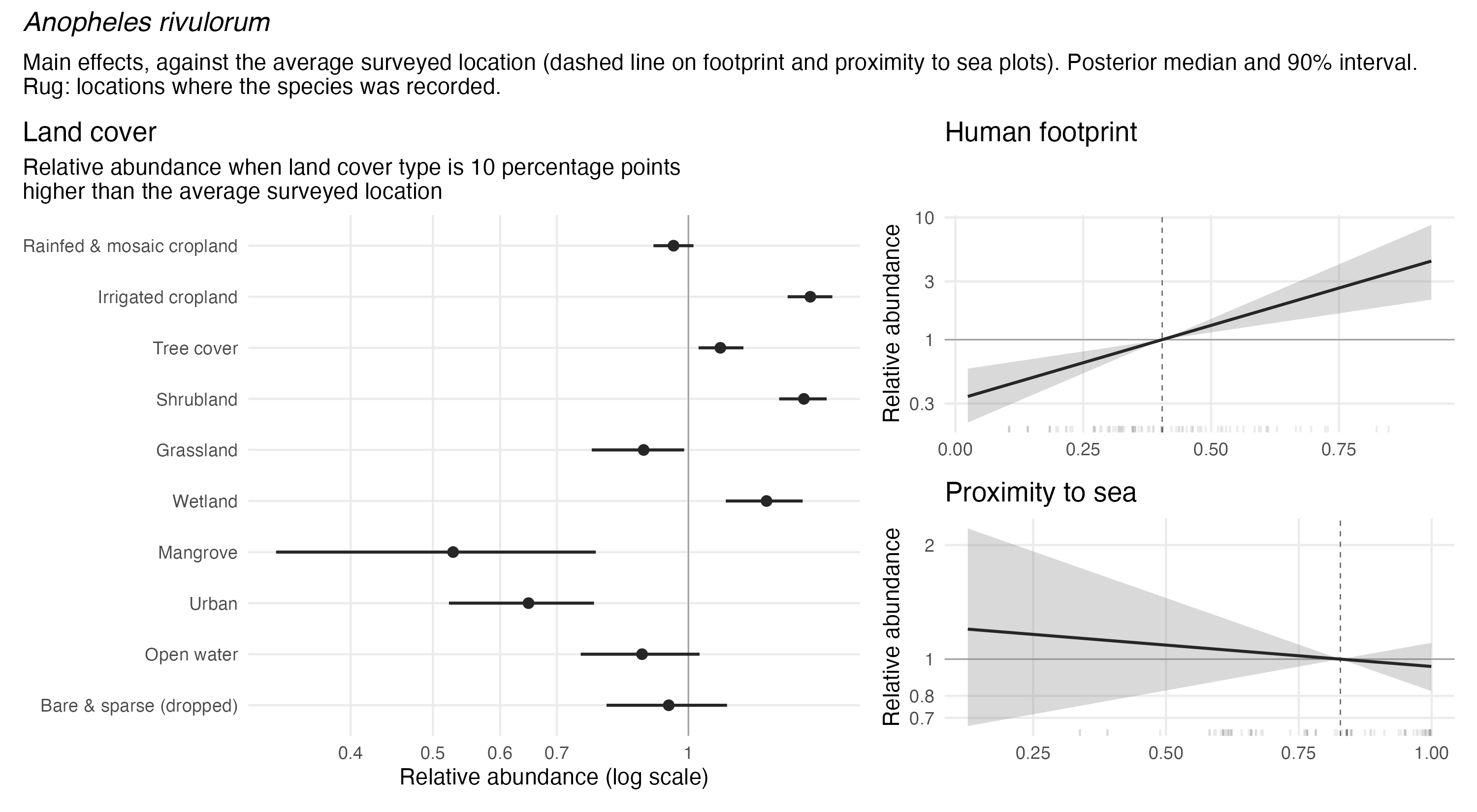

Figure S60: Main effects of land cover, human footprint and proximity to sea on the relative abundance of Anopheles rivulorum, against the average surveyed location (posterior median and 90% credible interval; log scale). Left: relative abundance when each land cover type is 10 percentage points higher than at the average surveyed location. Right: relative abundance across the range of human footprint (top) and proximity to sea (bottom); the dashed line marks the average surveyed location. Rug: locations where the species was recorded.

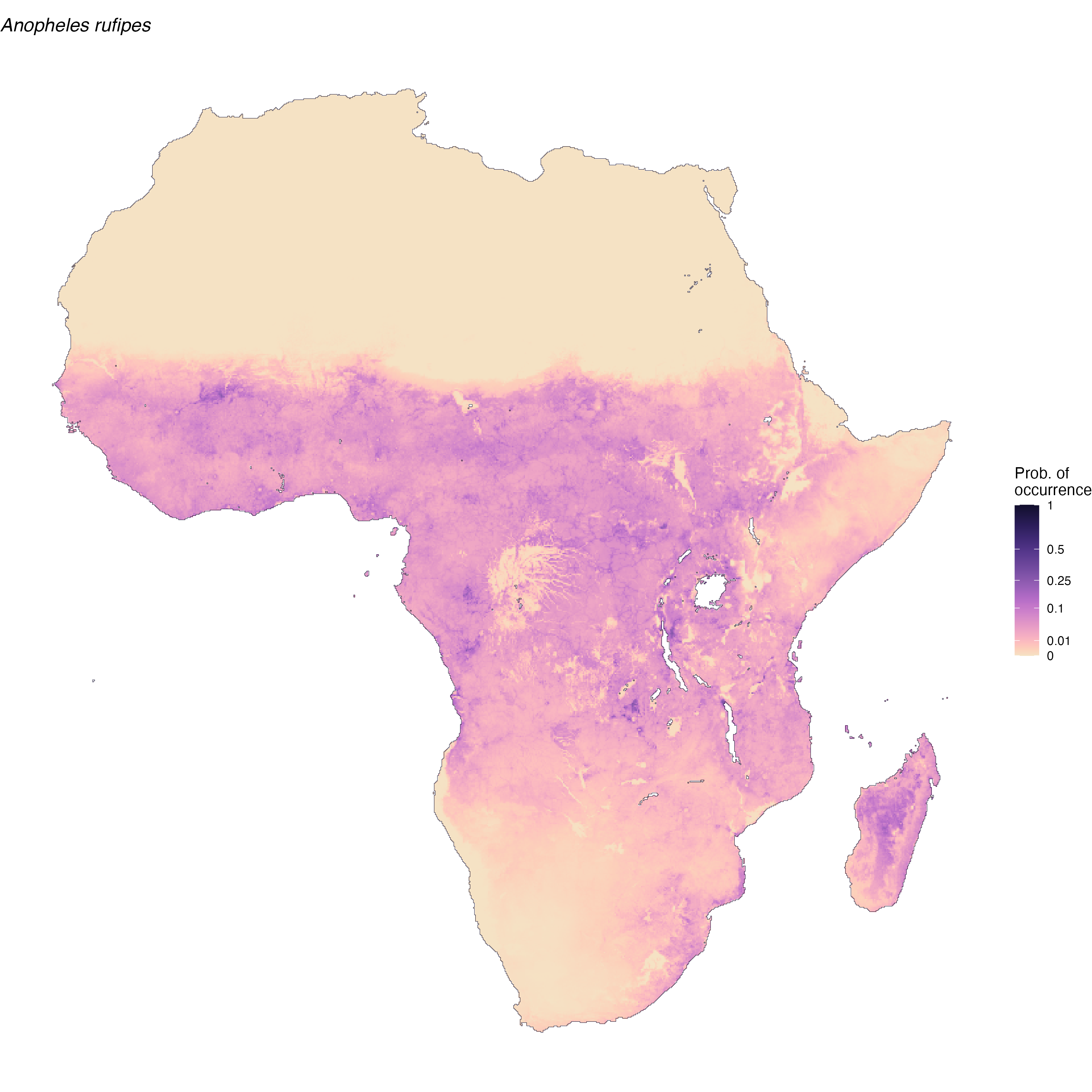

Figure S61: Predicted probability of occurrence of Anopheles rufipes (posterior mean of probability of one or more individuals present for indoor human landing catch). Shading on square-root scale.

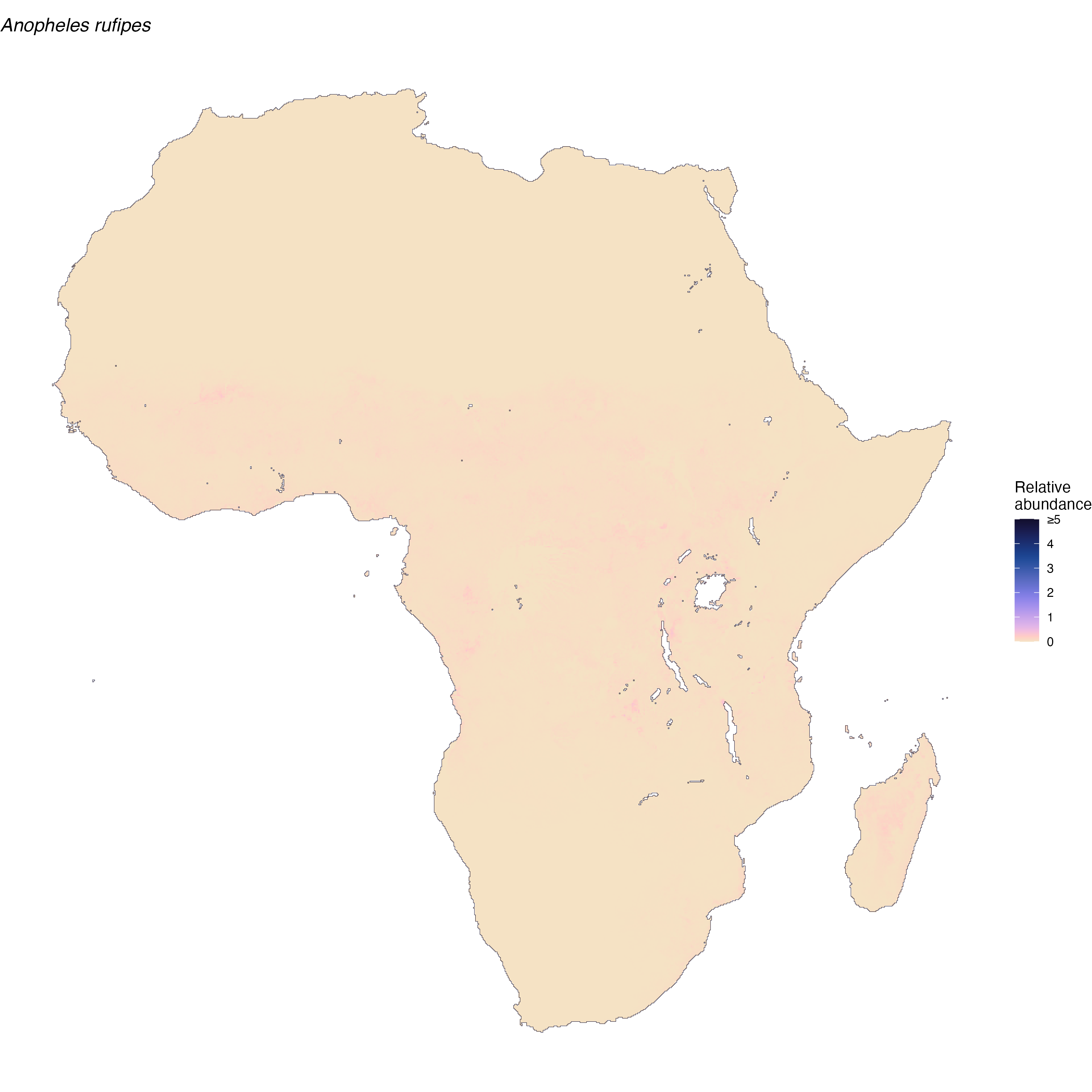

Figure S62: Predicted relative abundance of Anopheles rufipes (posterior median of λ for indoor human landing catch).

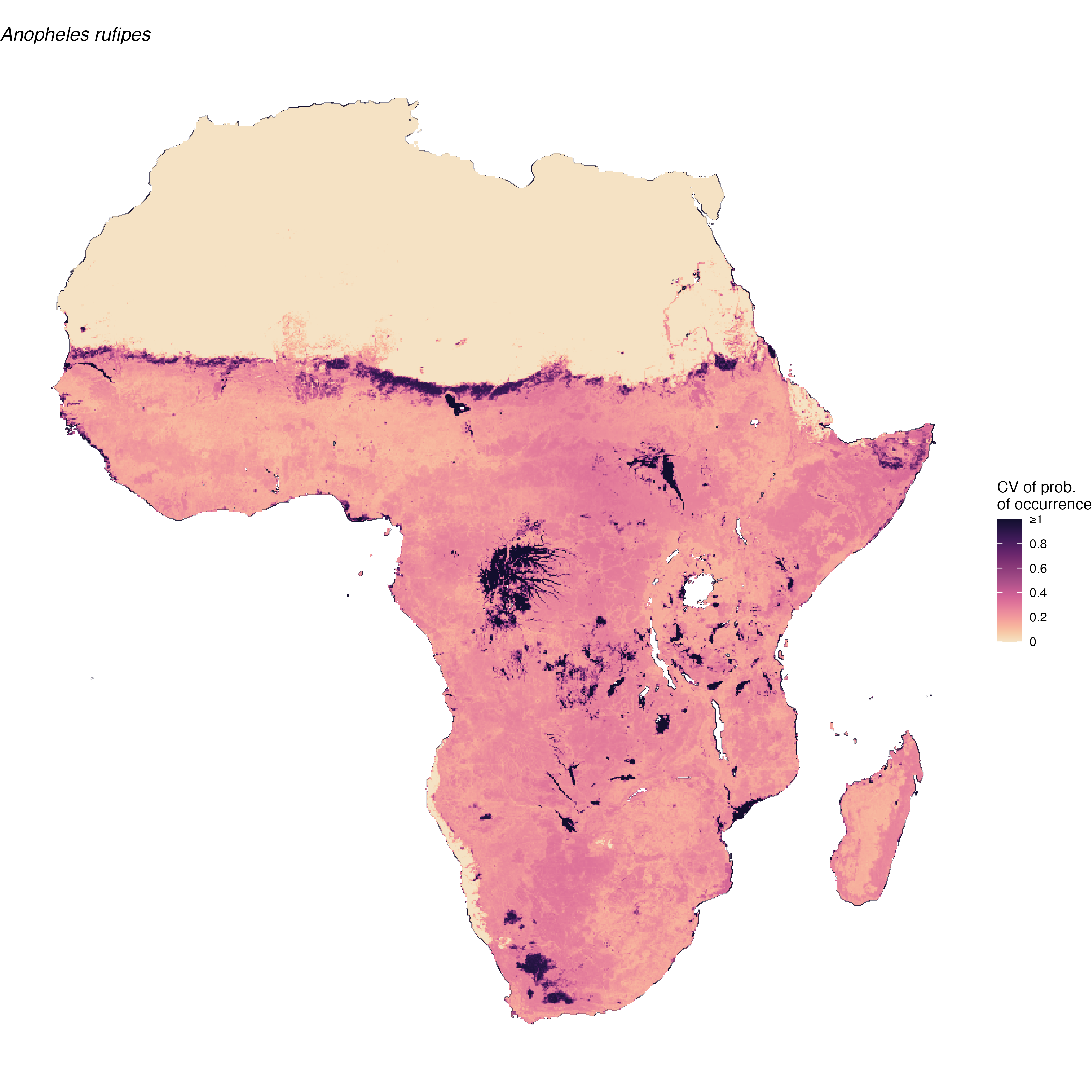

Figure S63: Coefficient of variation (posterior standard deviation divided by posterior mean) of the predicted probability of occurrence of Anopheles rufipes.

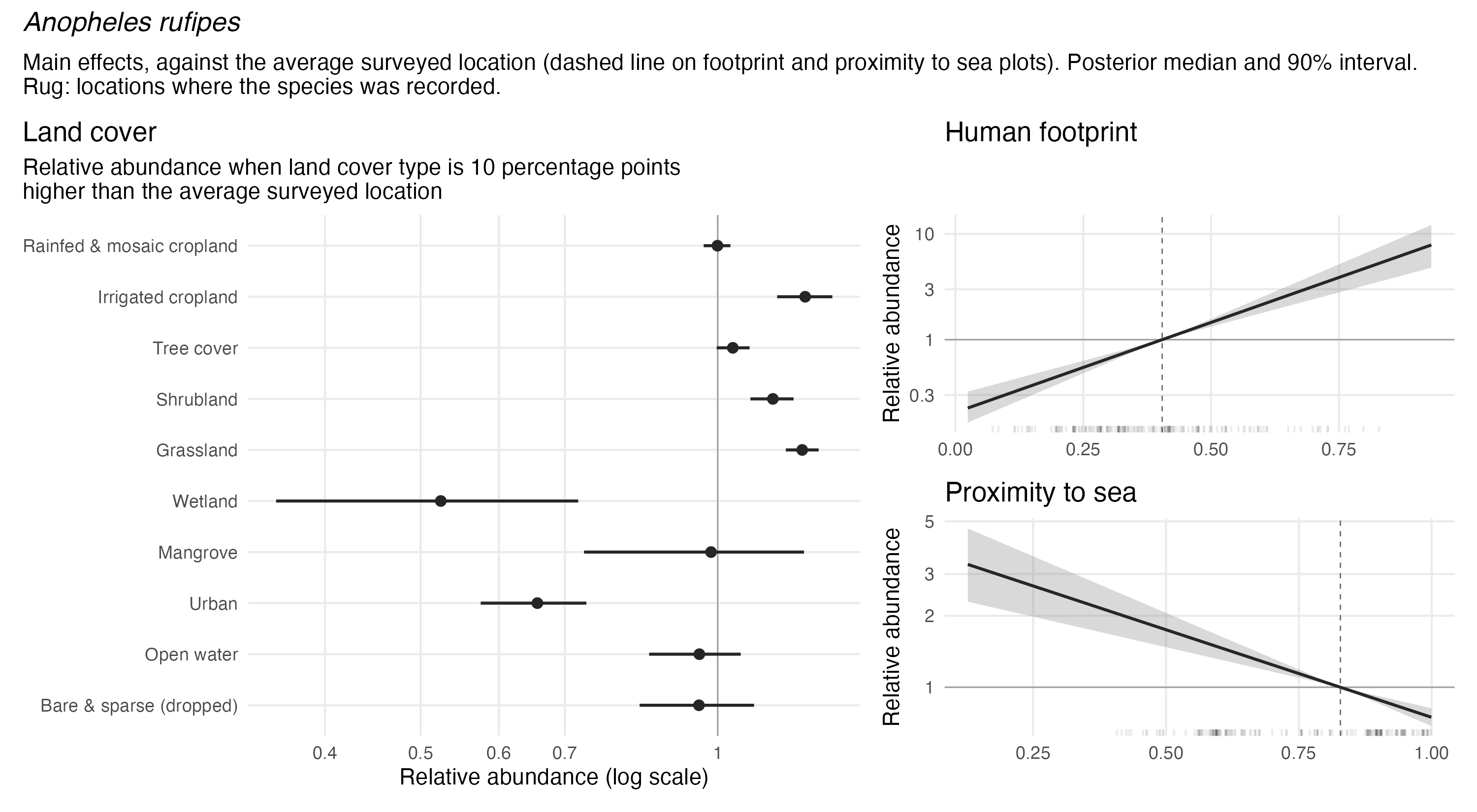

Figure S64: Main effects of land cover, human footprint and proximity to sea on the relative abundance of Anopheles rufipes, against the average surveyed location (posterior median and 90% credible interval; log scale). Left: relative abundance when each land cover type is 10 percentage points higher than at the average surveyed location. Right: relative abundance across the range of human footprint (top) and proximity to sea (bottom); the dashed line marks the average surveyed location. Rug: locations where the species was recorded.

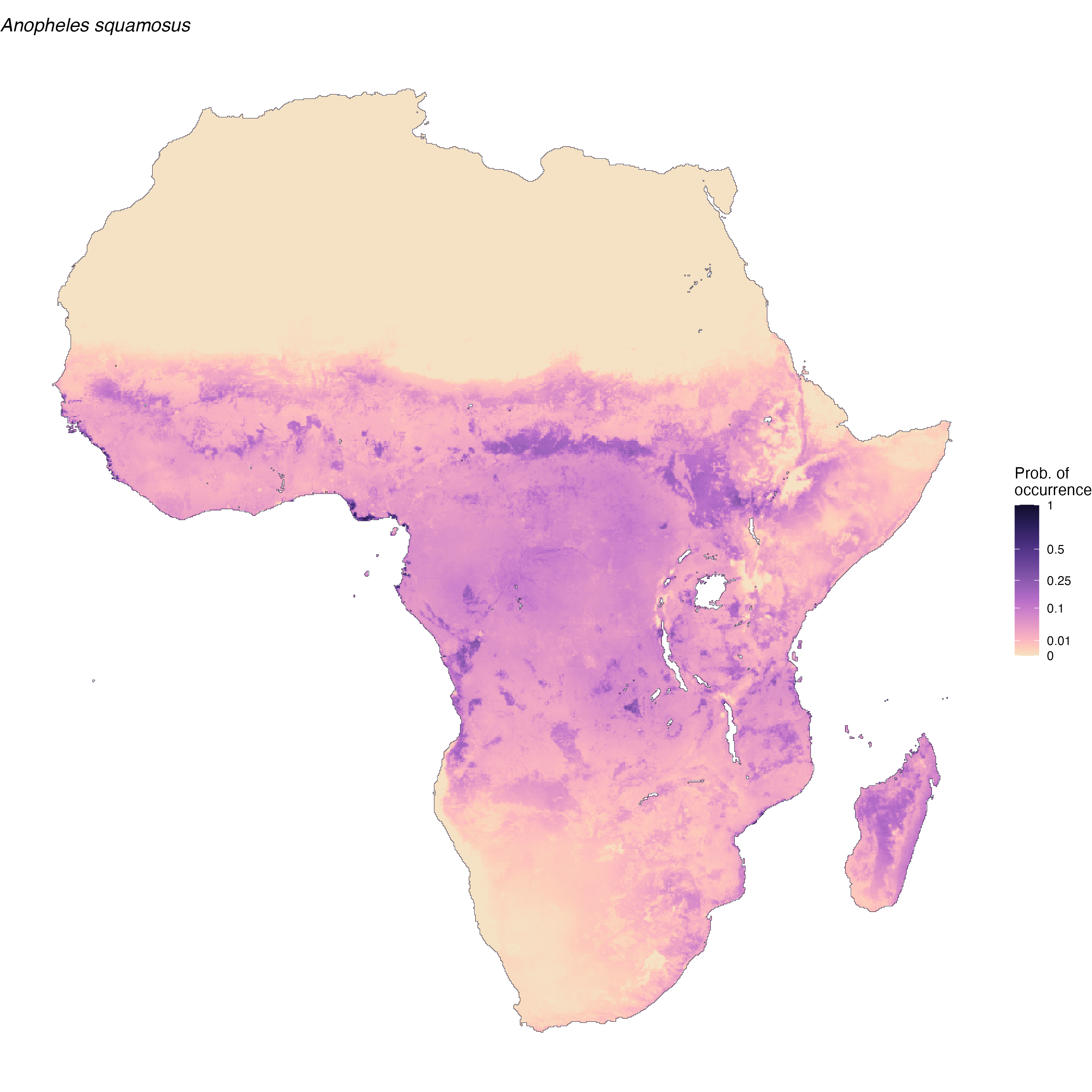

Figure S65: Predicted probability of occurrence of Anopheles squamosus (posterior mean of probability of one or more individuals present for indoor human landing catch). Shading on square-root scale.

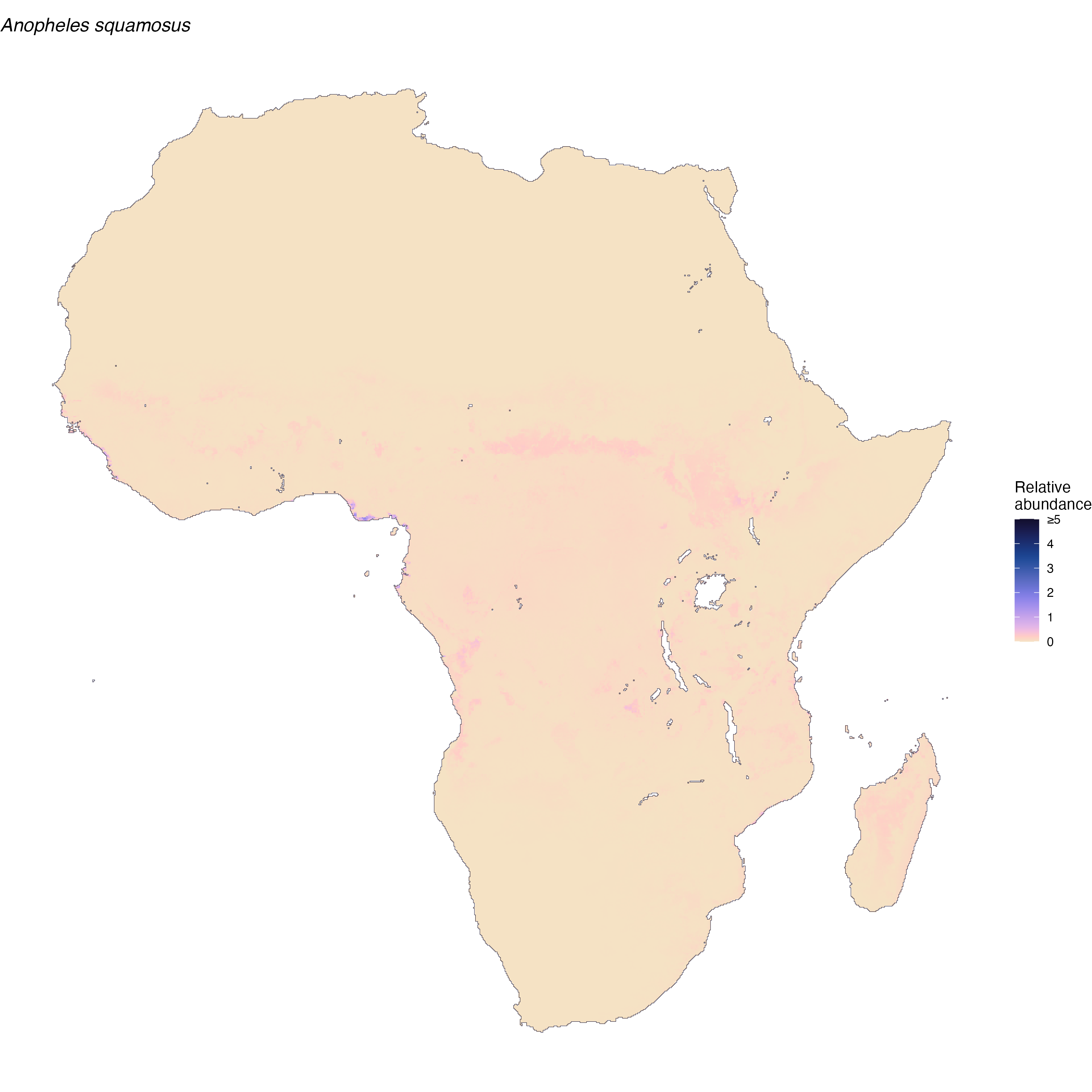

Figure S66: Predicted relative abundance of Anopheles squamosus (posterior median of λ for indoor human landing catch).

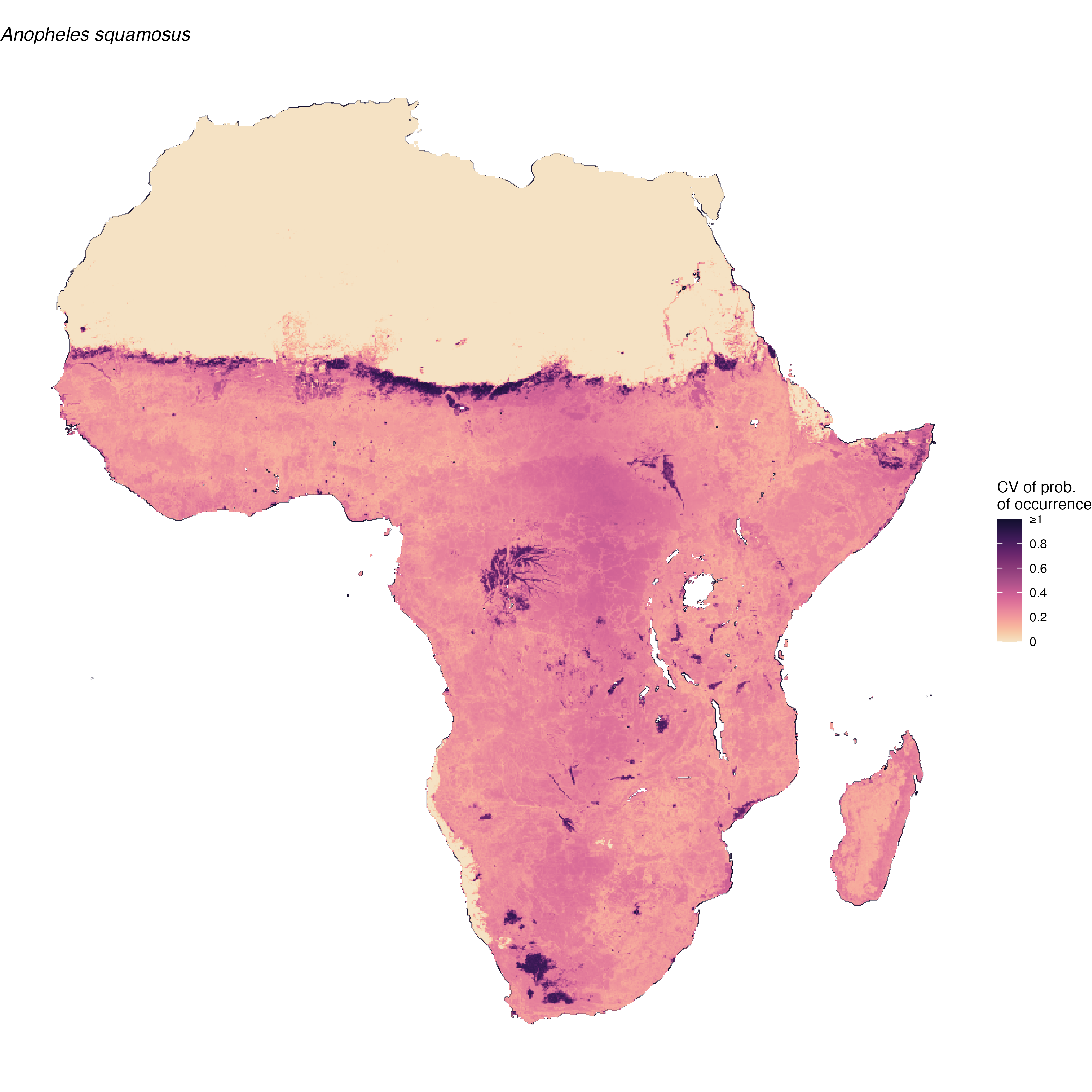

Figure S67: Coefficient of variation (posterior standard deviation divided by posterior mean) of the predicted probability of occurrence of Anopheles squamosus.

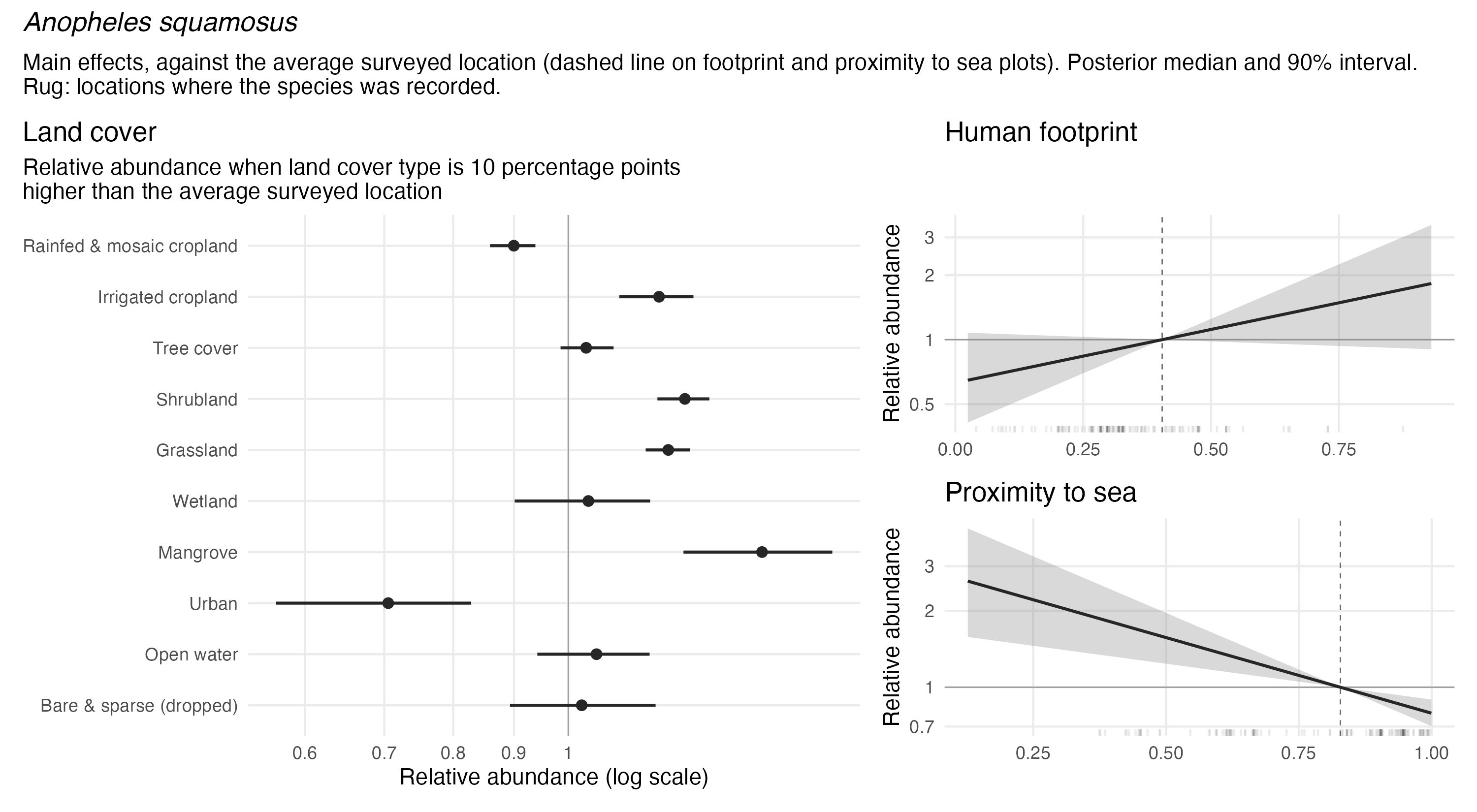

Figure S68: Main effects of land cover, human footprint and proximity to sea on the relative abundance of Anopheles squamosus, against the average surveyed location (posterior median and 90% credible interval; log scale). Left: relative abundance when each land cover type is 10 percentage points higher than at the average surveyed location. Right: relative abundance across the range of human footprint (top) and proximity to sea (bottom); the dashed line marks the average surveyed location. Rug: locations where the species was recorded.

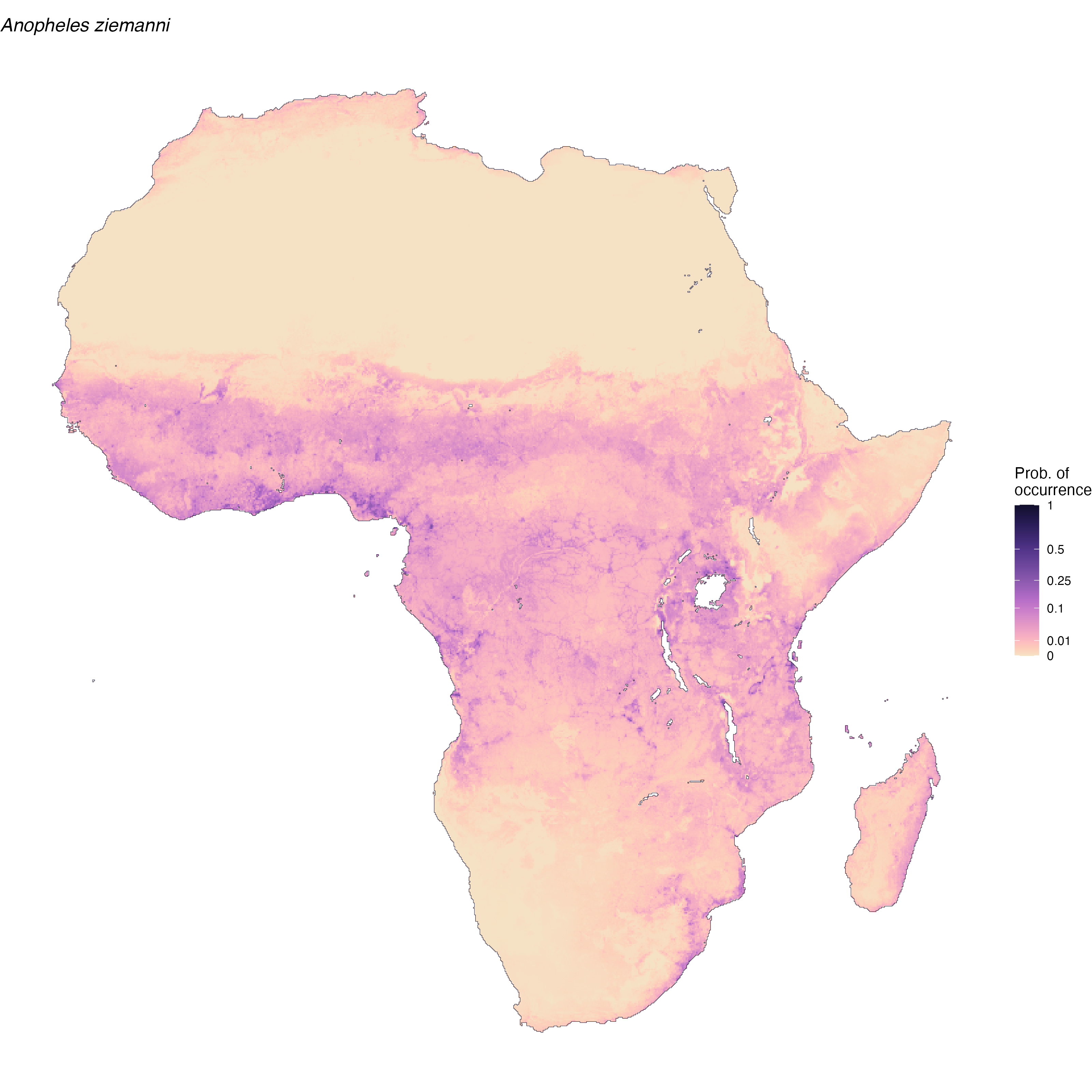

Figure S69: Predicted probability of occurrence of Anopheles ziemanni (posterior mean of probability of one or more individuals present for indoor human landing catch). Shading on square-root scale.

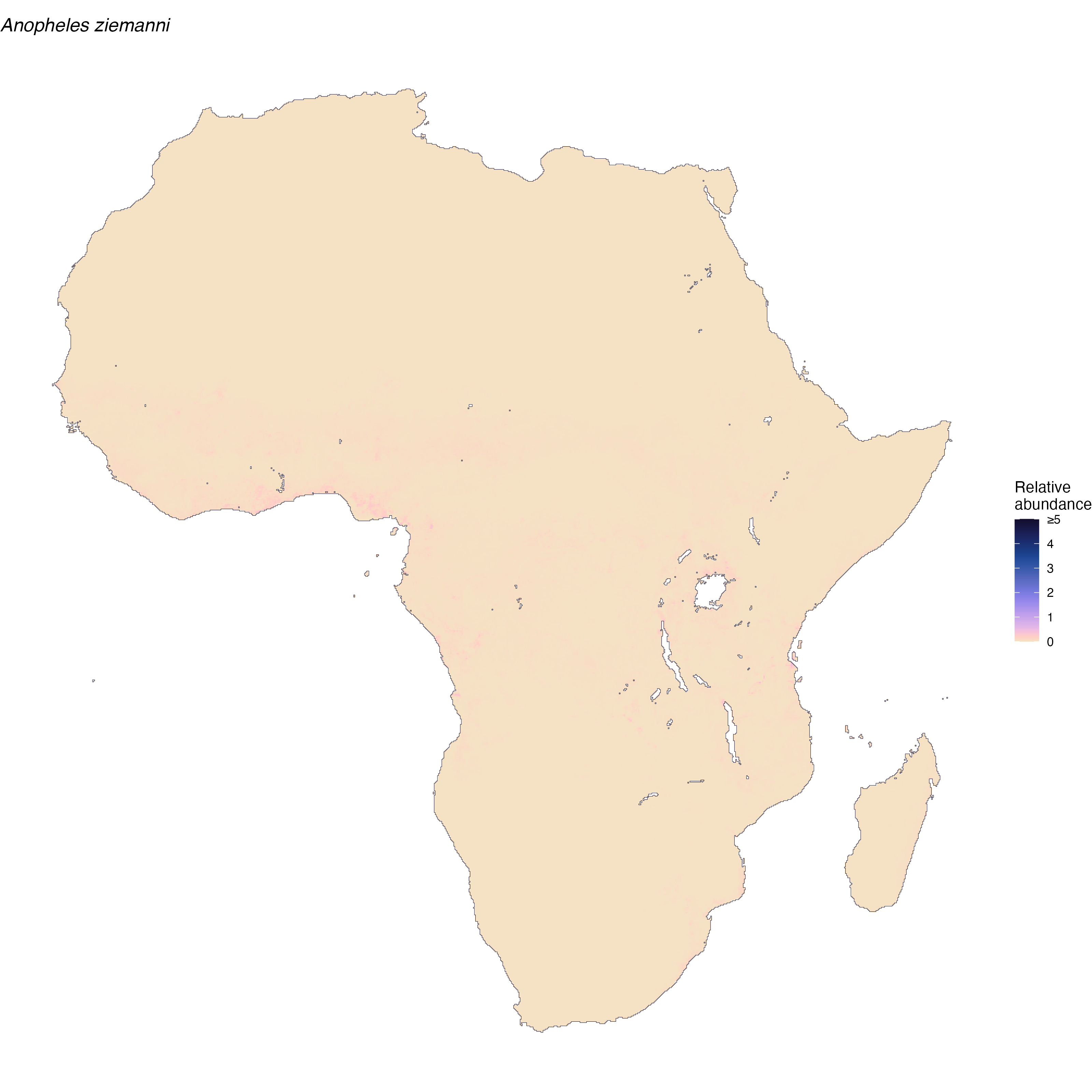

Figure S70: Predicted relative abundance of Anopheles ziemanni (posterior median of λ for indoor human landing catch).

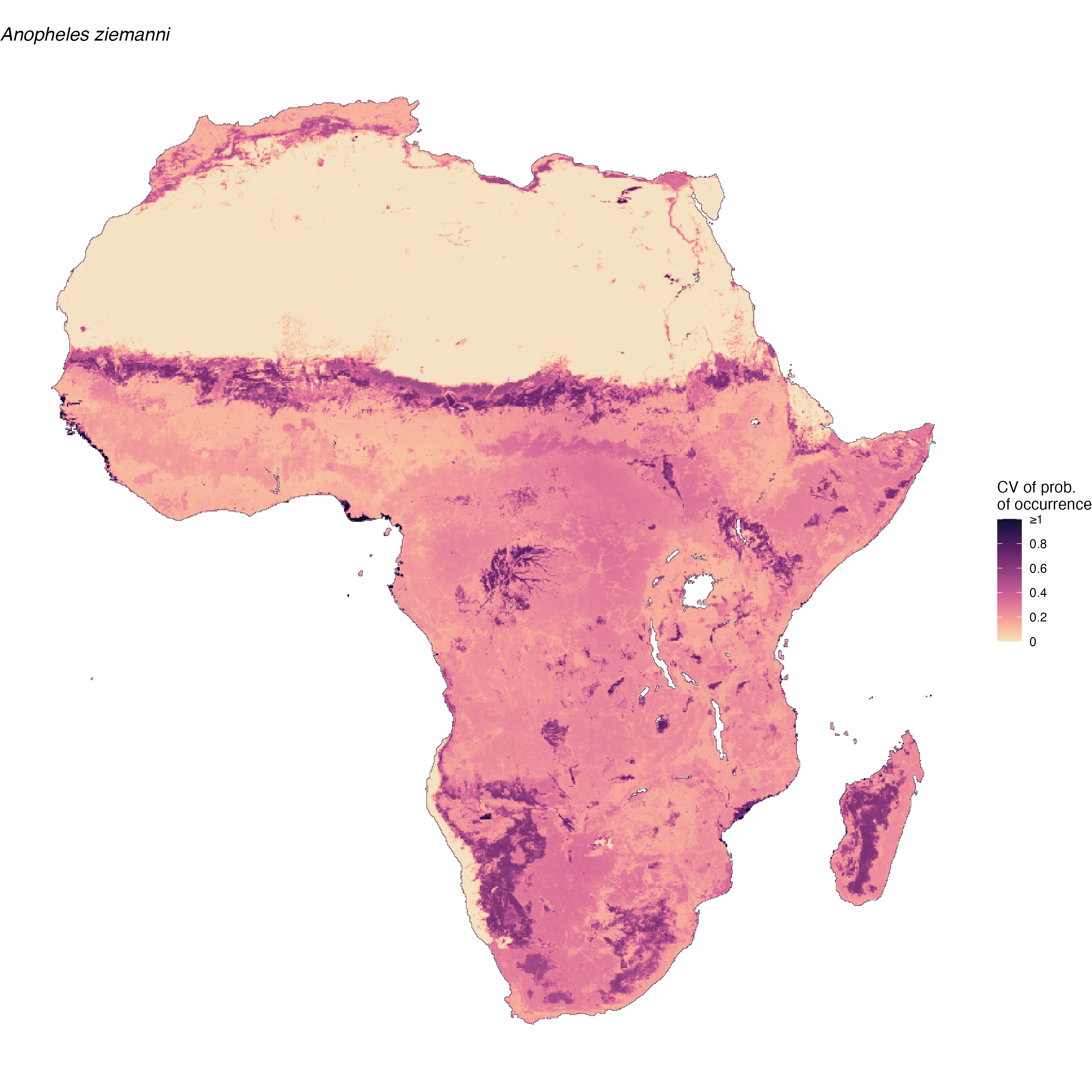

Figure S71: Coefficient of variation (posterior standard deviation divided by posterior mean) of the predicted probability of occurrence of Anopheles ziemanni.

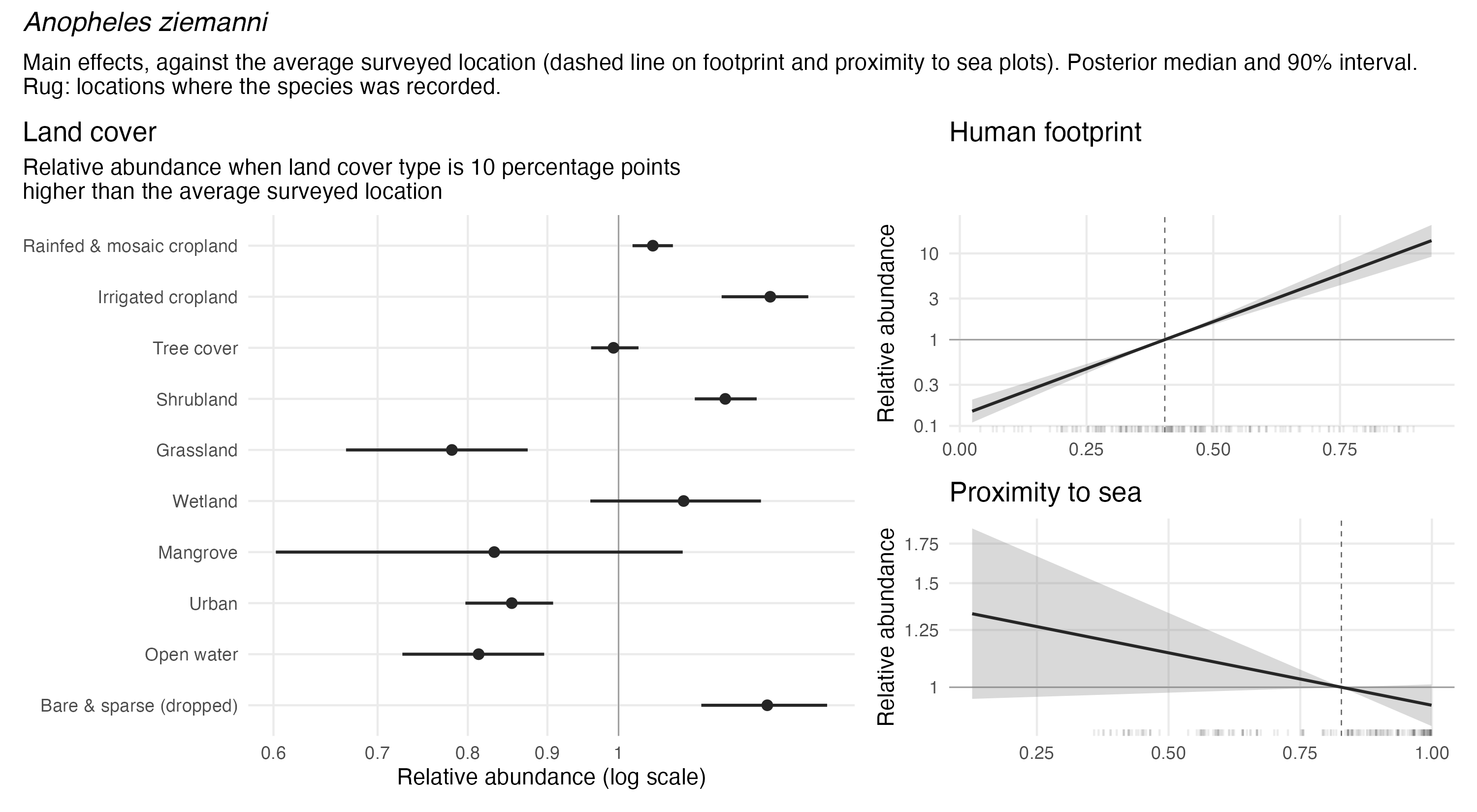

Figure S72: Main effects of land cover, human footprint and proximity to sea on the relative abundance of Anopheles ziemanni, against the average surveyed location (posterior median and 90% credible interval; log scale). Left: relative abundance when each land cover type is 10 percentage points higher than at the average surveyed location. Right: relative abundance across the range of human footprint (top) and proximity to sea (bottom); the dashed line marks the average surveyed location. Rug: locations where the species was recorded.
